# Metadynamics Elucidate Small Molecule Binding to FPR2

**DOI:** 10.64898/2026.12.13.773585

**Authors:** Joana Massa, Jacqueline C. Calderón, Sarah Maskri, Timothy Clark, Oliver Koch

**Affiliations:** Institute of Pharmaceutical and Medicinal Chemistry, University of Münster, Correnstr. 48, 48149 Münster, Germany; Computer-Chemistry-Center, Department of Chemistry and Pharmacy, Friedrich-Alexander-University Erlangen-Nuernberg, Nägelsbachstr. 25, 91052 Erlangen, Germany

## Abstract

Formyl peptide receptor 2 (FPR2) is a promiscuous G-protein coupled receptor targeted by diverse peptides and small molecules, yet how these ligands engage the receptor and trigger different functional responses remains poorly understood. Located on immune cells such as phagocytes, it is part of the innate immune system and plays a pivotal role in host defense against microbes. Their involvement extends to inflammatory conditions like Alzheimer’s disease and cancer, rendering them promising targets for therapeutic intervention. This study examines various small molecules and peptides with agonistic, partial agonistic, or antagonistic properties. Computational analyses, including docking into the orthosteric binding site of an FPR2 cryo-EM structure complexed with a known peptide agonist, were conducted. Subsequent metadynamics simulation enabled the exploration of binding/unbinding events and accurate determination of free energies of binding at the microsecond simulation time scale. Overall, the resulting refined FPR2-ligand complexes revealed global free energy minimum structures that offer novel insights into the binding modes of small-molecule ligands. These findings underline the significance of a deep, hydrophobic pocket at the orthosteric site’s base and the importance of the three polar residues, D106^3.33^, R201^5.51^ and R205^5.54^ immediately above it. Additionally, the data suggest analogous binding modes between small molecules and peptides, challenging previous assumptions. Together, these findings provide a mechanistic framework linking ligand binding to functional modulation of FPR2 and identify principles that may guide the design of new FPR2-targeting compounds.

**TOC Graphic:** 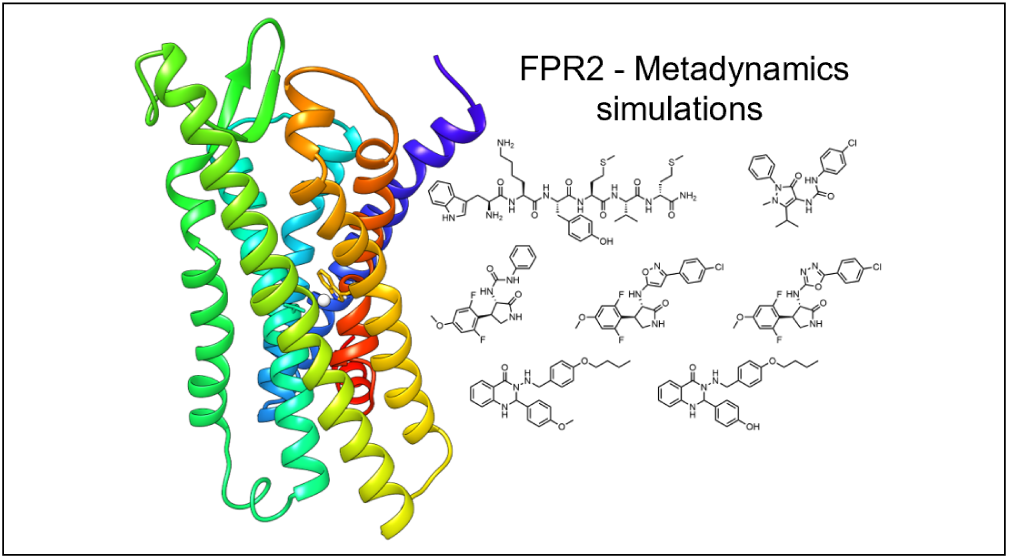

## Introduction

Formyl peptide receptors (FPRs) are an important family of G-protein coupled receptors (GPCRs). Belonging to class A of G protein-coupled receptors (GPCRs), these receptors exhibit the typical structural features of this family. These encompass the presence of seven transmembrane helices (7TM), three extracellular loops (ECLs), three intracellular loops (ICLs), and highly flexible C- and N-termini (Figure 1).^1^ Endogenous agonists are known to bind in a cradle between the 7TM, called orthosteric site.^2,3^ Two other binding sites were also discovered: the intermediate and vestibule sites, which are most important for the binding of antagonists.^4,5^

**Figure 1:**
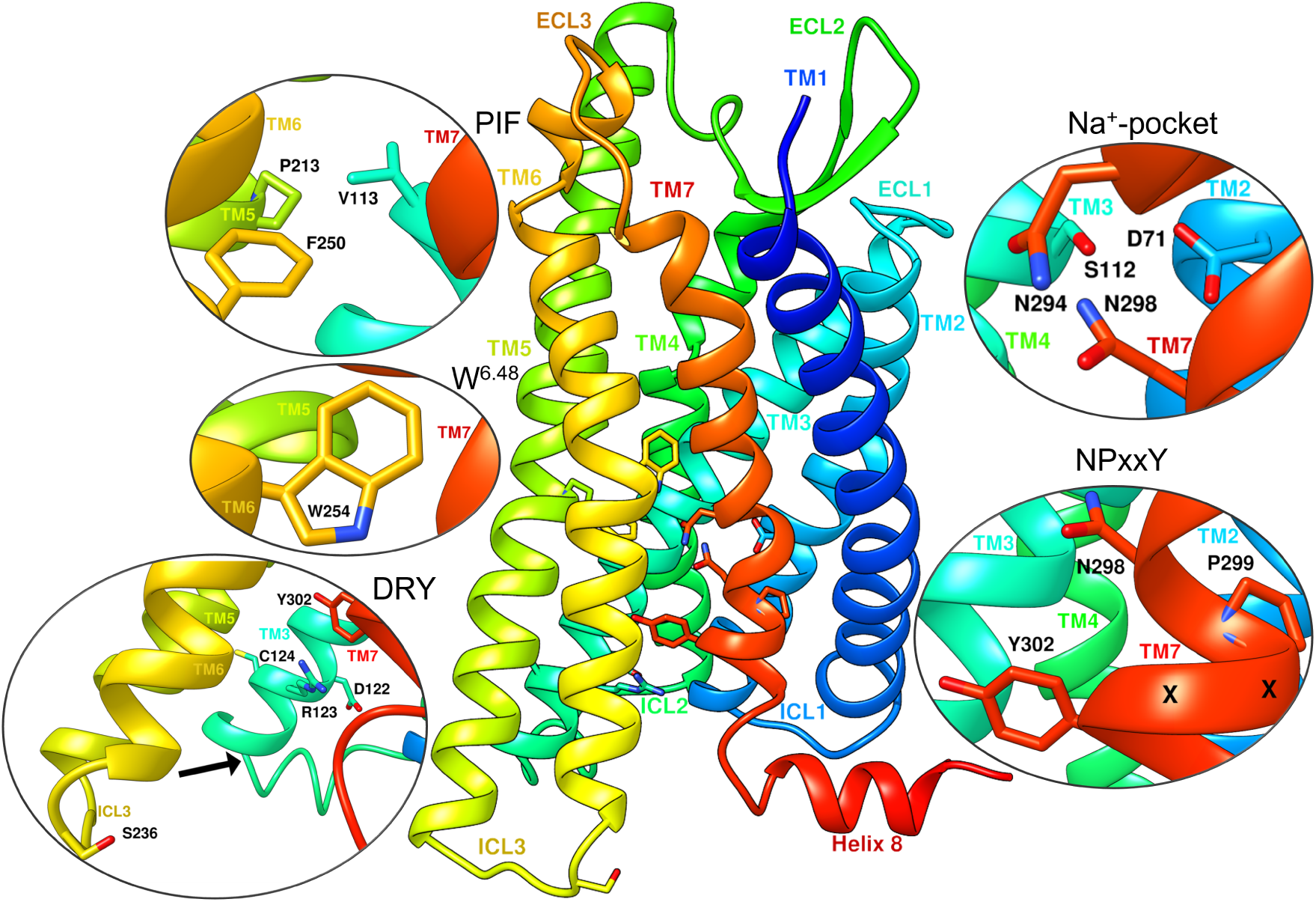
Receptor overview and initial reference binding modes. A) Depicted are the different micro-switches which are explained in detail in the text. The important residues are shown as sticks. As an exemplary active GPCR the FPR2 receptor was used (PDB 7WVW^16^). The DRY motif is not conserved in this receptor, Y^7.31^ corresponds to C124^7.31^ and in the PIF motif the I^3.40^ is replaced by V113^3.40^. The black arrow in the DRY motif indicates the inward swing of TM6 towards TM3 upon deactivation and S236 (part of ICL3) is the residue proposed to stabilize the inactive conformation by forming a salt bridge with R123^3.50^.^17^

GPCRs mostly transduce signals through G-proteins and FPRs predominantly couple to G_i_-proteins.^6^ Previous research showed that both an agonist and a G-protein need to be bound to activate a GPCR to the full extent.^3,4^ The common activation mechanism of class A GPCRs starts upon binding of an agonist to the orthosteric site that triggers the conformational change of the receptor. This is translated through an ensemble of conserved micro-switches (Figure 1). The motion converges at the G-protein binding site and thus the binding of the transducer protein is enabled by the rearrangement of TM3 and TM7 and the outward movement of TM6, which is the hallmark of GPCR activation.^7^ Through the binding of a G-protein alone, a rather closed state of the receptor is induced that enhances the binding affinity of an already bound ligand or hinders the binding of more unbound ligand molecules.^8^ FPRs are expressed predominantly on immune cells and mediate both pro- and anti-inflammatory responses depending on the ligand. FPR2 is particularly promiscuous, binding diverse peptides and small molecules, and has therefore emerged as a potential therapeutic target in inflammatory disease. FPR1 and FPR2 share substantial sequence similarity but differ in the physicochemical properties of their binding pockets, contributing to differences in ligand selectivity.^1,9–11^

FPR2 plays a key role in (neuro-)inflammatory diseases, as evidenced by a compound developed by Bristol-Myers Squibb, which was tested in a Phase I clinical trial aiming at the reduction of inflammation (BMS-986235).^12^

In this study, the binding mode of this ligand (urea) is investigated (Figure S1C). Limited knowledge exists regarding the precise binding pose and the impact of the molecule on the receptor conformation.^13^ Subsequently, protein-ligand docking was employed, followed by metadynamics simulations to discern the orientation of the molecule within the binding site utilizing an established protocol.^14,15^ This approach enables characterization of binding pathways, free energies, and energetically favorable poses also for other ligands such as agonists, partial agonists, and antagonists.

## Methods

### Protein-Ligand Docking

As a template for the structure of FPR2, the cryo-EM structure (PDB 7WVW) was used. The model was visually inspected in the Molecular Operating Environment (MOE, v2019.0102)^18^ and UCSF Chimera (v1.16)^19^. The mutation L211^5.48^ was reverted back to the naturally occurring serine.^16^ To increase simulation speed, only the residues from Y17^N-term^ to P318^C-term^ were used in all experiments. Thereby, the very flexible N- and C-termini that are not well resolved in the cryo-EM structure were omitted. For the protein-ligand docking, all three G_i_-protein subunits (α, β and γ) were removed. This way, only chain A (7TM part of the structure and Helix 8) and the ligand fMYFINILTL were retained. The side chains were protonated at a pH of 7.4 with MOE and loaded into GOLD (v2020.0)^20,21^. Here, the protonation and the orientation of the basic, acidic and histidine side chains of the protein were checked following the standard procedure of the GOLD wizard. Then fMYFINILTL was extracted and all residues in a 1 nm radius of this ligand were defined as the binding site. All protein side chains were kept rigid. The genetic search algorithm was set to automatic and 200 % efficiency. Initial ligand conformations were constructed with the molecule builder in MOE, energy minimized using AMBER10:ETH and the protomer with the highest probability at pH 7.4 was selected. The conformations of the reference peptide-ligands and fui were taken from their available cryo-EM structures and used to assess the docking poses. Initially, ten poses were generated for each ligand. The poses were scored with ChemPLP^22^ and re-scored with Chemscore^21^. As starting poses for the simulations, the best-ranked poses based on these scores and visual inspection were selected. This protocol was sufficient for the ligands urea, isox and oxad because of their structural similarity to the reference ligand fui. The initial docking results of qc1 and qc7 were not as easy to assess. Therefore, 100 poses were generated to increase the reliability of the results. Moreover, due to their stereocenter, both enantiomers of qc1 and qc7 were docked.

### General Setup of the Simulation Systems

The cryo-EM structure (PDB 7WVW)^16^ was used as a template to build the two types of systems: the binary systems consist of a ligand bound to FPR2 and the ternary ones also include the structure of the α-subunit of the G_i_-protein. As no inactive structure has been solved for FPR2 yet, the activated receptor was also used as a template for the binary systems. This seems reasonable, as the FPR2 structure without a G-protein bound (PDB 6LW5)^23^ is also resolved in the active state and it was shown that FPR1 has a high constitutive activity.^24^ Each system was simulated as triplicates with Gromacs v2020.6.^25^. For the structure of the G-protein, the missing residues 57 to 183 were modelled using the Modeller plugin of Chimera.^26^ The model of the loop with the best zDOPE score was selected. All created models had a GA value of 1.00, which suggests they are reliable.^19^

First, the pre-equilibrated dioleoylphosphatidylcholine (DOPC) bilayer with parameters taken from GAFF and solvated in SPC water created by Siu *et al.*^27^ is doubled in size to obtain a membrane patch with box dimensions of roughly 10*×*10*×*17 nm for the binary systems and 10*×*10*×*21 nm in case of the ternary systems. After the addition of water molecules as a solvent, the system was energy minimized and equilibrated for 100 ps in the NVT ensemble, followed by a 10 ns molecular dynamics simulation (MD simulation) under NPT conditions. Afterwards, the membrane is centered in the box. All simulations were run at a temperature of 310 K.

The receptor was inserted into the membrane according to the orientation in the OPM database^28^ (entry: 6OMM) using a custom Perl script and Chimera. The parameters of the receptor were taken from the AMBER99SB-ILDN force field^29^. Overlapping DOPC molecules were deleted. After visual inspection of the correct positioning of the protein, the system was solvated using the TIP3P water model and any water overlapping with the membrane was deleted. Next Na^+^ and Cl^-^ ions in a concentration of 0.15 mM were added. The parameters of the W-peptide were taken from AMBER99SB-ILDN. GAFF^30^ was used for all other ligand parameters. In the case of the reference systems, W-peptide and fui, the coordinates of their respective experimental structures were used (PDB IDs 6OMM and 7T6S, respectively), which were aligned to the membrane-embedded receptor. The resulting complex was used as the starting point for the simulations. The conservation of contacts and hydrogen bonds (H-bonds) was checked visually. As starting points for the other simulations, their respective docking poses were used. The coordinates were used directly in the case of the binary simulations. For the ternary systems, the structure was structurally aligned with the binary receptor and these coordinates were used for the setup of the protein-ligand complexes. The system was energy minimized using the steepest descent algorithm, followed by a round of minimization with the conjugate gradient algorithm. After successful convergence, the system was equilibrated in 300 consecutive 100 ps simulations. These were run in the NPT ensemble for a total of 30 ns. After every short simulation, water that inserted itself into the membrane was deleted with a custom Perl script.

### Metadynamics

After successful equilibration, the metadynamicss (MetaDs) were run with the MetaD parameters listed in Table S1. The simulation protocol described here was previously published in the publications by Saleh *et al.*^14^, Söldner *et al.*^31^ and Calderón *et al.*^15^. More details about the MetaD protocol can be found in the Supporting Information. For comparison of calculated binding free energys (BFEs) with experimental values, experimental BFEs values were calculated according to the Cheng-Prusoff equation.^32^ The K_i_ values were estimated from the EC_50_/IC_50_ values by dividing them by two due to the lack of information about the assays in the source papers.^33–35^ From these estimated K_i_ values the experimental BFE was derived with following Equation 1:

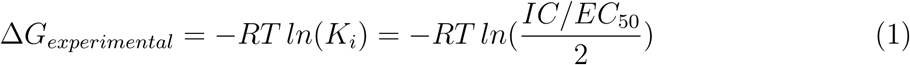

The temperature *T* was set to 310 K as in the simulations (Table S2).

### Trajectory Analysis

All the obtained trajectories were corrected with regard to the periodic boundary conditions and the ligand-protein-complex/protein was centered in the box. Then all of the trajectories of all 32 walkers were concatenated. For the analysis of the ligand poses in the global and local minima, the frames corresponding to the collective variable (CV) values of these minima were extracted. The frames in an area of 0.01 nm around the corresponding minimum CV value tracked with Plumed were taken into account for the extraction. Everything but the protein-ligand complex was omitted from the resulting trajectories to enhance the speed of the analysis and extraction. Two types of Root-Mean-Square-Deviation (RMSD) were calculated after translational and rotational fitting to the Cα atoms of the protein: i) the RMSD of these atoms and ii) the RMSD of the heavy atoms of the respective ligand. For the analysis of the H-bonds, Chimera was used. Here, geometrical and distance criteria were used to determine the formation of H-bond. This was the case for different distances and donor-hydrogen-acceptor angles depending on the type of atoms involved, as described in Mills and Dean^36^. These constraints were relaxed by 0.04 nm and 20°.^19^ Employing the package AlloDy (v1.0.0)^37^, the existence of a contact was judged based on the overlap of the van-der-Waals (vdW)-radii. A contact is recorded if the atoms are closer or equal to 0.5 nm apart. Furthermore, all of the frames extracted from the trajectories were clustered based on their RMSD from the first frame of the trajectory with Gromacs using the gromos method^38^ and a cutoff value of 0.3 nm. The average structures of the resulting clusters that have the lowest RMSD from all other structures in a cluster were written to a pdb file. Visualization and analysis of these clusters were carried out using UCSF Chimera. An overview of the entire workflow is depicted in Figure S3.

## Results

### Initial Binding Poses

Originally, the receptors of the FPR family were characterized by their binding of N-formylated peptides.^39–41^ Nowadays, a wide array of other peptides including N-terminally acetylated and non-modified as well as small-molecule and lipidic ligands are known. WKYMVm (W-peptide) and the small molecule fui served as reference ligands because experimental structures are available. Additionally, the agonists urea, isox and oxad, the partial agonist qc1 and the antagonist qc7 were investigated (Figure S1).^13,42–45^ Moreover, qc1 and qc7 have a stereocenter so both enantiomers are investigated in this work. The (R)-enantiomers are referenced as qc1_r and qc7_r, the (S)-enantiomers as qc1_s and qc7_s. The original publications describing these ligands do not mention their chirality. ^42,43^ To the best of our knowledge, this distinction was never investigated before. The initial binding modes of the investigated ligands were obtained via protein-ligand docking to the orthosteric site. They showed a common motif: hydrogen bonding to the polar triad D106^3.33^, R201^5.38^ and R205^5.42^, coupled with insertion of hydrophobic moieties into a deep hydrophobic pocket at the bottom of the orthosteric site (Figure S5). MetaD simulations were used to refine these poses and identify energetically favorable binding modes.

### Inspection of Obtained Binding Free Energy

The BFEs of the ligands were calculated based on the MetaD simulation. This enables the investigation of possible binding modes and putative unbinding pathways of a diverse set of FPR2 ligands. The average BFEis calculated as the mean of the six simulations of the respective ligand. These can be further distinguished into three simulations per binary and ternary system. The calculated BFEs of the ternary complexes is higher in all investigated systems compared to the corresponding binary complexes except for the binary qc7_r simulation (Table S3). The higher BFE can be explained by the stabilization of an active receptor conformation by the G-protein, where the receptor is closed towards the extracellular side.^8^

The values of the BFEs from Table 1 can be plotted against each other. The coefficient of determination of the averages (R^2^) is 0.73 and the equation of the grey regression line is *y* = 0.91 *x −* 1.4. The average absolute error (AE) is 0.41 kcal/mol and it ranges from -0.65 to 2.20 kcal/mol (Table 1). The correlation between the experimental and calculated BFE is high and the MetaD simulations were able to reconstruct the underlying free energy surfaces (FESs) correctly (2). Therefore, the frames extracted from the CV values of the respective global minimum likely represent the energetically most favorable positions.

**Table 1:** Summary of the experimentally determined and average calculated ligand BFEs.^a^.

| Ligand | Exp. BFE | Calc. BFE ± SD | Abs. Error |
|---|---|---|---|
| W-peptide | -14.79 | -15.90 ± 2.01 | 1.11 |
| fui | -10.86 | -10.98 ± 1.88 | 0.12 |
| urea | -13.76 | -13.16 ± 1.47 | -0.60 |
| isox | -11.77 | -11.12 ± 0.67 | -0.65 |
| oxad | -11.06 | -11.33 ± 0.95 | 0.26 |
| qc1_r | -10.41 | -10.21 ± 0.96 | -0.20 |
| qc1_s | -10.41 | -12.46 ± 1.21 | 2.06 |
| qc7_r | -7.77 | -7.15 ± 0.50 | -0.62 |
| qc7_s | -7.77 | -9.97 ± 1.38 | 2.20 |

<sup>a</sup>All listed values are given in kcal/mol

#### Global Minima of the Reference Ligands

The W-peptide provided a first validation of the MetaD protocol. The global-minimum structures reproduced the experimental cryo-EM pose, with RMSDs below 0.3 nm, while retaining the experimentally observed interactions with the polar triad (Figure 3A, Figure S10A, Figure S10B). Its calculated BFE deviated from experiment by 1.11 kcal/mol, supporting the reliability of the simulations (Figure 2).

**Figure 2:**
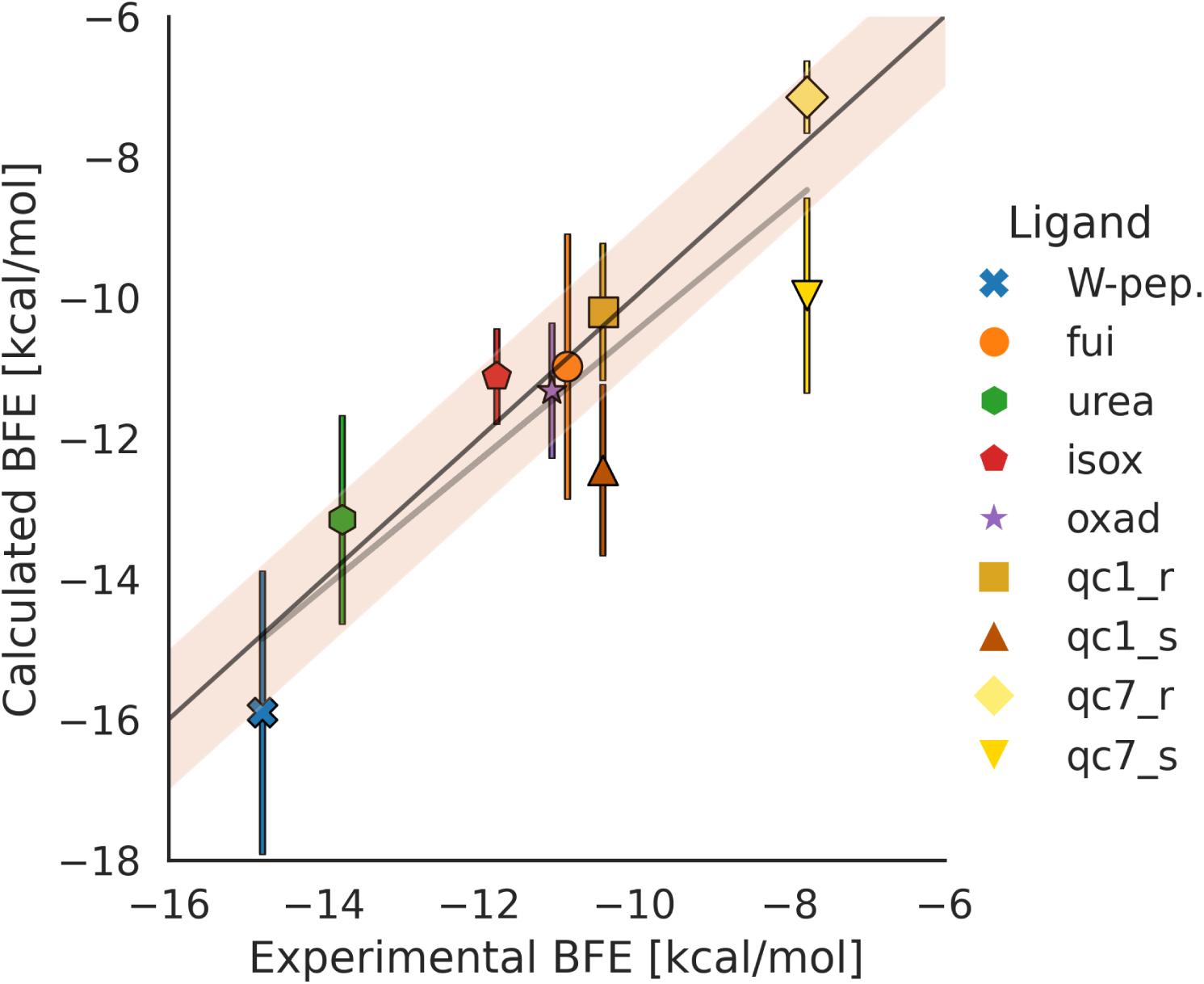
Correlation between the experimental and calculated binding free energies from Table 1. The light grey line indicates the regression line of these values. The black line represents the ideal linear regression and the light orange area around it indicates a deviation of 1 kcal/mol. The error bars represent the estimated standard deviation.

**Figure 3:**
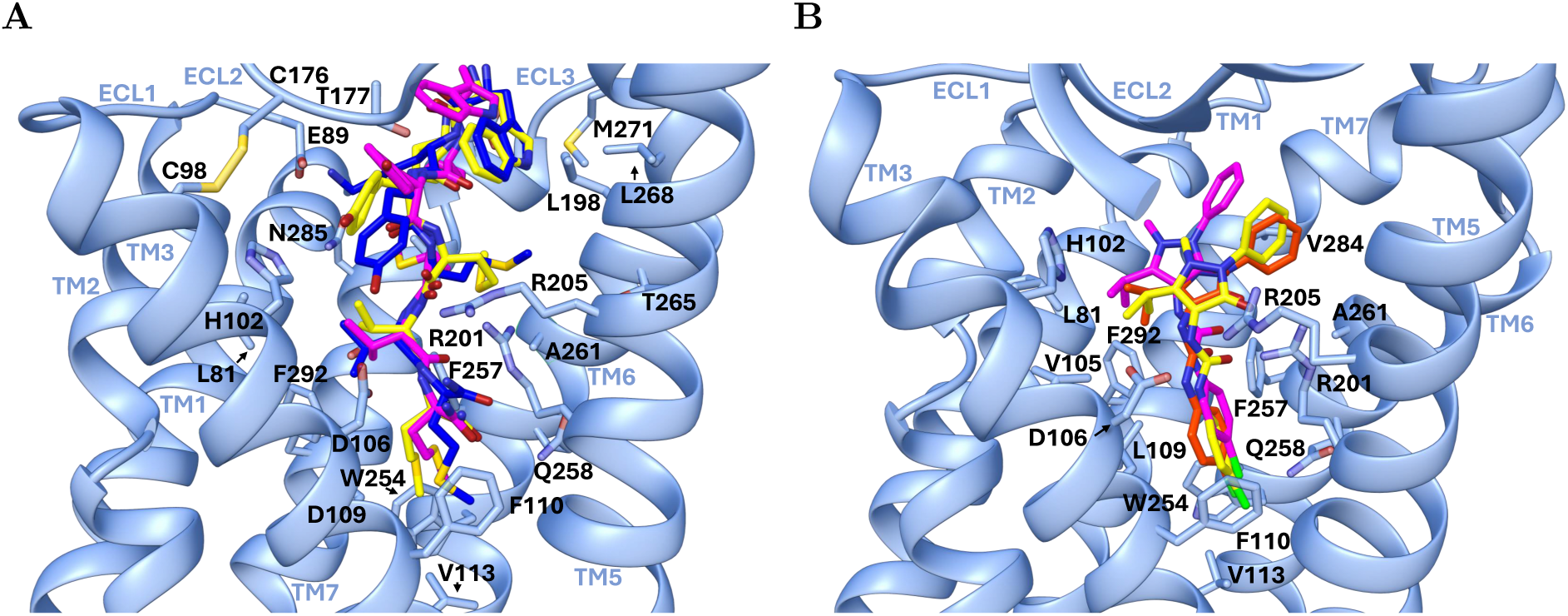
Illustration of the global minimum ligand poses of the reference ligands. A) cryo-EM W-peptide (blue, PDB ID 6OMM), binary global (magenta) and ternary global (yellow) minimum. B) cryo-EM fui (orange, PDB ID 7T6S), binary global (magenta) and ternary global (yellow) minimum.

To demonstrate that the protocol does not only work for peptide ligands, the small molecule fui serves as the second reference. The frames extracted from the global minimum of the binary and ternary fui simulations at the CV value of around 1.1 nm can be well aligned with the pose known from the cryo-EM structure. The average RMSD over all the extracted frames is about 0.2 nm for the two systems. Moreover, the average structure of the most populated cluster of the binary and ternary simulations can be well aligned with the pose of the cryo-EM structure (Figure 3B). The average calculated BFE deviates just slightly from the experimental one (Figure 2). Thus, it can be concluded that the results for fui are reliable and the poses adopted by the molecules in the frames corresponding to the global minimum are comparable to those determined by cryo-EM experiments. This suggests that the MetaD protocol is suited to identify poses that can reproduce experimental small molecule poses.

#### Isox, Oxad and Urea

These three ligands are all classified as agonists.^13^ The urea molecule was developed first and the other two molecules are analogues where the urea motif is replaced by a heteroaryl ring.^12,13^ For isox, an isoxazole ring and for oxad, an oxadiazole ring were used instead of the urea motif of urea. Moreover, they have a 4-chlorophenyl ring instead of a plain phenyl ring (Figure S1C, Figure S1D, Figure S1E). The differences in binding affinity and the resulting binding modes due to these relatively small structural differences are investigated in the following. As depicted in Figure 2 the ranking of the ligands in terms of their EC_50_ values is not perfect. Urea is correctly predicted to have the highest binding affinity but oxad is ranked slightly higher than isox. Their experimentally determined, estimated pK*_i_* values calculated for this work differ by 0.5 units. This small difference and the computational results suggest that the difference in binding affinity between these two ligands might lie within the experimental error margin. On closer inspection, the binary complex of isox is predicted to have a higher BFE, while the BFE of the ternary oxad system is predicted to be higher (Table S3). Therefore, oxad might be able to bind more tightly to an already activated receptor, but isox might bind more tightly to an isolated receptor. Thus, isox might stimulate the receptor to a greater extent, which is reflected in the cAMP assay from which the EC_50_ values were sourced.^13^ However, the AE below 1 kcal/mol for all three average values of all ligands suggests sufficient accuracy. This indicates that the MetaD simulations were probably able to identify binding poses for these ligands that are likely to be correct. Indeed, the analysis of the respective minima revealed plausible binding modes that share similarities with the pose of the reference ligand fui known from its cryo-EM structure (Figure 7A).

##### Urea

The global energy minimum in four of the six simulations is located higher up in the binding site than the docking pose (CV value around 1.6 nm vs. 0.97 nm). The third binary simulation and third ternary simulation have their global minima at a lower CV value of 1.26 nm and a higher CV value of 1.92 nm, respectively (Figure S9C). However, the poses in all global minima of the binary and ternary simulations are similar as the molecule adopts a more horizontal orientation (Figure 4A, Figure 4B). Moreover, the results of the cluster analysis did not differ significantly if these local minima were included instead of all global ones. Therefore, the results for all global minima are described here. The average RMSD of the ligand heavy atoms to the position of the docking pose is high, at 0.7 nm when aligned on the receptor Cα atoms. In this position, the urea motif can form H-bonds with the polar triad and also E89^ECL1^. Most contacts were recorded with R205^5.42^ which suggests a low importance of D106^3.33^ and R201^5.38^ in this pose (Figure S12A, Figure S12B). Isox and oxad have a heteroaryl ring instead of the urea motif and thus cannot form as many H-bonds if they adopted such a horizontal position. Interestingly, in the majority of the frames of the ternary simulation, the 2,6-difluoro-4-methoxyphenyl ring is pointing downwards towards the rotameric switch W254^6.48^ instead of the plain phenyl ring. This hints at the possibility that the orientation of the ligand in the binding site might be turned upside down compared to the initial docking pose (Figure 4B). For isox and oxad, such a binding pose was not observed in any of the frames extracted from the simulations. Thus, it can be concluded that this position of urea is more energetically favorable and explains the higher affinity of urea compared with isox and oxad. Common interacting residues from the binary and ternary simulation that were recorded in the majority of frames are L81^2.60^, M85^2.64^, L198^5.35^, R205^5.42^, F257^6.51^, L268^ECL3^ and V284^7.35^ (Figure S12A, Figure S12B). However, there is a local minimum situated to the left in the binary and ternary simulations at a CV value of 0.93 to 1.08 nm. The frames of both the binary and ternary simulations corresponding to this CV value were extracted and clustered. The average structures of the most populated clusters align well with the binding pose of fui from the cryo-EM structure 7T6S (Figure S6A). Compared with the docking pose, the urea motif is rotated. Thus, interactions with D106^3.33^ and R205^5.42^ at the same time are enabled and the 2,6-difluor-4-methoxyphenyl ring is positioned more upright. Generally, the energy barrier between the global and the local minimum is not high, at around 5 kcal/mol, so it can be assumed that the ligand might be able to alternate between these two positions to directly activate the receptor via direct interactions with W254^6.48^. No other notable local minima were observed in all six simulations.

**Figure 4:**
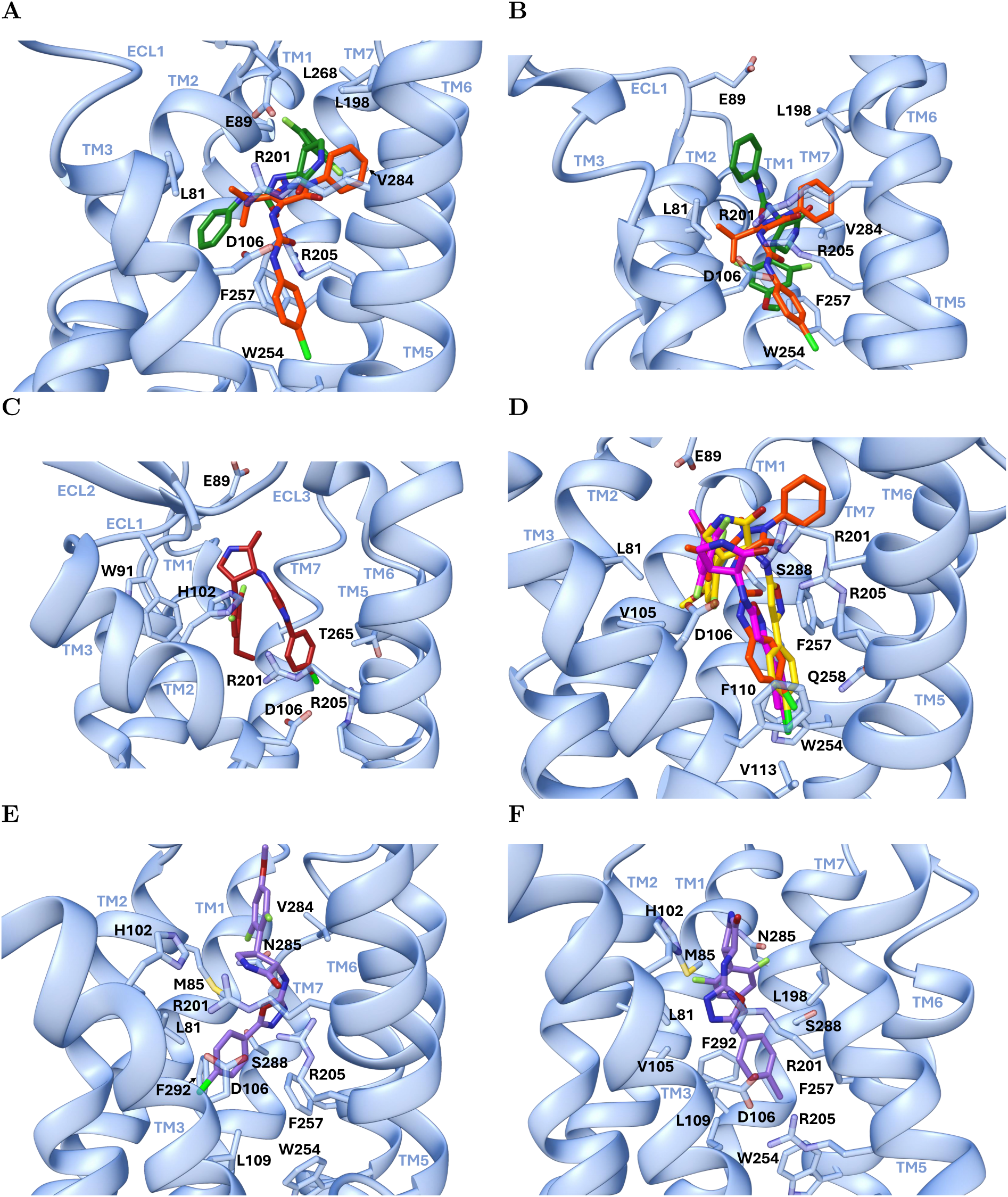
Illustration of the ligand poses of urea, isox and oxad. TM4 is partly omitted to enhance visibility of the poses. In some depitcions fui is shown as orange sticks for comparison. A) Binary and B) ternary global minimum of urea (green). C) Ternary global minimum of isox. (D) Binary (magenta) and ternary local (yellow) minimum of isox E) Binary and (B) ternary group (i) average structures of oxad (purple).

##### Isox

The CV values of the global minima of the six isox simulations span more than 1 nm (Figure S9D). For the binary simulations, the CV value of the global minimum corresponds to around 2 nm and the extracted frames are clustered into 12 clusters. The most populated cluster comprises 63% of frames and here the 2,6-difluoro-4-methoxyphenyl and the 4-chlorophenyl rings are pointing downwards into the orthosteric site. The nitrogen of the pyrrolidinone ring forms a H-bond with the backbone oxygen of E89^ECL1^. Overall, the molecule is situated higher up in the binding pocket in all identified clusters and can not form any direct interactions with W254^6.48^ which is also shown by the contact analysis of all three simulations (Figure 4C). Instead, contacts are recorded with E89^ECL1^, W91^23.50^, H102^3.29^, R205^5.42^ and T265^6.59^ in at least half of all frames of the three binary simulations (Figure S13A). However, in one of the three simulations, a local minimum is visible to the left of the global one and the frames extracted from this CV value of around 1.28 nm align very well with both the known binding pose of fui and the docking pose. The local minimum is not as clearly visible in the FESs of the other two simulations (Figure S9D). The average structure is shown to be inserted deeper into the deep hydrophobic pocket than the reference structure (Figure 4D).

The frames of the global minimum of the ternary complex are divided into three clusters, where the most populated cluster encompasses more than 90% of the frames. The average structure of this most populated cluster can be well aligned with the known binding pose of fui. The RMSD to the docking pose is 0.44 nm and the 2,6-difluor-4-methoxyphenyl is pointing more downwards, while the pyrrolidinone ring is pushed upwards compared to the docking pose. However, the general positioning in the binding pocket of the docking pose is retained, as suggested by similar CV values (docking pose 1.12 nm vs. minima 0.95 to 1.27 nm). In this position, the nitrogen atom of this moiety can form interactions with E89^ECL1^ and H102^3.29^, which further stabilizes this pose. Interactions are also recorded in the majority of the frames with L81^2.60^, V105^3.32^, D106^3.33^, L109^3.36^, V113^3.40^, R205^5.42^, G209^5.46^, F257^6.51^, Q258^6.52^ and S288^7.39^. In 84% of frames interactions with the rotameric switch W254^6.48^ are recorded (Figure S13B).

The simulations suggest that there are two possible binding sites for isox. The first binding site, located at a CV value of around 1.9 nm, is the global minimum of the binary simulations and a local minimum found in two ternary simulations (Figure 4C, Figure S6B). The second binding site is the global minimum of the ternary simulations and a local minimum of one binary simulation at a CV value of around 1.3 nm. This binding mode is the most similar to the binding pose of fui in its cryo-EM structure and interactions with the rotameric switch W254^6.48^ are found (Figure 4D). In the simulations where multiple minima are found, the barriers between them are generally not higher than 2.5 kcal/mol, which indicates that isox is able to alternate between these different binding modes and can thus directly activate the receptor through direct interactions with W254^6.48^.

##### Oxad

The CV value of the global minimum ranges from 1.17 nm to 1.56 nm. In the FESs, multiple global and local minima are identified (Figure S9E). They can be divided into two distinct groups: (i) minima at CV values around 1.5 nm and (ii) at CV values close to the docking pose (1.18 nm).

Group (i) includes the global minimum of four simulations (second and third simulation of the binary and ternary complex) and local minima of the first binary and ternary simulation. The cluster analysis of the extracted frames of the binary simulations of group (i) yielded eight clusters and the most populated cluster contains 73% of frames. For the ternary simulations, the cluster analysis led to three clusters and 98% of frames are included in the most populated cluster. The respective average RMSD to the docking pose is 0.6 nm and 0.45 nm. The high RMSD of the simulations reflects the higher position in the orthosteric site compared to the docking pose. In the majority of frames, common interactions for all six simulations were recorded with the residues L81^2.60^, M85^2.64^, H102^3.29^, V105^3.32^, D106^3.33^, L109^3.36^, R201^5.38^, R205^5.42^, F257^6.51^, V284^7.35^, N285^7.36^, S288^7.39^ and F292^7.43^ (Figure 4E, Figure 4F and Figure S14A, Figure S14B). A direct interaction with W254^6.48^ was not observed for the binary simulations but was recorded in 83% of the frames of the ternary simulations.

Group (ii) consists of the global minimum of the first binary and ternary simulation (CV values of 1.17 nm and 1.3 nm, respectively) and the local minima of three simulations (second and third binary simulation and third ternary simulation). The cluster analysis of the frames extracted from these lower CV values of around 1.2 nm resulted in 12 clusters with an average RMSD of 0.4 nm to the docking pose in the case of the three binary simulations. The frames extracted from the lower minimum of the two ternary simulations resulted in four clusters and the average RMSD is 0.4 nm to the docking pose. The feature that both average structures share is the positioning of R205^5.42^, which is bent towards R201^5.38^ and D106^3.33^. Therefore, the ligand is not inserted between R201^5.38^ and R205^5.42^ (Figure S6C). In the case of the binary system, this hinders interactions with D106^3.33^, as no interactions with this residue are recorded for this system. However, contacts with W254^6.48^ are still possible, as the contact analysis revealed. In 59.5% and 87% of frames of the binary and ternary simulations, a direct interaction between the ligand and the rotameric switch was recorded. In more than half of all frames of the binary and ternary complex interactions were detected with L81^2.60^, V105^3.32^, L109^3.36^, R201^5.38^, R205^5.42^, F257^6.51^, V284^7.35^ and N285^7.36^ (Figure S14C, Figure S14D). Compared to the pose of group (i) fewer interactions with residues situated higher up in the binding site, such as M85^2.64^, H102^3.29^ or S288^7.39^, were identified. As group (i) was identified more often as the global minimum, this suggests that these interactions are more favorable for the ligand than enhanced interactions with the rotameric switch. This might explain the lower EC_50_ of oxad compared to isox as it suggests that while oxad binds more tightly, isox is able to initiate the activation cascade more efficiently through direct contact with W254^6.48^. No other pronounced minima were observed in all six FESs of the oxad simulations.

#### Qc1 and Qc7

Qc1 is a partial-agonist and qc7 is classified as an antagonist.^42,43^ It was shown that qc7 can not fully displace [^125^I]WKYMVm in competition binding assays.^43^ Qc1 and qc7 are selective for FPR2 and are not able to activate FPR1.^43,45^ However, the only difference between these two ligands is a methyl group, as qc1 has a methoxyphenyl group and qc7 features a hydroxyphenyl group instead. Moreover, in the papers that reported the discovery of these molecules, there were no remarks about stereochemistry and thus the racemic mixture was likely used for the assays they conducted.^42,43^ Due to this fact, a total of twelve simulations per molecule were conducted to get a more complete picture of the binding modes. Qc1 and qc7 are correctly ranked in terms of their EC_50_/IC_50_ values (Figure 2). However, the (S)-enantiomers are predicted to have a higher binding affinity than the (R)-configured ones. The observed differences in their binding modes are reported below.

##### Qc1_s

The six FESs of qc1_s all have a clearly defined global minimum that is surrounded by energy barriers above 5 kcal/mol (Figure S9F). The RMSD of the binary and ternary complex to the docking pose is 0.37 nm and 0.35 nm, respectively. The cluster analysis of the binary simulations resulted in seven clusters. The most populated cluster encompasses 75% of frames and the average structure shows a similar orientation in the binding pocket as the docking pose (Figure 5A), but it is situated slightly higher up in the binding site as suggested by the higher CV value (1.20 nm vs. 1.45 nm). The butoxy group is inserted into the deep hydrophobic pocket; the 4-methoxyphenyl moiety is pointing towards TM2 and TM3 and the quinazolinone ring is facing in the opposite direction towards TM5 and TM6. For the ternary complex, a single cluster was identified. The average structure of this cluster is also located higher in the binding pocket, as in the docking pose. The butoxy moiety is bent towards L109^3.36^, away from the rotameric switch (Figure 5B). Consequently, only in the binary simulation were contacts observed in around 45% of frames with W254^6.48^ and in 40% of frames with F110^3.37^ (Figure S15A, Figure S15B). The methoxyphenyl is buried in a hydrophobic pocket lined by C98^3.25^, H102^3.29^, I103^3.30^, V160^4.60^, L164^4.64^, C176^45.50^ and L198^5.35^ (Figure S7A). This pocket is located directly under the ECL2 and above R201^5.38^ and in the binary simulation the methoxyphenyl ring is not often inserted into the pocket. This might explain why the energy barriers for unbinding are lower in the FES of the binary simulation. For the binary simulation, this barrier is around 5-7 kcal/mol and in the ternary simulation, this is more than 10 kcal/mol.

**Figure 5:**
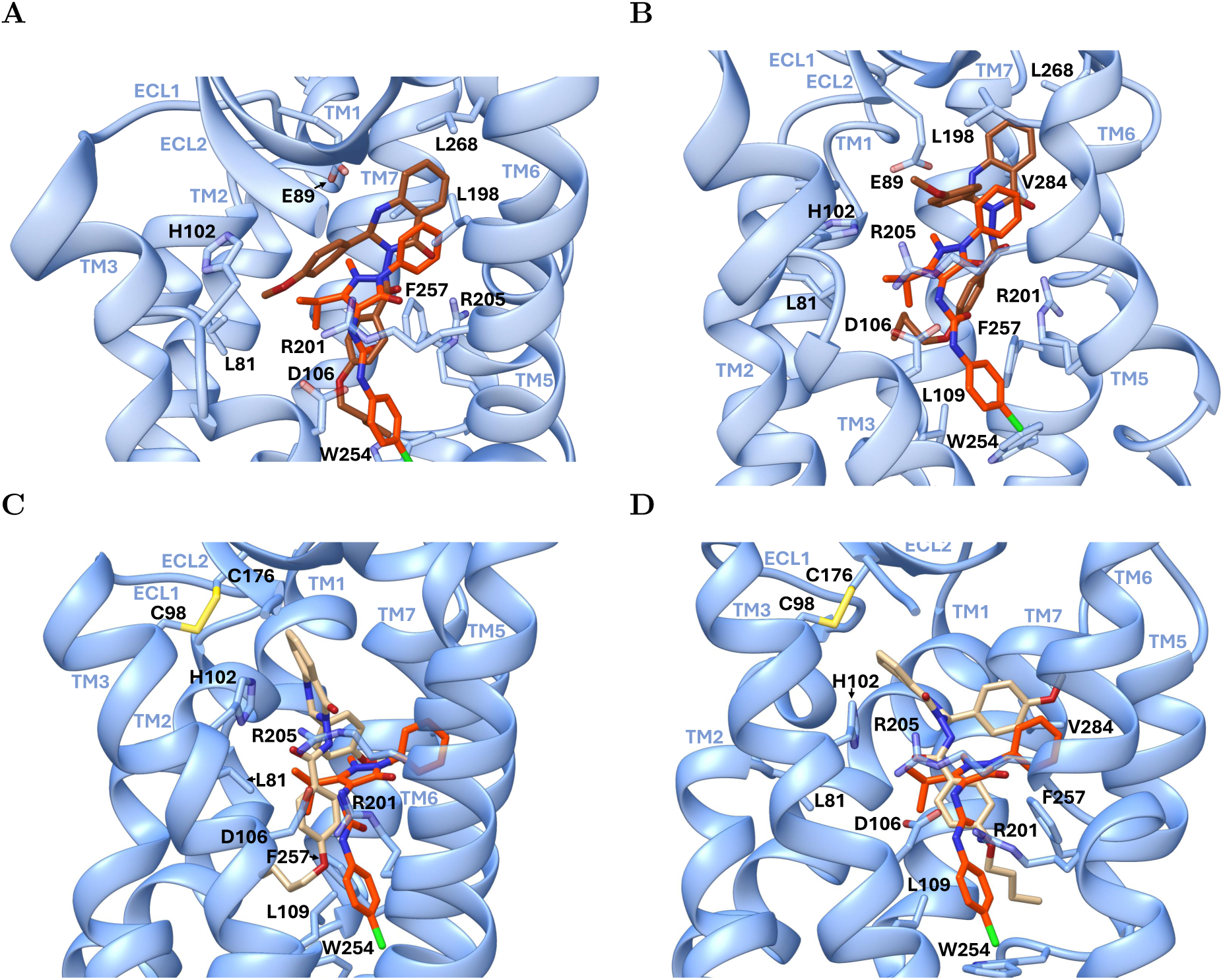
Illustration of the ligand poses of qc1_s (brown) and qc1_r (light brown). TM4 is partly omitted to enhance visibility of the pose. A) Binary and B) ternary global minimum of qc1_s. C) Binary and D) ternary global minimum of qc1_r.

Common interactions of all six simulations found in the majority of the frames are L81^2.60^, E89^ECL1^, H102^3.29^, D106^3.33^, L109^3.36^, L198^5.35^, R201^5.38^, R205^5.42^, F257^6.51^, G264^6.58^, L268^ECL3^ and V284^7.35^ (Figure S15A, Figure S15B).

##### Qc1_r

The global minima of all six qc1_r simulations are situated at CV values of 1.4 nm (Figure S9G). The cluster analysis resulted in three clusters for the binary and ternary simulations and for both systems the most populated cluster encompasses more than 90% of the extracted frames. The average structures of the most populated clusters show that the molecule adopts a vertical position in the binding site similar to the docking pose. In contrast, the 4-methoxyphenyl group of the average structures is pointing towards TM6 and TM7 instead of towards TM5 and the molecule is positioned more in the center of the orthosteric site. The average RMSD to the docking pose is 0.45 nm and 0.41 nm for the binary and ternary simulation, respectively, showing the binding pose refinement through the MetaD simulations. Common interactions that occur in more than half of all frames of all global minimum frames are L81^2.60^, H102^3.29^, L109^3.36^, C176^45.50^, R201^5.38^, R205^5.42^, F257^6.51^ and V284^7.35^ (Figure S16A, Figure S16B). Compared with qc1_s, the molecule is rotated by 180°. Therefore, the quinazolinone is located close to ECL2 and the methoxyphenyl ring is positioned in the center of the binding site and forms interactions with V284^7.35^. Moreover, this pose seems to disfavor interactions with D106^3.33^ of the polar triad, which was an important interaction in the simulations of the reference compounds. In this position, the butoxy chain forms tight interactions in the hydrophobic pocket mainly with L109^3.36^ but also in 43% and 60% of frames of the binary and ternary simulations with the rotameric switch W254^6.48^. This suggests that this agonist can directly induce activation of the receptor if it reaches the orthosteric site. However, in the FESs there are three local minima visible at higher CV values that correspond to binding sites where no direct interactions with the rotameric switch are possible (Figure S9G,Figure S7C).

##### Qc7_s

Due to the distinct differences in the global minima of the FESs of the binary and ternary complexes of this ligand, the two systems are discussed individually.

First, the global minimum of the binary qc7_s simulations is discussed, which is situated at a value of approximately 1.65 nm (Figure S9H). In all extracted frames, a very similar binding mode is adopted by the molecule, which is reflected by the single cluster resulting from the cluster analysis. Common interactions were formed in over 90% of all frames with L81^2.60^, E89^ECL1^, H102 ^3.29^, D106^3.33^, L109^3.36^, Y175^ECLL2^, C176^45.50^, T177^45.51^, L198^5.35^, R201^5.38^, R205^5.42^, L268^ECL3^ and L272^ECL3^ (Figure S17A). The RMSD to the docking pose is in a lower range, at 0.39 nm. However, in the average structure of the cluster, the butoxy chain is not pointing towards W254^6.48^, but it is instead oriented outwards and inserted into a pocket below the residues R201^5.38^ and R205^5.42^ (Figure 6A). This pose can be aligned very well with the pose of the partial agonist bocMLF of FPR1^46^, explaining why qc7 was classified as an antagonist. The pocket in which the alkyl chain is inserted is lined by the hydrophobic residues F110^3.37^, L156^5.56^, T157^4.57^, P159^4.59^, A200^5.37^ and I204^5.41^. Direct contacts are only recorded with I204^5.41^ in most frames. Due to the insertion between TM3 and TM5, the distance between these helices increases and TM4 rotates. In this way, *, e.g.*, P159^4.59^ is turned downward toward I208^5.45^ and F110^3.37^ is pushed outward. In the average structure, the distance between the Cα atoms of I204^5.41^ and T157^4.57^ increases to distances greater than 1.1 nm, while this distance is smaller than 1 nm if there is no hole visible on the surface. The hole is also visible in the cryo-EM structures of FPR2. However, the ligands resolved in the available structures all have polar groups such as formyl or amide groups facing in this direction, which do not fill out this pocket and instead lead to the formation of H-bonds with the polar triad (Figure 6B). Thus, agonists tend to increase the H-bond network with the polar triad, while partial agonist/antagonists tend to disrupt it.^46^

**Figure 6:**
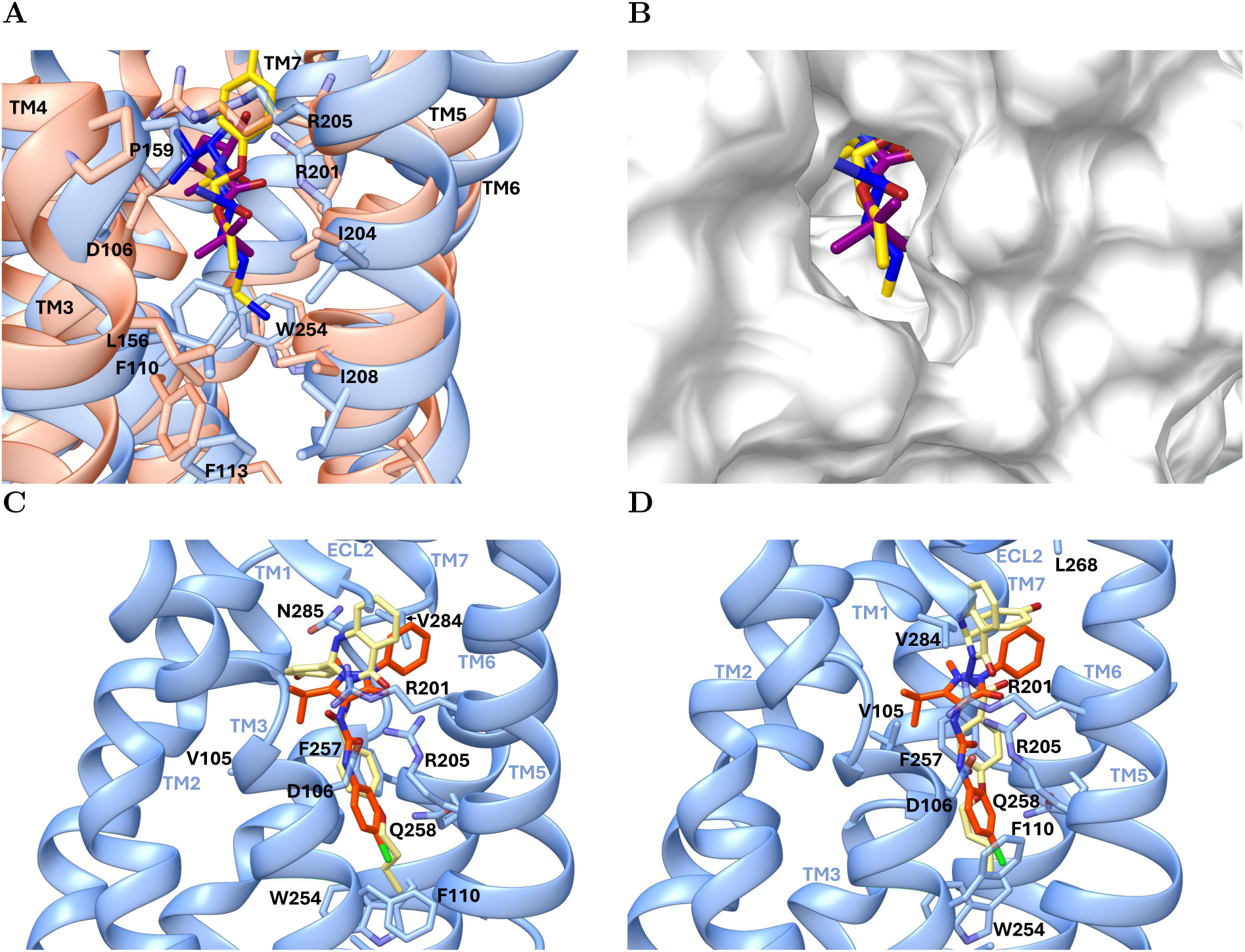
Illustration of the ligand poses of qc7_s (yellow) and qc7_r (light yellow). TM4 is partly omitted to enhance visibility of the pose. A) Focused view of the binary global minimum of qc7_s hydrophobic antagonist pocket aligned with W-peptide (blue, 6OMM) and f-Boc (MD Simulation pose in FPR1, purple). B) Surface of hydrophobic antagonist pocket. C) Binary global minimum and D) ternary global minimum of qc7_r.

The average structure of the most populated cluster shows the insertion of the butoxy group into the hydrophobic pocket below the polar triad, while in the frames of the ternary simulation no insertion into this pocket was observed. A detailed description of the binding mode of the ternary simulation can be found in the Supplementary Information. Notably, there were no contacts formed with F110^3.37^ and W254^6.48^ in any of the simulations (Figure S17A, Figure S17B), which might be responsible for their antagonist activity. For the ternary complex, contacts are identified in 80% of frames with V284^7.35^, which suggests that the molecule is generally situated closer to TM7.

##### Qc7_r

Contrary to all other simulations, the binary complex of qc7_r has a higher binding free energy than its ternary complex (Table S3). This might also contribute to the antagonistic effect for qc7_r because the ligand binds with a higher affinity to the binary complex compared to the G-protein-bound conformation, which induces the antagonistic effect. Moreover, only in 40% of the frames extracted at the global minimum CV value is there a contact with W254^6.48^ (Figure S18A, Figure S18B). The cluster analysis of the binary simulations led to four clusters with the most populated cluster including more than 80% of extracted frames (Table S4). Its RMSD to the docking pose is 0.49 nm on average. For the ternary simulations, the cluster analysis yielded three clusters and almost all frames are included in the most populated one (Table S4). The RMSD here is 0.43 nm. All global minima are situated at CV values of around 1.3 nm, which is similar to the docking pose (Figure S9I). Indeed, the general position in the orthosteric pocket was retained, though the molecule adopts a more vertical position in the most populated clusters of the binary and ternary systems, which explains the RMSD of over 0.3 nm. Both average structures share similarities with the pose of the reference structure of fui as common interactions were recorded for both systems with the polar triad D106^3.33^, R201^5.38^ and R205^5.42^, hydrophobic residues V105^3.32^, L109^3.36^, V113^3.40^, F257^6.51^, L268^ECL3^ and V284^7.35^ as well as Q258^6.52^ and N285^7.36^ (Figure 6C, Figure 6D and Figure S18A, Figure S18B). Contacts with the rotameric switch W254^6.48^ are recorded in 42% of frames of the binary simulations and 71% of the ternary ones. Contacts with F110^3.37^ were recorded in around 50% of frames of both simulations (Figure S18A, Figure S18B).

In the global minimum pose, there is no direct formation of a hole like in the binary qc7_s simulations, which can be explained by the fact that R205^5.42^ is pushed towards D106^3.33^ and R201^5.38^. The molecule is not inserted in between these residues as in the other enantiomer. Therefore, no insertion into this hydrophobic pocket is recorded, although such a hole is visible in the structure of the most populated cluster of the binary global minimum.

#### Comparison of Binding Modes: Peptides and Small Molecules

All initial docking poses were further refined through the simulation protocol. The analysis of the extracted frames of the simulations at global or local energy minima in the FES of the five ligands urea, isox, oxad, qc1 and qc7 shows that they can adopt similar poses as the reference ligands fui and W-peptide in their respective cryo-EM structures (Figure 7).

**Figure 7:**
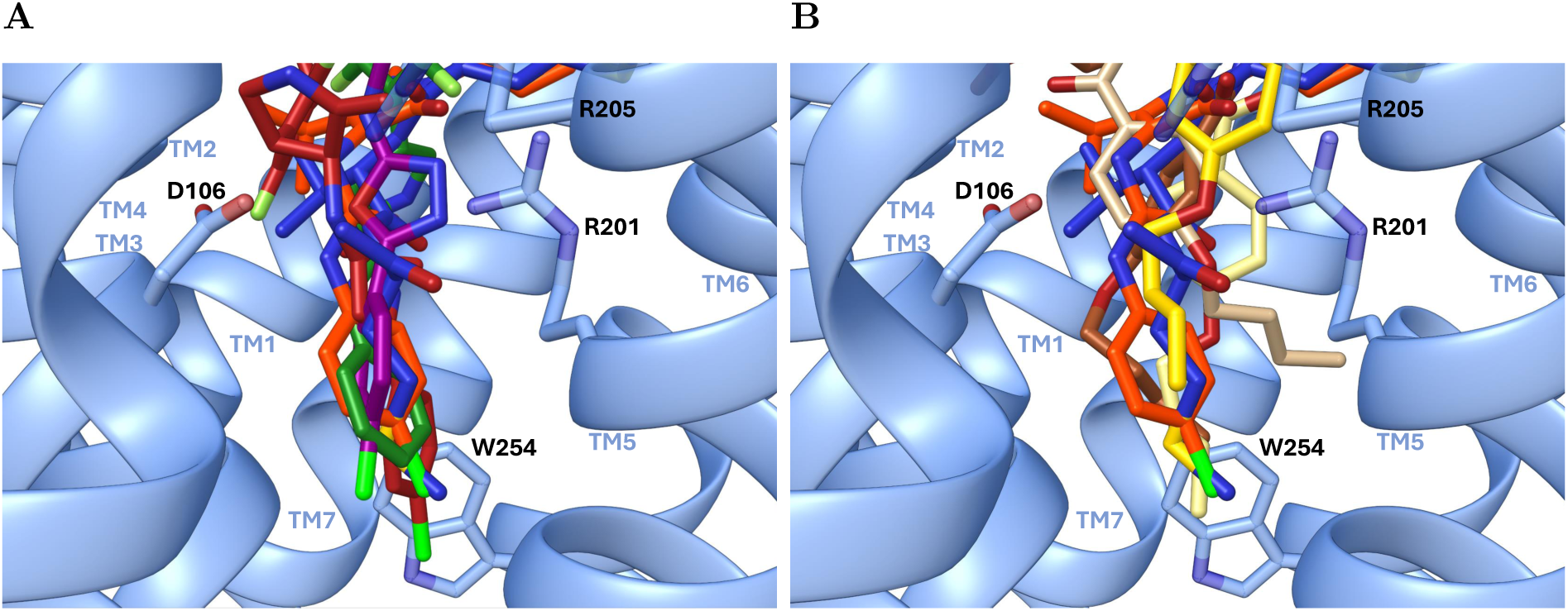
Alignment of the cryo-EM structure poses of the W-peptide (6OMM, blue) and fui (7T6S, orange) with all investigated ligands. A) Average structures of the local minimum of the binary urea (green) and binary isox (red) simulations and the average structure of the binary oxad global minimum (purple). B) Average structures of the global minimum frames of binary qc1_s (brown) and qc7_s (yellow) and ternary qc1_r (light brown) and qc7_r (light yellow) simulations.

In most poses, the 4-chlorophenyl (isox, oxad), phenyl (urea) or butoxy group (qc1, qc7) is inserted or at least pointing in the direction of the deep hydrophobic pocket. The 2,6-difluoro-methoxyphenyl ring or the quinazolinone ring at the opposite end of the molecules points to a hydrophobic region at the entrance of the orthosteric pocket in this position and residues located in TM2 and TM3, *e.g.*, S84 and M85, were identified as important contacts in all 54 simulations (Figure 8). This might provide an explanation for the selectivity of these five molecules over FPR1 because the more hydrophobic residues S84^2.63^ and M85^2.64^ of FPR2 are replaced by the two basic and bulkier residues R84^2.63^ and K85^2.64^ in FPR1. Moreover, L81^2.60^ and H102^3.29^ are also mutated to bulkier phenylalanines. This way, the position where they form a hydrophobic contact with W254^6.48^ is not as favorable. Thus, the activation is not initiated and lower EC_50_ values are measured in the experiment.

**Figure 8:**
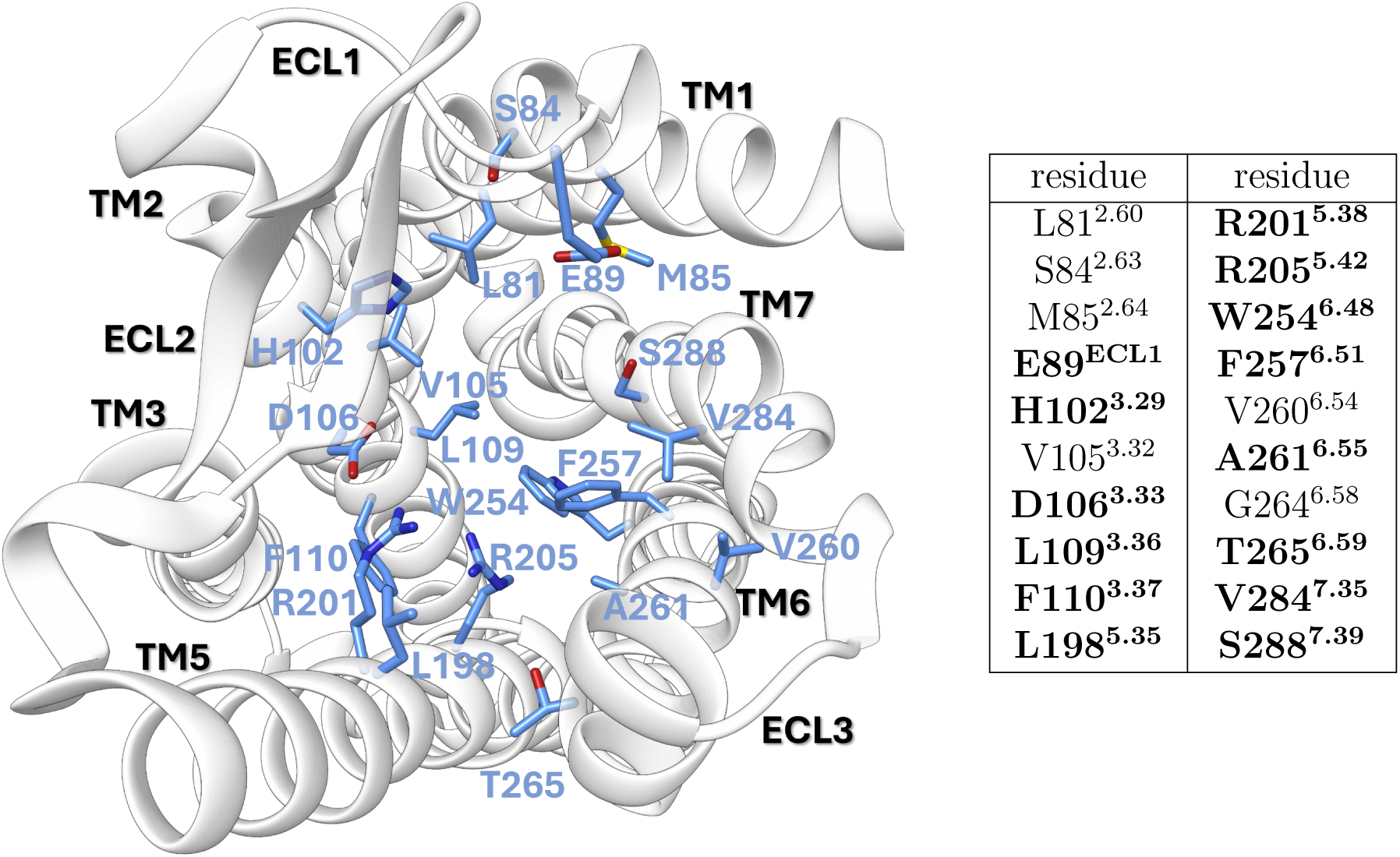
Contacts occurring in the small-molecule and W-peptide simulations that were found in more than half of all 54 simulations. Bold residues were also identified as interactions in PDB 6OMM.

In the global minimum position of fui, the less bulky isopropyl moiety is pointing in the direction of S84^2.63^ and M85^2.64^ (Figure 3B). This might explain the missing selectivity of fui for FPR2 over FPR1. The binding affinity of WKYMVm is also lower for FPR1 than for FPR2. The positively charged Lys2 residue and N-terminus are both pointing upwards in the experimental structures and the extracted minimum frames of FPR2 and might thus be situated in proximity of the also positively charged residues R84^2.63^ and K85^2.64^ in FPR1 (Figure 3A). In contrast, residues lining the deep hydrophobic pocket (V105^3.32^, L109^3.36^, F110^3.37^, L198^5.35^, W254^6.48^) and the polar triad (D106^3.33^, R201^5.38^, R205^5.42^) are all conserved, rationalizing the idea that while certain molecules bind more tightly to FPR1, FPR2 is more promiscuous.^45^

## Discussion

In this work, possible binding modes of a diverse set of ligands for FPR2 were investigated. With the enhanced sampling method MetaD, the BFE was calculated with sufficient accuracy. Based on these trajectories, the binding modes of these ligands were investigated in detail. Our simulations reveal a common binding architecture for FPR2 ligands in which the polar triad D106^3.33^, R201^5.38^ and R205^5.42^ anchors ligand binding above a deep hydrophobic pocket. This architecture is shared by small molecules and peptides, suggesting that their binding modes are more similar than previously thought. For agonists, direct interaction with the rotameric switch W254^6.48^ provides a plausible mechanism for initiating the receptor activation cascade. Differences in access to this interaction may therefore help explain differences in efficacy that are not captured by binding affinity alone.

Additionally, it was possible to generate hypotheses about the selectivity of urea, oxad and isox for FPR2 and also explain their difference in binding affinity. The results suggest that their binding mode is probably similar to the binding pose of the reference ligand fui in its cryo-EM structure.

The simulations suggest that both qc1 and qc7 exhibit stereochemistry-dependent binding modes that may contribute to their pharmacological profiles, a distinction that could not be resolved in the original studies because the enantiomers were not characterized separately and were likely tested as racemates.^42,43^ For qc1, the two enantiomers adopt essentially inverted orientations within the orthosteric site. In qc1_s, the methoxyphenyl group occupies a hydrophobic sub-pocket beneath ECL2, while the butoxy chain extends into the deeper pocket and contacts W254^6.48^. In qc1_r, this arrangement is reversed, placing the methoxyphenyl group toward TM6/TM7 and less favorably positioned with respect to D106^3.33^. Consistent with these differences, qc1_s has a more favorable calculated BFE than qc1_r (-12.46 kcal/mol vs. -10.21 kcal/mol). Because the experimental EC_50_ reflects the racemate, this predicted difference cannot be directly related to the individual enantiomers, and the relatively large BFE error for qc1_s (2.06 kcal/mol) warrants caution. The calculations therefore suggest, but do not establish, that the (S)-enantiomer may contribute disproportionately to qc1’s partial agonism. For qc7, the enantiomers suggest two potentially distinct mechanisms of antagonism. qc7_s adopts a pose in which the butoxy chain occupies a hydrophobic cleft beneath the polar triad, similar to the binding mode reported for bocMLF, but makes no contact with W254^6.48^ across the six simulations. Loss of this rotameric-switch interaction provides a plausible explanation for its antagonism, although this remains inferential. qc7_r, in contrast, retains partial W254^6.48^ engagement but is the only ligand for which the calculated binary complex is more favorable than the ternary complex. If this difference is not attributable to simulation uncertainty, it could indicate preferential stabilization of the non-activated receptor state. Thus, the antagonism observed for racemic qc7 may reflect distinct enantiomer-specific mechanisms rather than a single shared binding mode. These interpretations remain hypotheses pending experimental characterization of the resolved enantiomers. After completion of this work, the cryo-EM structure of qc1 bound to FPR2-Gi (PDB ID 8ZBW) provided independent experimental evidence supporting several features of our computational models.^47^ The structure confirms the involvement of the polar triad and shows (R)-qc1 adopting an activated-state pose in which its butoxybenzene group occupies a lateral cleft between TM4 and TM5, while the 4-methoxyphenyl group contacts W254^6.48^. This closely parallels the cleft identified for qc7_s, where the corresponding butoxy chain occupies the same general region, but the hydroxyphenyl group fails to engage W254^6.48^. Given that qc1 and qc7 differ only by this methoxy-to-hydroxy substitution, the experimental structure provides independent support for the relevance of this cleft and strengthens the hypothesis that loss of terminal-aryl engagement with W254^6.48^ contributes to qc7’s reduced efficacy. Notably, the subsequently resolved (R)-enantiomer is also the qc1 enantiomer for which our calculated BFE agrees most closely with the experimental value (-0.20 kcal/mol deviation), whereas qc1_s substantially overestimates the experimental affinity (2.06 kcal/mol deviation). Thus, although the experimental affinity was obtained for undefined stereoisomers, the agreement between the calculated affinity of qc1_r and the subsequently resolved experimental structure provides retrospective support for the (R)-enantiomer as the structurally and energetically consistent binding species. The structure does not, however, directly establish the enantiomer-specific mechanisms or affinity differences predicted here, which remain to be tested experimentally.

The results presented in this work might prove useful for the development of novel compounds that exploit the proposed binding mode of agonists and thus predict their mode of action based on their ability to interact directly with W254^6.48^. The identification of a hydrophobic pocket similar to FPR1 and ATII receptor might also be helpful in the effort of designing novel antagonists. For the design of these ligands, bulky and small hydrophobic groups like an isopropyl group and the use of mostly polar moieties are imaginable, so that direct interactions with W254^6.48^ are not possible. Bulky groups are inserted into the TM3-TM5 hydrophobic pocket, disrupting interactions within the polar triad.

The investigation of local minima along the unbinding path revealed possible allosteric sites of binding and might enable the development of novel small-molecule allosteric modulators. This might lead to an enhanced selectivity for FPR2.

The possibility that one of the ligands might have a biased signaling profile was not investigated. It is conceivable that one of the ligands stabilizes a receptor conformation that enables the binding of arrestins instead of a G-protein. This might also explain why some of the ligands’ free energy of binding was not as accurately predicted by the MetaD simulations.

## Acknowledgement

J.M., S. M. and O. K. are grateful for the funding received from the German Research Foundation (DFG) in the context of the research training group “Chemical biology of ion channels (Chembion)” (GRK 2515). O.K. additionally acknowledges the funding provided through the Heisenberg program (KO4689/5-2) by the DFG. The authors gratefully acknowledge HPC resources provided by the Erlangen National High Performance Computing Center (NHR@FAU) under the NHR project k101ee. This work was carried out using the open-source, community-developed PLUMED library, version 2.7.2

## Supporting Information Available

The following files are included:

- SI_Massa_et_al_Metadynmaics_FPR2.pdf: More details on calculations, workflow, contacts and the used software as well as individual FES plots and details regarding the clustering and CV values are available.

