## Supporting Information for "Metadynamics Elucidate Small Molecule Binding to FPR2"

E-mail: oliver.koch@uni-muenster.de

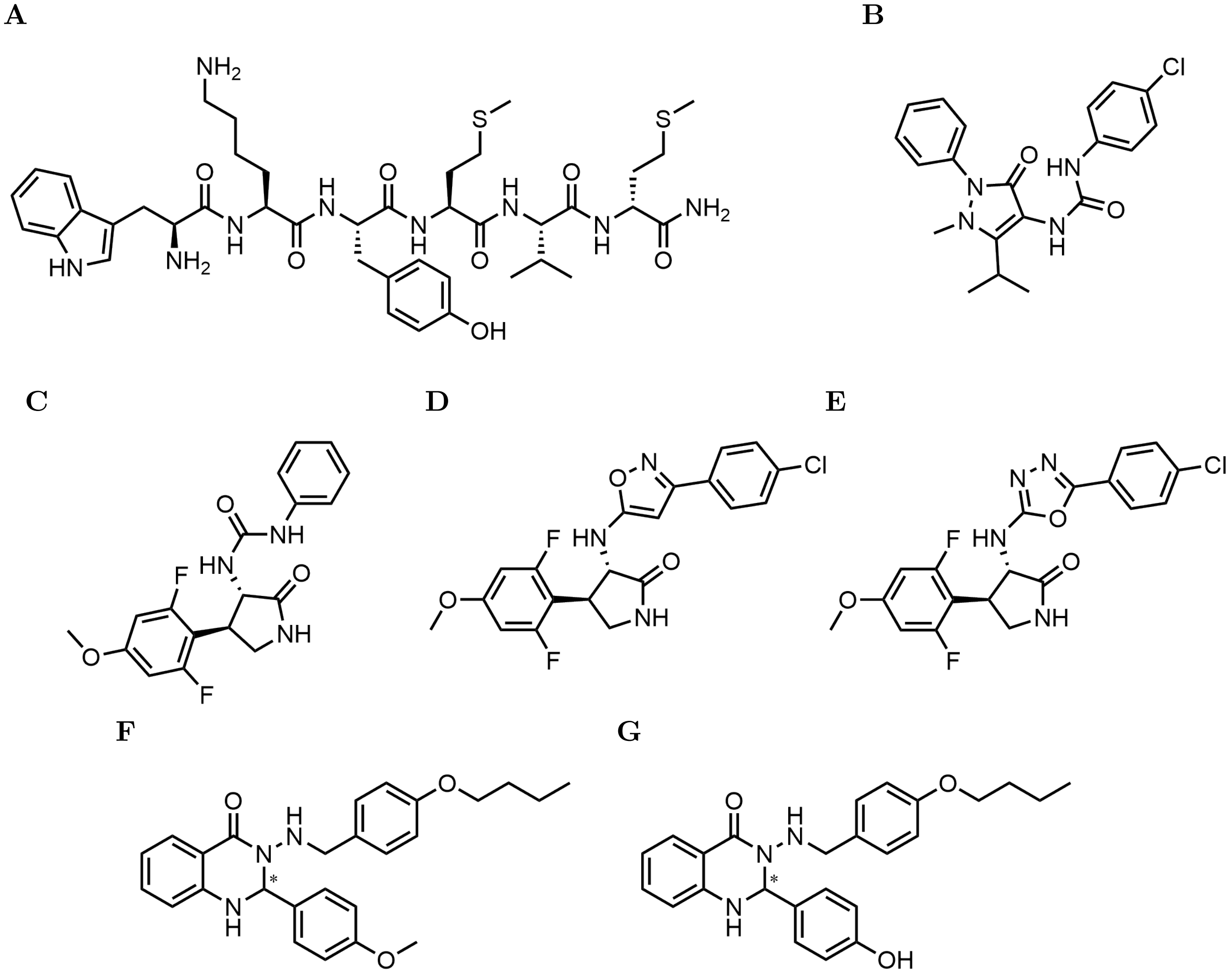



Figure S1: Ligands of FPR2 used in this computational investigation. For every compound an acronym and a measure of its binding affinity is given. (A) WKYMVm (W-peptide), $EC_{50}$ 0.075 nM[1] (B) Compound 43 (fui), $EC_{50}$ 44 nM[2] (C) Phenylurea (urea), $EC_{50}$ 0.41 nM[3] (D) Isoxazole (isox), $EC_{50}$ 10 nM[4] (E) Oxadiazole (oxad), $EC_{50}$ 32 nM[4] (F) Quinazolone C1 (qc1), $IC_{50}$ 92 nM[5] (G) Quinazolone C7 (qc7), $IC_{50}$ 6653 nM[5]

### Further local minima of isox

In the free energy surface (FES) of two ternary simulations, local minima are visible to the right of the global minimum. Frames were extracted from collective variable (CV) values of 1.6 nm, 1.97 nm (first ternary simulation) and 1.84 nm (third ternary simulation), visible in Figure S9D. These extracted frames are clustered into three clusters and interactions occurring in at least 50% of frames are $T177^{45.51}$, $L198^{5.35}$, $R205^{5.42}$, $L268^{ECL3}$ and $V284^{7.35}$ (Figure S6B). Although the CV values of these local minima are similar to those of the binary global minimum, no common, important interactions between the binary and ternary minima were identified.

### Further Minima analysis of qc1_rs and qc7_rs

## Qc1_s

There are two local minima visible in the FESs that are found at similar CV values in each of the six simulations of qc1_s. The first local minimum is found at a CV value of around 2.35 nm (Figure S9F). The molecule is on its way to unbinding, as shown by increased contacts with residues of the extracellular loops (ECLs) like $L268^{ECL3}$ (Figure S7B).

The second local minimum is found at CV values above 3 nm. These frames show diverse poses as shown by the cluster analysis, which resulted in eleven and six clusters for the binary and ternary simulations. In general, the molecule is situated even higher up in the binding pocket and forms more extensive contacts with the ECLs and residues that are located at the upper end of the seven transmembrane helices (7TM) like $I195^{5.32}$ or $K278^{7.29}$ (Figure S7B). In the first binary simulation, there is also a small dip in the FES at a CV value of 3.89 nm. Only thirteen frames were extracted from the whole trajectory of this simulation that correspond to this CV value and all show that the molecule forms minimal contacts with the receptor. Contacts are recorded only with residues I169, P170, N171 at the tip of ECL2 and the residues M271, Y274, G275 and K276 of ECL3. In the first and second ternary simulations, there is also a third local minimum visible above the second local one at CV values of around 3.7 nm. However, diverse poses are adopted by the molecule in these frames as evidenced by the cluster analysis which resulted in nine clusters for 101 frames. No common interactions could be identified either. Generally, the molecule is situated high up in the binding pocket but lower than in the frames of the third local minimum of the binary simulation (Figure S7B). Therefore, it can form more extensive and diverse contacts with residues from all ECLs.

## Qc1_r

The first local minimum is visible at CV values of 2 nm in all three binary simulations. This local minimum is only a small dip in the FES and accordingly only 99 frames were extracted from the three simulations at this CV value. In these frames, the molecule is positioned in a vertical position, with the butoxy moiety pointing downward, as in the global minimum (Figure S7C). However, more contacts are recorded with residues from the ECLs.

The second local minimum is found at a CV value 2.6 nm. In this position, even more interactions are recorded with residues of the ECLs. Common contacts of all six simulations include $Y175^{ECL2}$ and $L272^{ECL3}$ which are recorded in almost all frames.

A third local minimum is detected at CV values of around 3.2 nm, which is visible in the binary simulations and two ternary simulations. In the frames extracted at this CV value, the molecule can adopt diverse poses, as is shown by the cluster analysis, which resulted in eight and six clusters, respectively. Generally, the molecule sits on top of the receptor in a more horizontal orientation and interacts with the three ECLs (Figure S7C).

## Qc7_s

**Ternary global minimum.** The insertion of the butoxy chain into the hydrophobic pocket was not recorded for the global minimum of the ternary complex. However, due to the difference between the local and global minima of the ternary simulations, two major groups were formed for the analysis. Group (i) consists of frames extracted from CV values around 2.2 nm (global minimum first and second simulation, local minimum third simulation) and group (ii) includes the frames corresponding to CV values of around 1.3 nm (local minima first and second simulation, global minimum third simulation). The FESs are plotted in Figure S9H.

The poses in the frames of group (i) are similar as suggested by the cluster analysis which resulted in a single cluster (Table S4). The pose is characterized by interactions with $L272^{ECL3}$ and $V284^{7.35}$ in more than 80% of the extracted frames. There are no polar interactions with the polar triad; instead, the butoxy chain is pointing towards $R205^{5.42}$. The carbonyl oxygen of the amide group is mainly pointing of the residues $D281^{7.32}$ or $E89^{ECL1}$. The 4-hydroxyphenyl ring is pointing towards TM4 and TM5 and therefore forms interactions with ECL2 residues $T177^{45.51}$ and residues situated above the polar triad like $L198^{5.35}$, in almost all frames (Figure S7D, Figure S17B). Group (ii) consists of frames extracted at CV values of around 1.3 nm. In the FESs of the binary simulation, local minima are identified at similar CV values (Figure S9H). The cluster analysis of the frames extracted from this CV value resulted in two clusters for both complexes and the average structures of the most populated clusters display a similar binding pose in the majority of frames.

Common interactions were identified in 60 % of frames are $E89^{ECL1}$, $V105^{3.32}$, $D106^{3.33}$, $L109^{3.36}$, $L198^{5.35}$, $R201^{5.38}$, $R205^{5.42}$, $T265^{6.59}$, $L268^{ECL3}$ (Figure S7E, Figure S17B).

**Local minima.** In the FESs of all three binary simulations, there is a significant local minimum found at CV values of 2.9 nm. In the frames extracted at this CV value the ligand qc7_s mostly interacts with residues from the three ECLs like $E89^{ECL1}$, $I169^{ECL2}$, $L268^{ECL3}$, $L272^{ECL3}$ and in more than 90% of frames with $L198^{5.35}$.

There are local minima visible in the FESs of all three ternary simulations at the same CV value as the global minimum of the binary complex. However, the average structures of the most populated clusters formed by the frames extracted from the CV value of around 1.65 nm can not be aligned very well. The molecule in the ternary complex does not display the insertion of the butoxy chain into the hydrophobic pocket formed by $F110^{3.37}$, $L156^{5.56}$, $T157^{4.57}$, $P159^{4.59}$, $A200^{5.37}$ and $I204^{5.41}$ (Figure S7E). Therefore, there is no hole visible in the surface of the receptor. In this pose, the molecule is turned in a way that the butoxy chain is pointing more towards $V105^{3.32}$, the 4-hydroxylphenyl group is positioned more upwards and the quinazolinone is located closer to TM6 and TM7. No direct interactions with $W254^{6.48}$ were identified.

## Qc7_r

There is a second pronounced local minimum visible in five of the six FESs of the simulation of qc7_r (Figure S9I). This minimum is found at a CV value of around 2.35 nm and the cluster analysis resulted in a single cluster for the binary and ternary complexes, respectively. The binding pose of the molecule in the average structure of the ternary complex overlaps with the residues involved in the binding of the global minimum identified for qc7_s. However, the molecule is rotated by 180°. In this way, the 4-hydroxyphenyl group is facing towards $E89^{ECL1}$ and $D281^{7.32}$, while the quinazolinone ring is facing towards TM4 and TM5. Therefore, the oxygen of the amide group interacts with ECL2's residues $T177^{45.51}$. The butoxy chain interacts with residues situated above the polar triad like $L198^{5.35}$ and $R201^{5.38}$, in more than 90% of all extracted frames. No such overlap can be found for the binary average structure, as it is positioned more towards TM1, TM2 and TM7. Consequently, residues of these helices are recorded as the main interacting residues, including $R26^{1.26}$, $G88^{2.67}$, $Y277^{7.28}$, $K278^{7.29}$ and $V284^{7.35}$ (Figure S7F).

### Detailed Metadynamics Simulation Protocol

Table S1: metadynamics (MetaD) parameters the two types of MetaD simulations conducted in this work.

| MetaD type | Unbinding | Multiple-Walkers |
| --- | --- | --- |
| Bias factor | 50 | 10 |
| Height | $5\,\mathrm{kJ\,mol^{-1}}$ | $1\,\mathrm{kJ\,mol^{-1}}$ |
| Width | 0.1 nm | 0.1 nm |
| Frequency | 1 ps | 1 ps |

The simulation protocol described here was previously published in the publications by Saleh *et al.*[6], Söldner *et al.*[7] and Calderón *et al.*[8]. A bias factor of 50 led to the unbinding of the ligand in a few ns. In the first simulation, the goal was to drive the ligand out of the binding site. The second simulation is run as a multiple-walker simulation and leads to the reconstruction of the FES.[9] In all simulations, the CV is defined as the $z$-dimension of the distance between the geometrical center of the Cα atoms of the residues $\mathrm{W254}^{6.48}$ and $\mathrm{V113}^{3.40}$ and a central nitrogen atom of the respective ligand. This distance and the center between the two protein residues is calculated for each frame based on the atomic coordinates.

The biasing of the simulation is handled by Plumed (v2.7.2)[10]. The use of this plugin for Gromacs also enabled the huge parallelization because all walkers share a single `HILLS` file. From this unbinding pathway, 32 snapshots were selected that covered the full CV between 0 and approximately 6.5 nm. These walkers were then energy minimized with Gromacs using the same routine described earlier. After minimization, the production runs were initiated with a bias potential of 10. These 32 multiple-walker MetaD simulations were simulated in parallel utilizing a full node on the Alex cluster of NHR@FAU (`https://hpc.fau.de`) with 8 GPUs and 128 cores. An average performance of $35\,\mathrm{ns\,d^{-1}}$ per walker for the binary systems and, for the ternary systems, a performance of $24\,\mathrm{ns\,d^{-1}}$ per walker was achieved. Each system was simulated three times, resulting in a total of 54 simulations. One simulation took around 700-800 GPU-h to reach convergence. Convergence can be checked by the difference in the calculated ligand's binding free energy (BFE) at different time intervals. The simulation is most likely converged if the changes in free energy are small. The error of the calculated BFEs was estimated through block analysis. These calculations were done with Plumed following the procedure described in the tutorial `https://www.plumed.org/doc-v2.7/user-doc/html/master-_i_s_d_d-2.html`. The average error for all simulations was estimated to be lower than 1 kcal/mol (Figure S2). Furthermore, a funnel-like restraint was applied to restrict the ligand's access to the solvent space. This also speeds up the convergence, because the movement of the ligand is restrained to areas that are of importance for the BFE calculations.

The BFE was calculated according to Equation 1 and Equation 2. The value is also corrected for the funnel volume (Equation 3).

$$\Delta G_{binding} = \Delta G_{meta} + C_{f/sv} \tag{1}$$

$$\Delta G_{meta} = k_B T \, log \left[ \frac{\int_{bound} exp(\frac{-F(s)}{k_B T}) \, ds}{\int_{unbound} exp(\frac{-F(s)}{k_B T}) \, ds} \right] \tag{2}$$

$$C_{f/sv} = k_B T \, ln(C^0 \pi R^2_{cyl} \int_{site} dz e^{\beta[W(z)-W(ref)]}) \tag{3}$$

Table S2: Overview of the calculation from experimental $EC_{50}/IC_{50}$ in nM values to $K_i$ to experimental BFE and the source of the experimental data.

| Ligand | Classifcation | $EC_{50}/IC_{50}$ | estimated $K_i$ | Exp. BFE[a] [kcal/mol] | Reference |
|---|---|---|---|---|---|
| W-pep. | Agonist | 0.075 | 0.0375 | -14.79 | Christophe *et al.*[1] |
| fui | Agonist | 44 | 22 | -10.86 | Bürli *et al.*[2] |
| urea | Agonist | 0.41 | 0.205 | -13.76 | Asahina *et al.*[3] |
| isox | Agonist | 10 | 5 | -11.77 | Wurtz *et al.*[4] |
| oxad | Agonist | 32 | 16 | -11.06 | Wurtz *et al.*[4] |
| qc1_rs | Agonist | 92 | 46 | -10.40 | Zhou *et al.*[5] |
| qc7_rs | Antagonist | 6653 | 3326.5 | -7.77 | Zhou *et al.*[5] |

[a] Calculated as $\Delta G_{exp.} = -RT \, ln(K_i)$ with $T$=310 K.

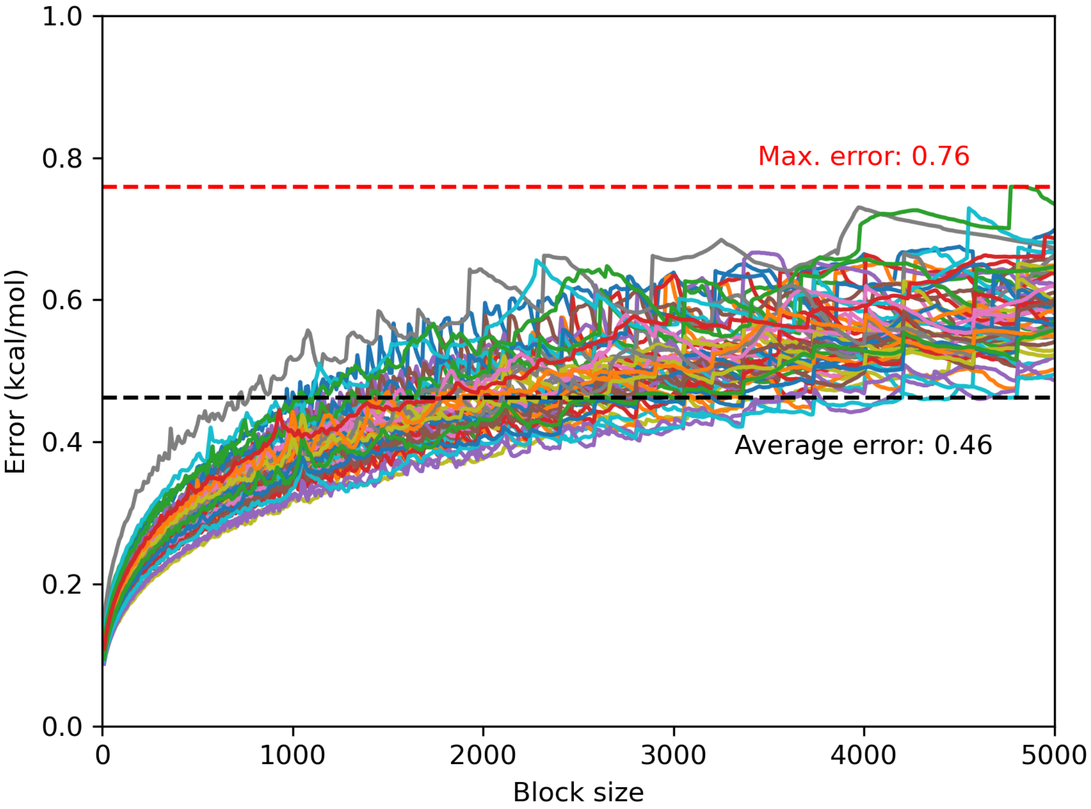


Figure S2: Average error along the FES profiles as a function of the block size obtained by block analysis after reweighting. Depicted are all 54 simulations.

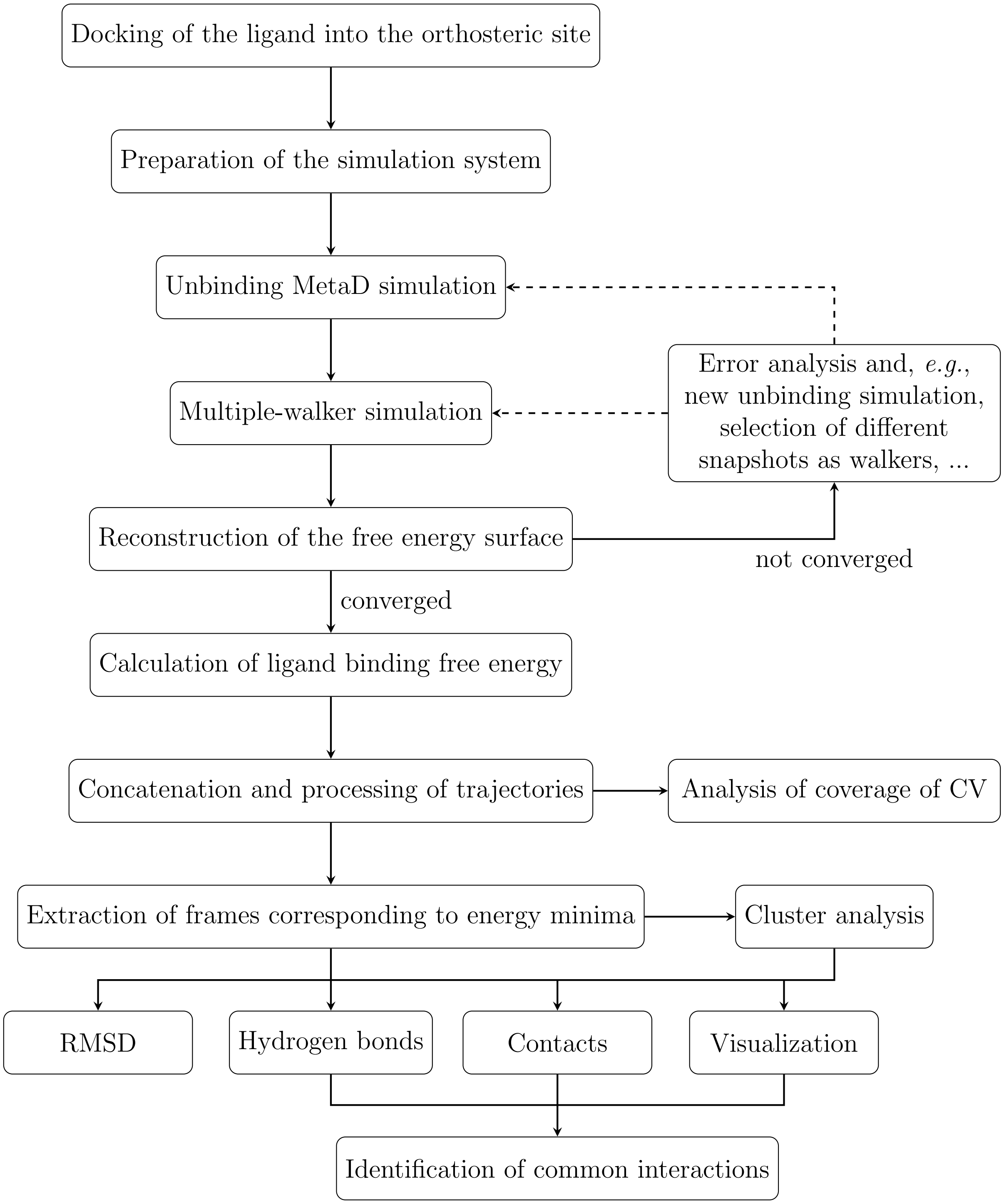


Figure S3: Flowchart depicting the main steps of the workflow described in this work.

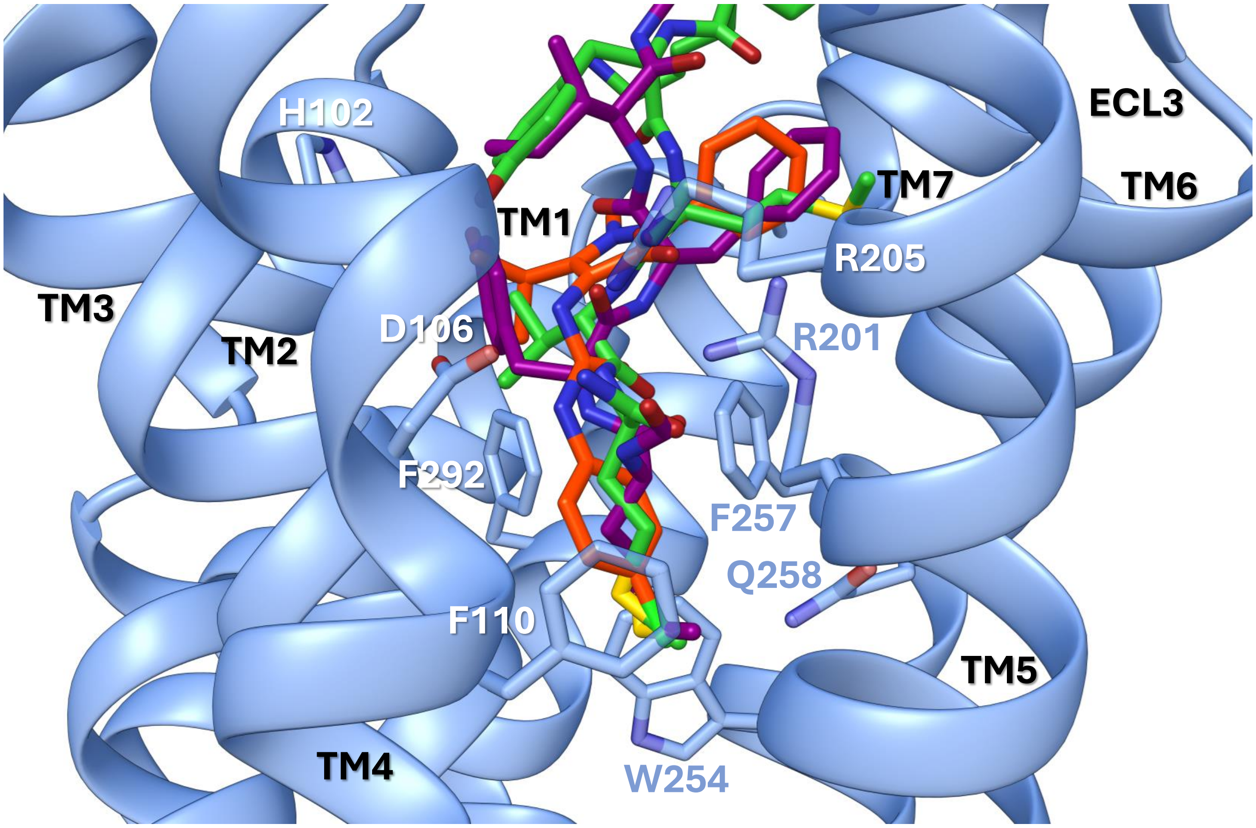



Figure S4: Structural alignment of the cryo-EM structures of fui (7T6S, orange) with the W-peptide (6OMM, purple) and the formyl peptides fMYFINILTL (7WVW, green) bound in the orthosteric pocket of FPR2 (light transparent blue). Important residues for the binding of fui are displayed as sticks.

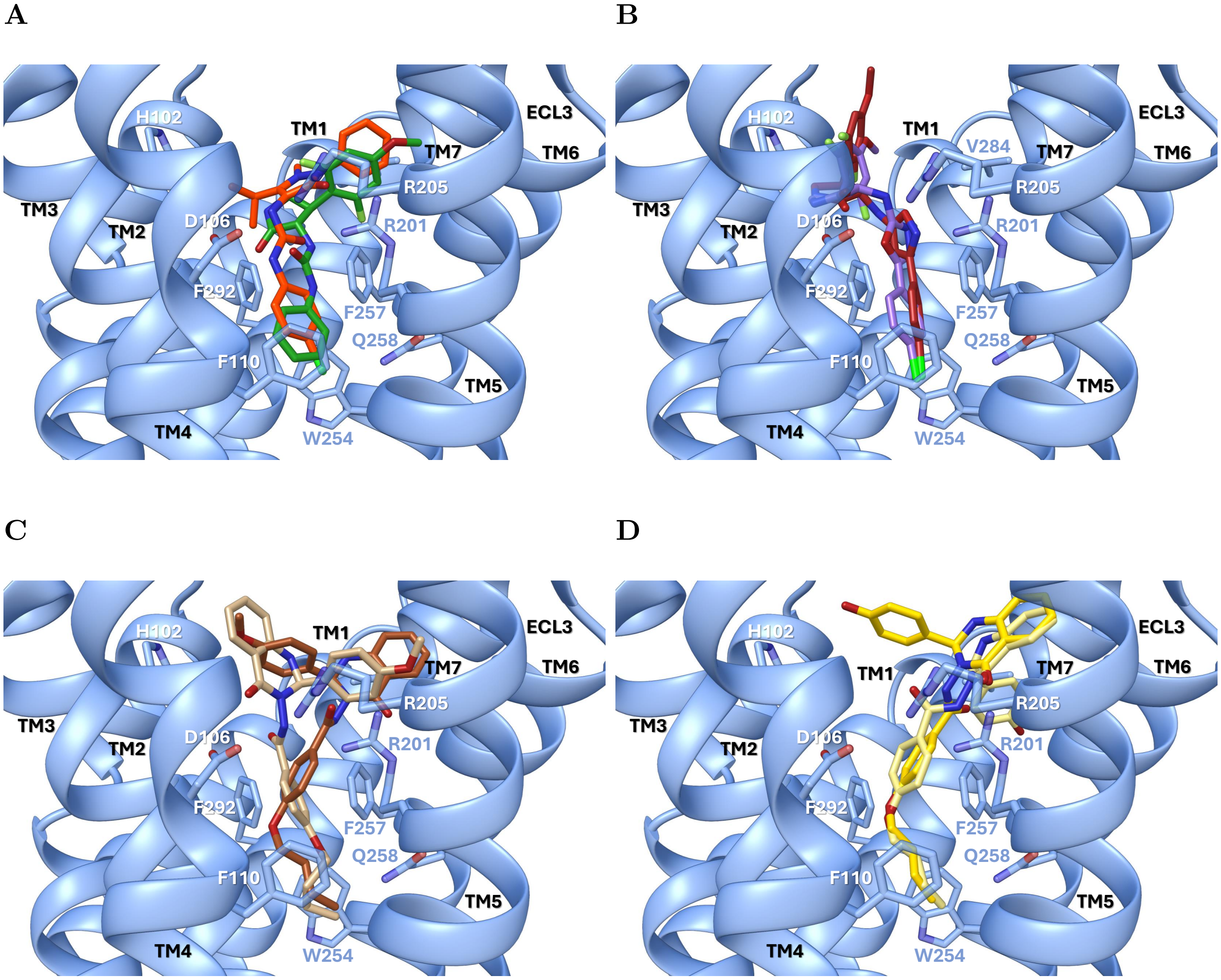


Figure S5: (Overview of the initial binding modes of the different ligands in FPR2: A) fui (7T6S, orange) and the docking pose of oxad (green), B) of oxad (purple) and isox (red), C) qc1_r (light brown) and qc1_s (brown) D) qc7_r (light yellow) and qc7_s (yellow)

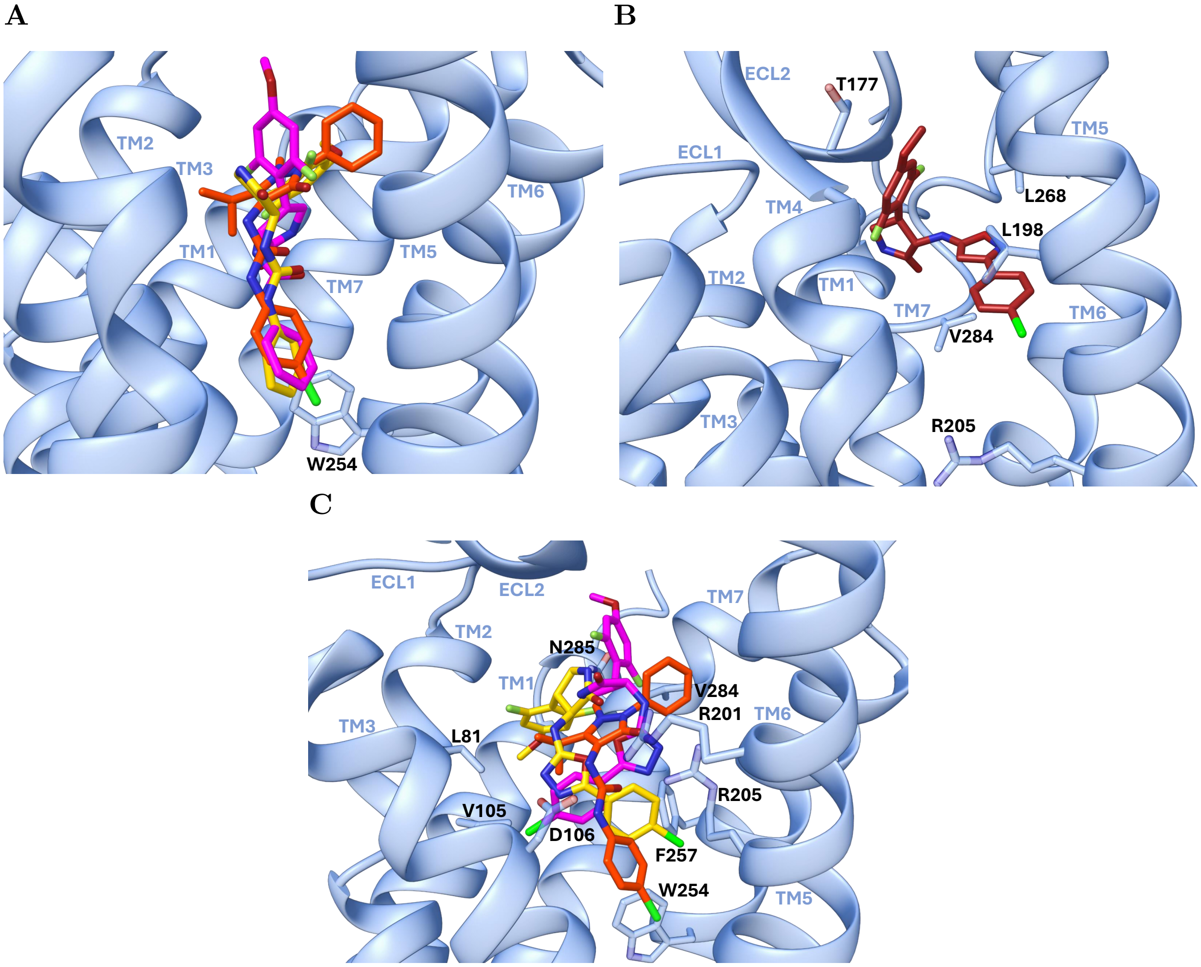


Figure S6: Illustration of different local minima of the investigated ligands. TM4 is partly omitted to enhance visibility of the pose. A) Binary (magenta) and ternary (yellow) local minima of urea compared with fui (7T6S, orange). C) Ternary local minimum of isox (red). C) Group ii) of the binary (magenta) and ternary (yellow) minima of oxad, fui (orange).

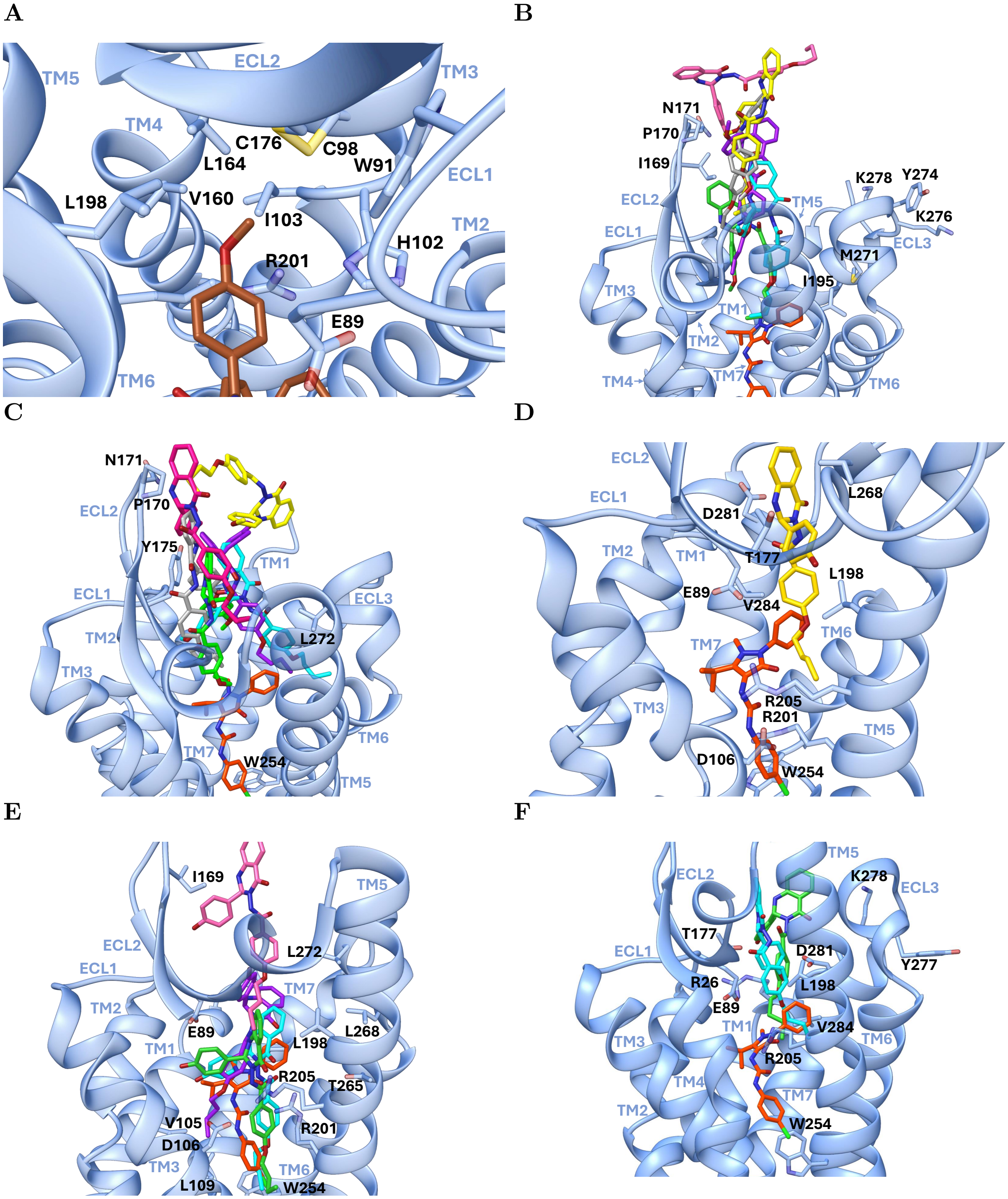


Figure S7: Further visualization of qc1 and qc7 global and local minima. In most figure the minima are compared with fui (7T6S, orange). A) Focused view of hydrophobic pocket of the qc1_s (brown) ternary global minimum. B) Local minima of qc1_s. C) Local minima of qc1_r. D) Ternary global minimum of qc7_s (yellow). E) Local minima of qc7_s. F) Local minima of qc7_r.

Table S3: Overview of all the results of all conducted experiments. The BFEs are given as kcal/mol.

| | | Binary | | | | Ternary | | | |
|---|---|---|---|---|---|---|---|---|---|
| Ligand | Exp. BFE | 1) | 2) | 3) | Average | 1) | 2) | 3) | Average |
| W-pep. | -14.79 | -16.26 | -15.26 | -14.2 | -15.24 | -16.64 | -19.3 | -13.76 | -16.57 |
| fui | -10.86 | -9.31 | -9.07 | -9.6 | -9.33 | -12.4 | -13.46 | -12.05 | -12.64 |
| urea | -13.76 | -13.38 | -11.15 | -11.66 | -12.06 | -13.7 | 14.06 | -15.01 | -14.26 |
| isox | -11.77 | -11.57 | -10.76 | -10.39 | -10.91 | -11.64 | -11.93 | -10.44 | -11.34 |
| oxad | -11.06 | -9.74 | -11.3 | -9.14 | -10.06 | -11.66 | -13.56 | -12.55 | -12.59 |
| qc1_s | -10.40 | -12.14 | -11.46 | -11.18 | -11.59 | -12.42 | -14.51 | -13.04 | -13.32 |
| qc1_r | -10.40 | -8.8 | -9.80 | -9.87 | -9.49 | -11.11 | -11.46 | -10.19 | -10.92 |
| qc7_s | -7.77 | -8.89 | -8.10 | -9.36 | -8.78 | -11.07 | -10.85 | -11.56 | -11.16 |
| qc7_r | -7.77 | -7.58 | -6.97 | -7.43 | -7.33 | -6.78 | -7.70 | -6.43 | -6.97 |

Table S4: Overview of the cluster analysis results of the extracted global minimum frames. RMSD is measured as the deviation of the ligand heavy atoms from the docking pose when aligned on these atoms and the receptor Cα atoms in Å. Size means the number of frames in the most populated cluster.

| | Binary | | | | Ternary | | | |
|---|---|---|---|---|---|---|---|---|
| Ligand | RMSD | tot. frames | clusters | size | RMSD | tot. frames | clusters | size |
| W-pep. | 2.3 | 574 | 4 | 474 | 2.7 | 786 | 2 | 781 |
| fui | 1.9 | 591 | 4 | 573 | 2.1 | 400 | 2 | 398 |
| urea | 6.2 | 579 | 4 | 503 | 7.4 | 572 | 3 | 534 |
| isox | 8.3 | 413 | 12 | 261 | 4.4 | 400 | 3 | 377 |
| oxad | 5.6 | 492 | 14 | 287 | 4.5 | 634 | 4 | 622 |
| qc1_s | 3.7 | 512 | 7 | 385 | 3.5 | 566 | 1 | 566 |
| qc1_r | 4.5 | 291 | 3 | 270 | 4.1 | 505 | 3 | 466 |
| qc7_s | 4.6 | 433 | 1 | 433 | 7.2 | 467 | 3 | 307 |
| qc7_r | 4.9 | 246 | 4 | 216 | 4.3 | 453 | 3 | 449 |

Table S5: Overview of the software used in this work

| Name | Version | Purpose |
|---|---|---|
| GOLD[11] | 2020.0 | Docking |
| Gromacs[12,13] | 2020.6 | Molecular dynamics simulation (MD simulation) |
| Plumed[10] | 2.7.2 | Plug-in for Gromacs to enable MetaD |
| MOE[14] | 2019.0102 | Visualization & system preparation |
| UCSF Chimera[15] | 1.16 | Visualization, analysis & image creation |
| VMD[16] | 1.9.3 | Visualization |
| AlloDy[17] | 1.0.0 | Contact analysis |
| Python | 3.9.7 | Analysis & plotting |

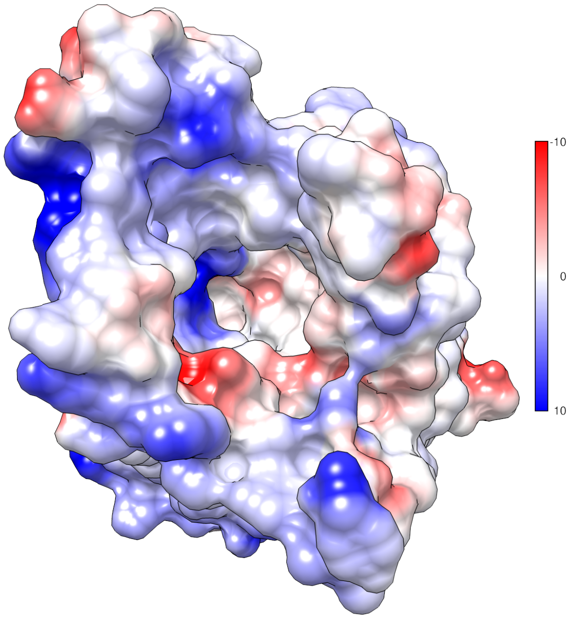


Figure S8: View of the extracellular surface of FPR2; PDB 7WVW used as model. A black arrow indicates the position of the deep hydrophobic pocket.

**A**

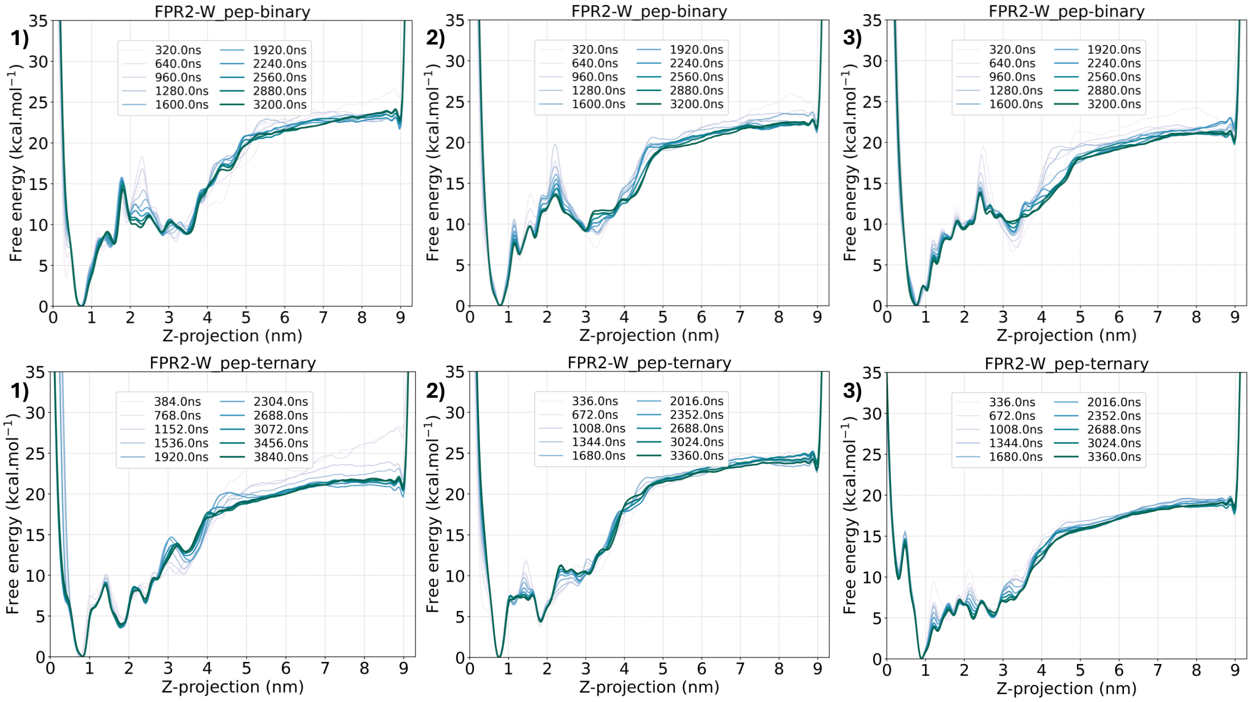


| | | | Binary | | | Ternary | | |
|---|---|---|---|---|---|---|---|---|
| Ligand | Docking | Minimum | 1) | 2) | 3) | 1) | 2) | 3) |
| W-pep. | 0.73 | global | 0.74 | 0.80 | 0.75 | 0.84 | 0.77 | 0.68 |

**B**

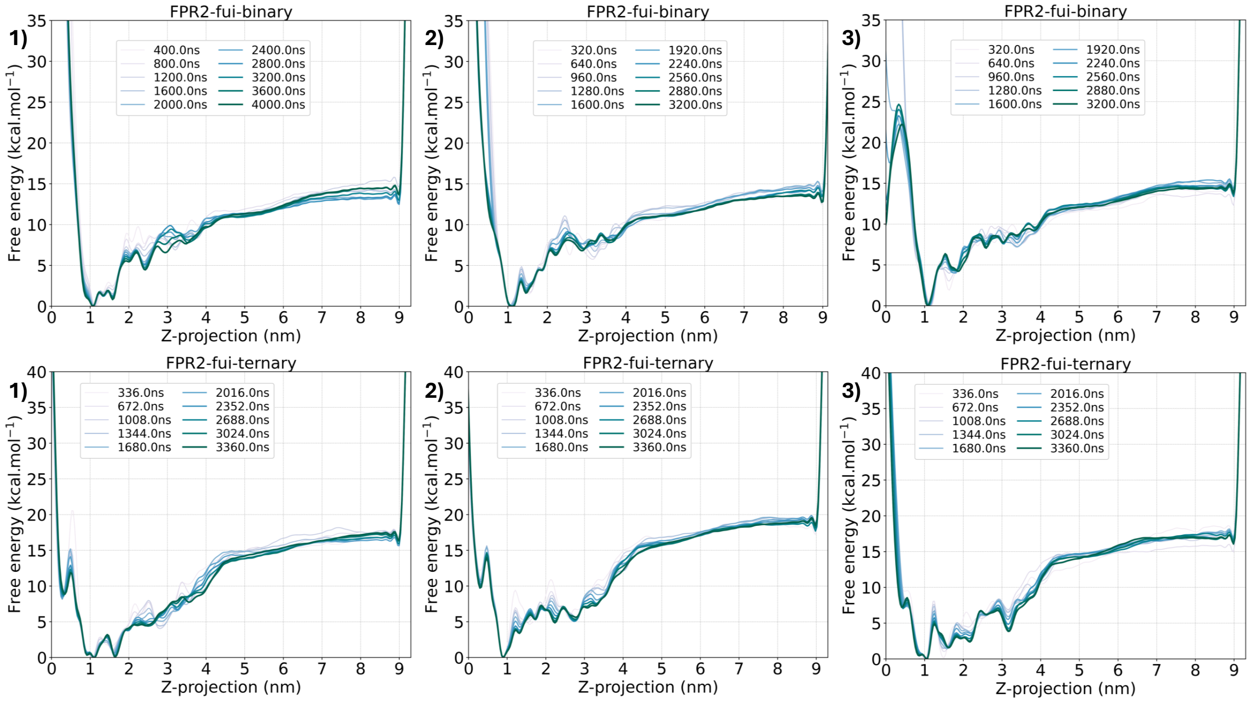


| | | | Binary | | | Ternary | | |
|---|---|---|---|---|---|---|---|---|
| Ligand | Docking | Minimum | 1) | 2) | 3) | 1) | 2) | 3) |
| fui | 1.10 | global | 1.08 | 1.10 | 1.07 | 1.09 | 0.89 | 1.04 |

**C**

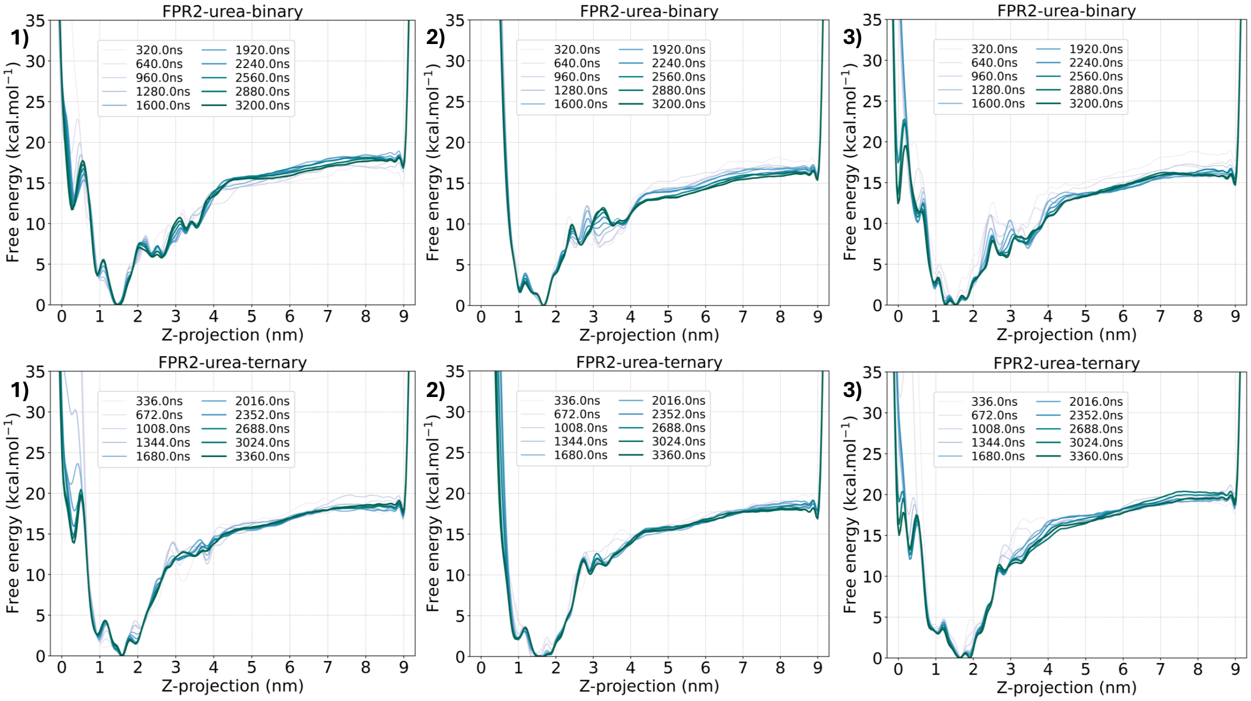


| | | | Binary | | | Ternary | | |
|---|---|---|---|---|---|---|---|---|
| Ligand | Docking | Minimum | 1) | 2) | 3) | 1) | 2) | 3) |
| urea | 0.97 | global | 1.50 | 1.69 | 1.26 | 1.60 | 1.51 | 1.92 |
| | | 1. local | 0.93 | 1.06 | 0.95 | 0.93 | 0.94 | 1.08 |

**D**

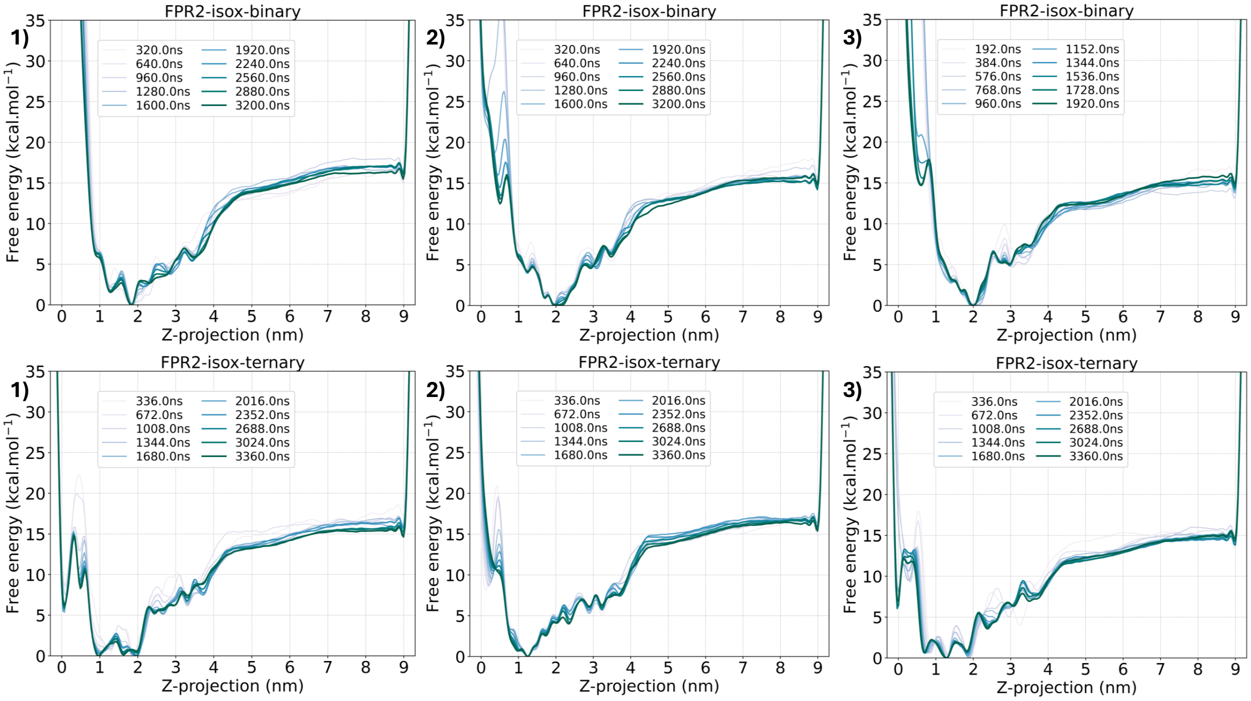


| | | | Binary | | | Ternary | | |
|---|---|---|---|---|---|---|---|---|
| Ligand | Docking | Minimum | 1) | 2) | 3) | 1) | 2) | 3) |
| isox | 1.12 | global | 1.85 | 2.13 | 2.00 | 0.95 | 1.24 | 1.27 |
| | | 1. local | 1.27 | - | - | 1.6 | - | 1.84 |
| | | 2. local | - | - | - | 1.97 | - | 0.71 |

**E**

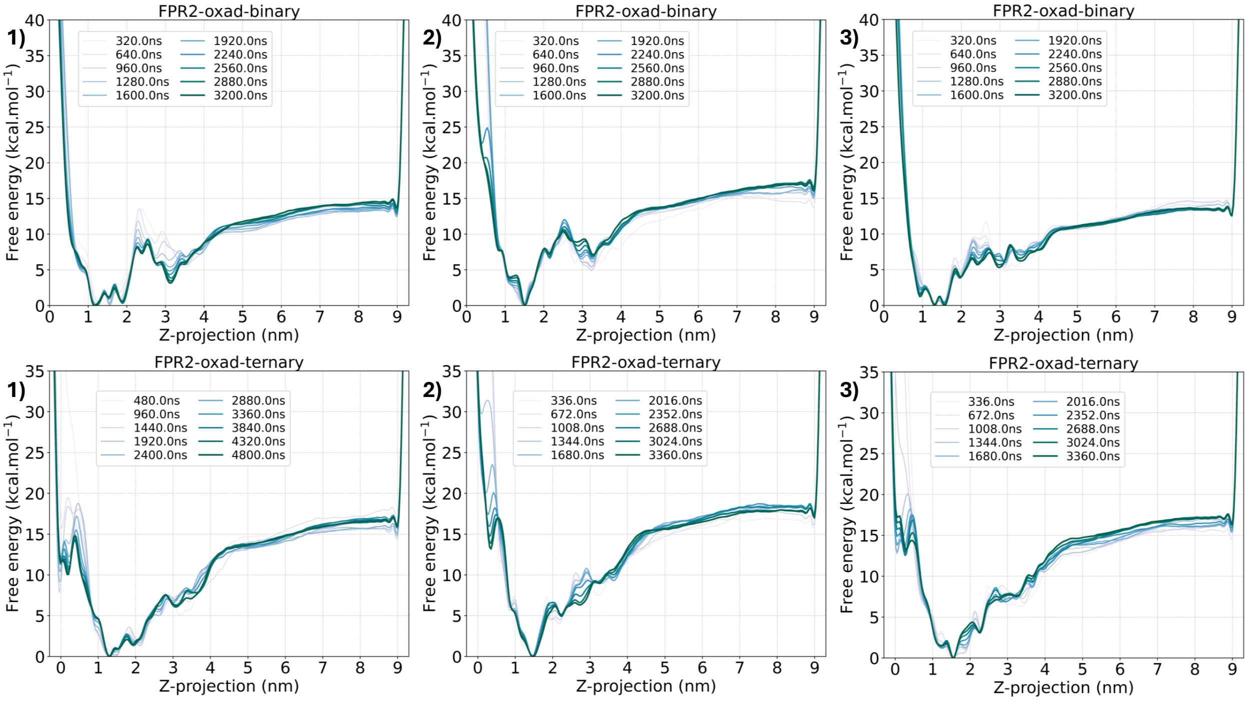


| | | | Binary | | | Ternary | | |
|---|---|---|---|---|---|---|---|---|
| Ligand | Docking | Minimum | 1) | 2) | 3) | 1) | 2) | 3) |
| oxad | 1.18 | global | 1.17 | 1.52 | 1.56 | 1.30 | 1.48 | 1.56 |
| | | group (i) | 1.52 | 1.52 | 1.56 | 1.55 | 1.48 | 1.56 |
| | | group (ii) | 1.17 | 1.13 | 1.31 | 1.30 | - | 1.25 |

**F**

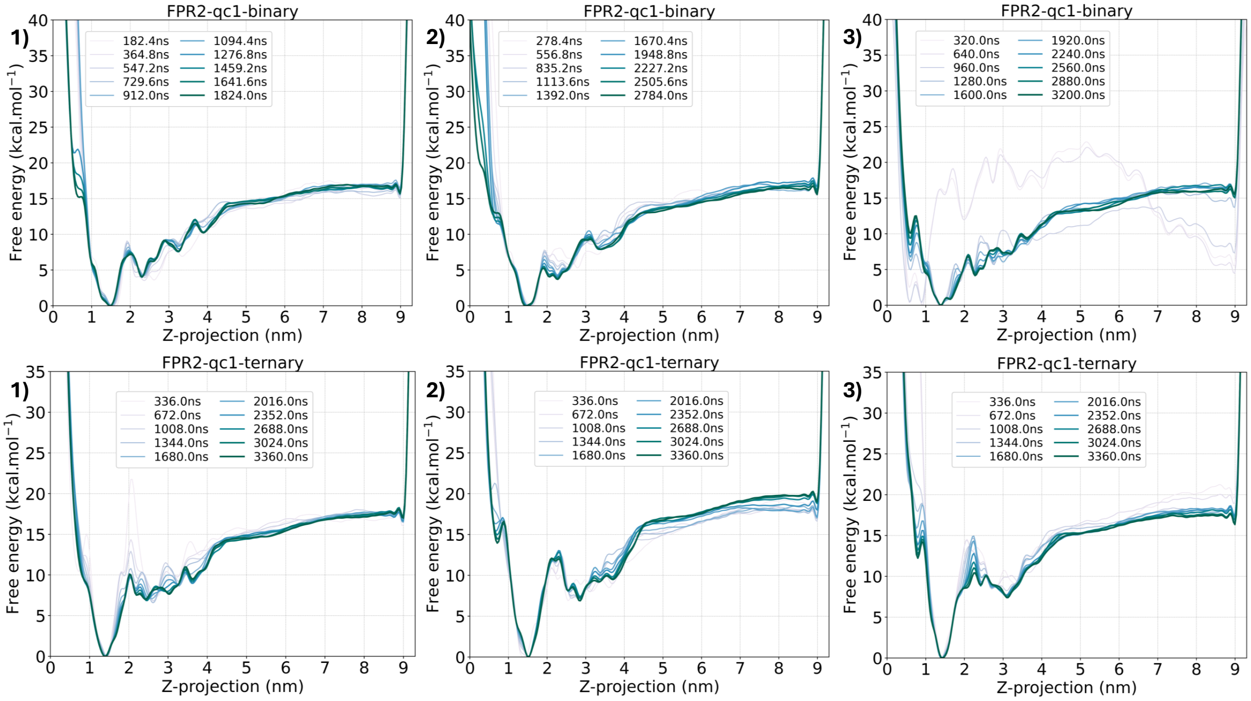



| | | | Binary | | | Ternary | | |
|---|---|---|---|---|---|---|---|---|
| Ligand | Docking | Minimum | 1) | 2) | 3) | 1) | 2) | 3) |
| qc1_s | 1.20 | global | 1.49 | 1.43 | 1.39 | 1.38 | 1.52 | 1.43 |
| | | 1. local | 2.30 | 2.28 | 2.27 | 2.44 | 2.85 | 2.42 |
| | | 2. local | 3.26 | 3.41 | 3.19 | 3.04 | 3.35 | 3.09 |
| | | 3. local | 3.89 | - | - | 3.64 | 3.7 | - |

**G**

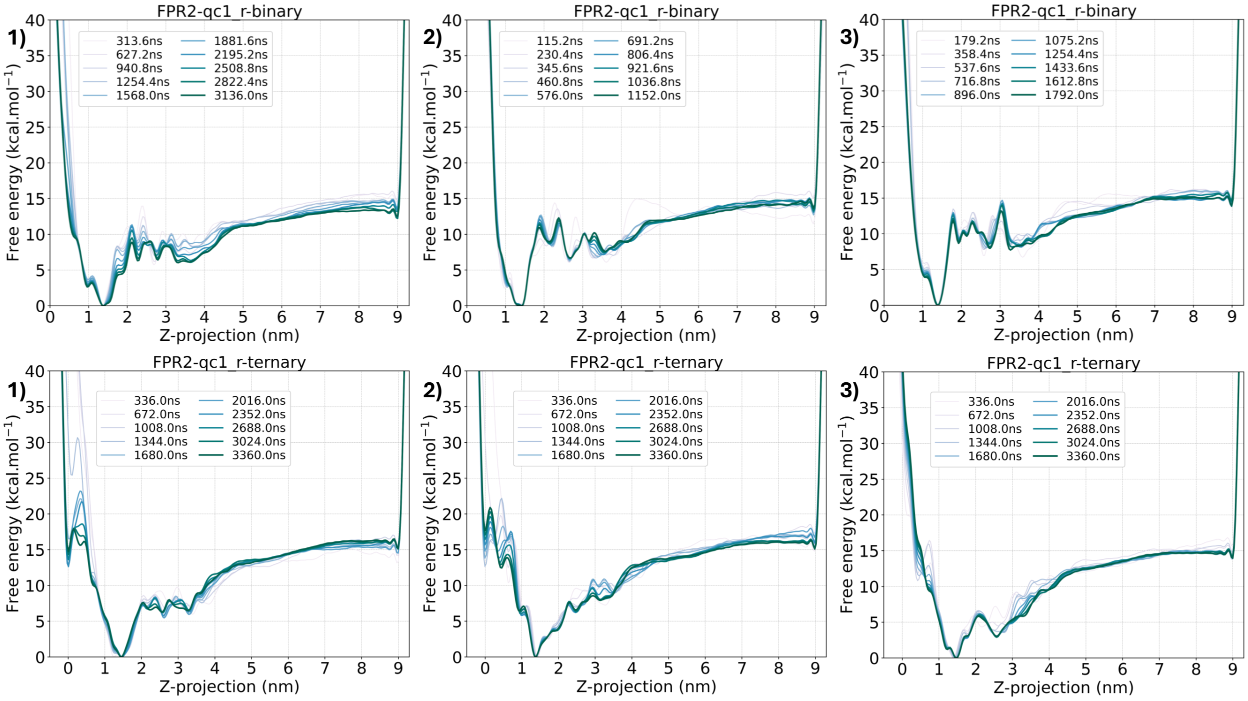


| | | | Binary | | | Ternary | | |
|---|---|---|---|---|---|---|---|---|
| Ligand | Docking | Minimum | 1) | 2) | 3) | 1) | 2) | 3) |
| qc1_r | 1.14 | global | 1.38 | 1.43 | 1.40 | 1.45 | 1.37 | 1.48 |
| | | 1. local | 2.26 | 2.13 | 1.93 | 2.23 | - | - |
| | | 2. local | 2.79 | 2.67 | 2.74 | 2.54 | 2.46 | 2.57 |
| | | 3. local | 3.32 | 3.17 | 3.27 | 3.25 | 3.13 | - |

**H**

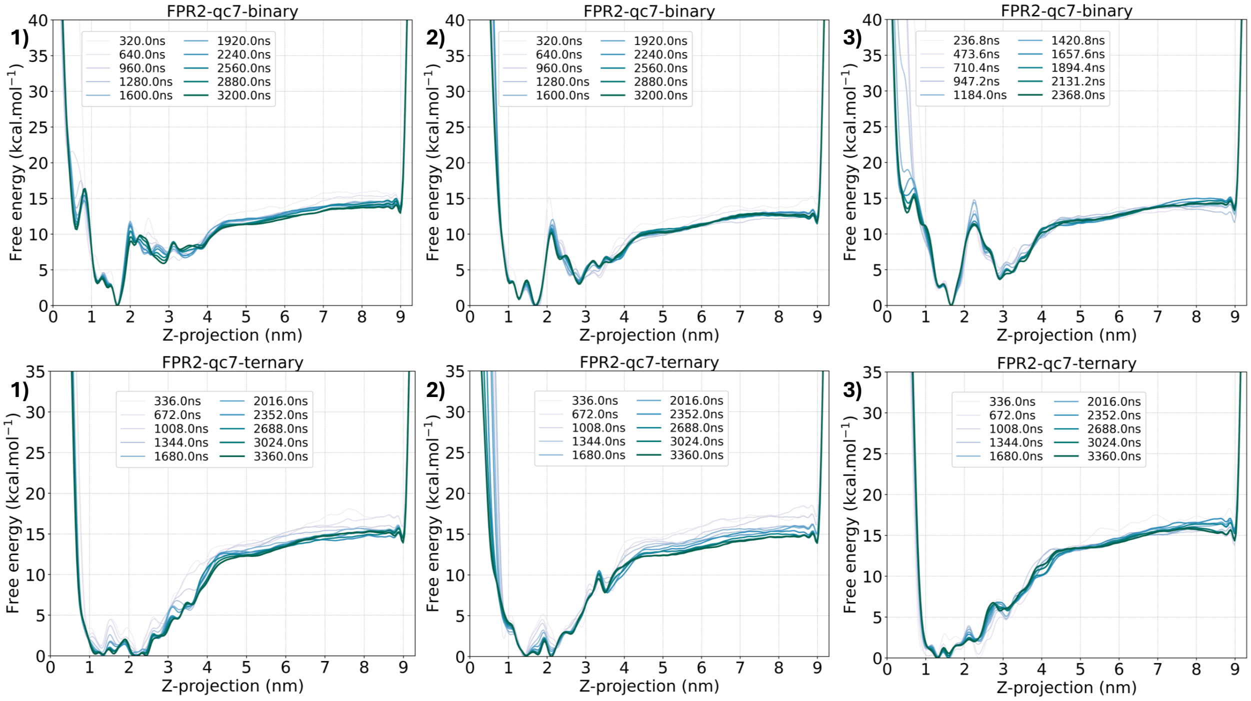


| | | | Binary | | | Ternary | | |
|---|---|---|---|---|---|---|---|---|
| Ligand | Docking | Minimum | 1) | 2) | 3) | 1) | 2) | 3) |
| qc7_s | 1.30 | global | 1.68 | 1.73 | 1.64 | 2.19 | 2.11 | 1.29 |
| | | 1. local | 2.88 | 2.82 | 2.91 | - | - | - |
| | | 2. local | - | - | - | 1.63 | 1.77 | 1.60 |
| | | group (i) | - | - | - | 2.19 | 2.11 | 2.24 |
| | | group (ii) | 1.43 | 1.27 | 1.36 | 1.34 | 1.45 | 1.29 |

**I**

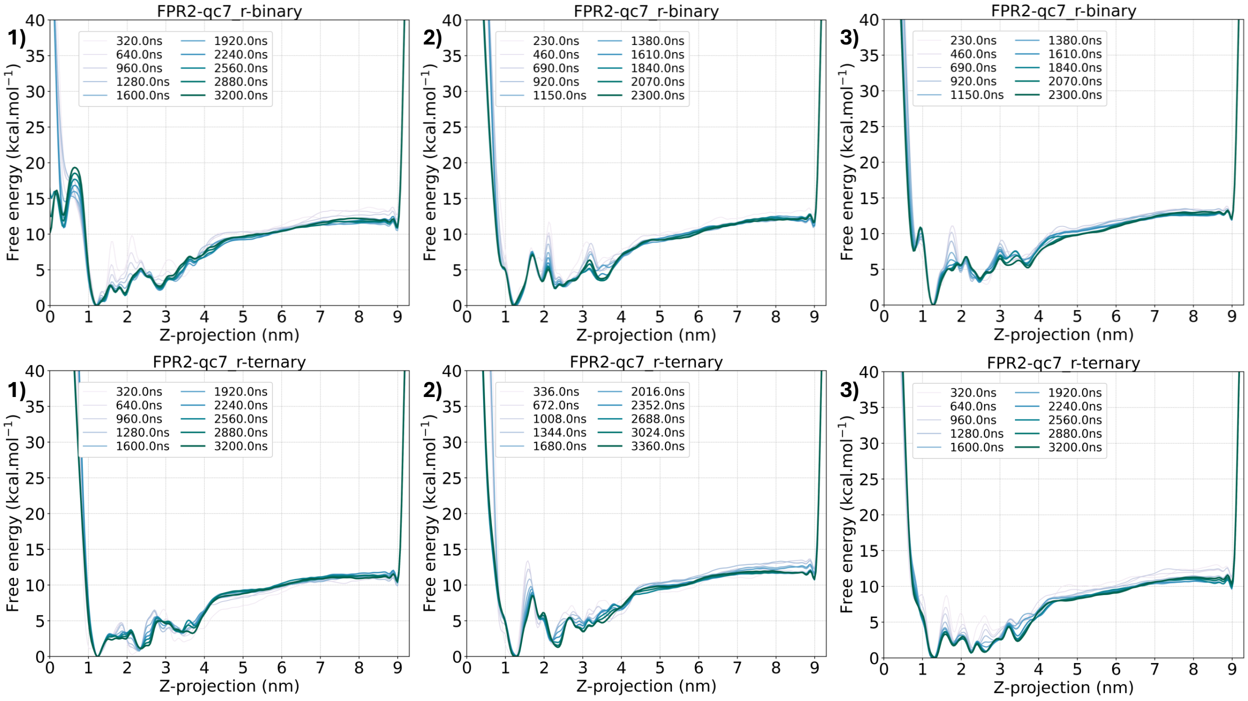


| | | | Binary | | | Ternary | | |
|---|---|---|---|---|---|---|---|---|
| Ligand | Docking | Minimum | 1) | 2) | 3) | 1) | 2) | 3) |
| qc7_r | 1.23 | global | 1.20 | 1.21 | 1.29 | 1.25 | 1.27 | 1.34 |
| | | 1. local | - | 2.30 | 2.49 | 2.34 | 2.36 | 2.25 |
| | | 2. local | - | 3.47 | 3.73 | 3.44 | 3.02 | 3.45 |

Figure S9: Reconstructed FESs of all nine investigated ligands (A-I). The table below each FES displays the CV values in nm of the respective global and local minima. The minima of oxad and qc7_s were grouped further.

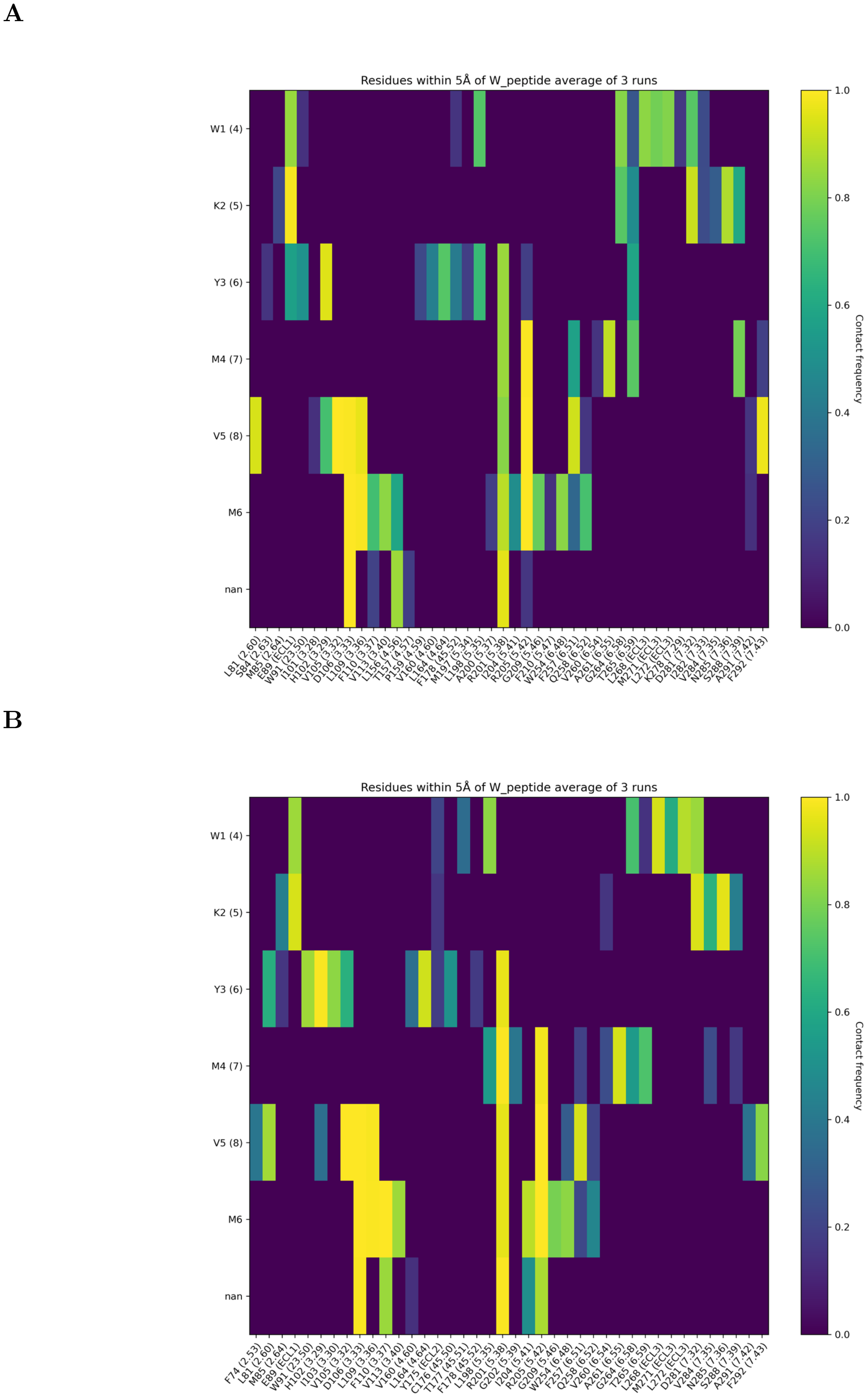


Figure S10: Contact plots of the binary (A) and ternary (B) W-peptide simluations.

**A**

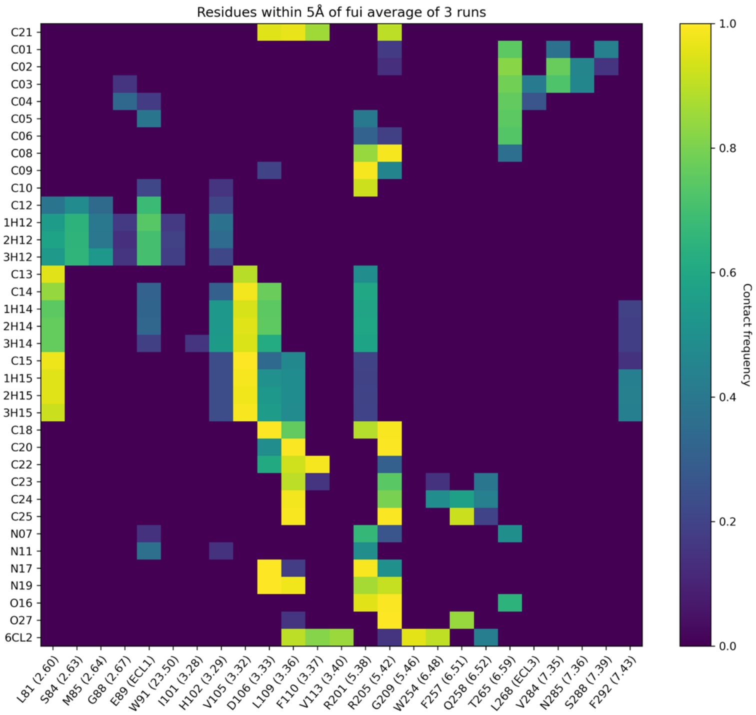


**B**

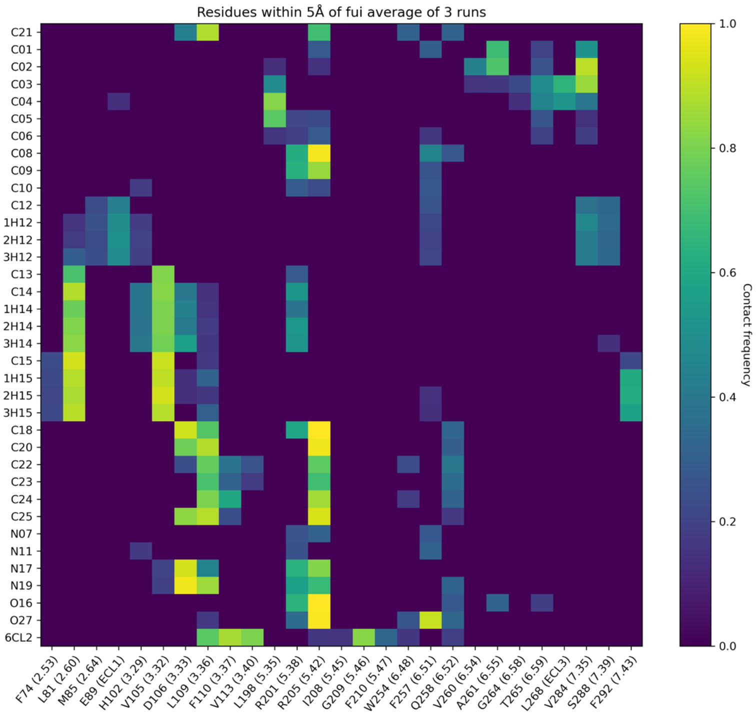


Figure S11: Contact plots of the binary (A) and ternary (B) fui simluations.

**A**

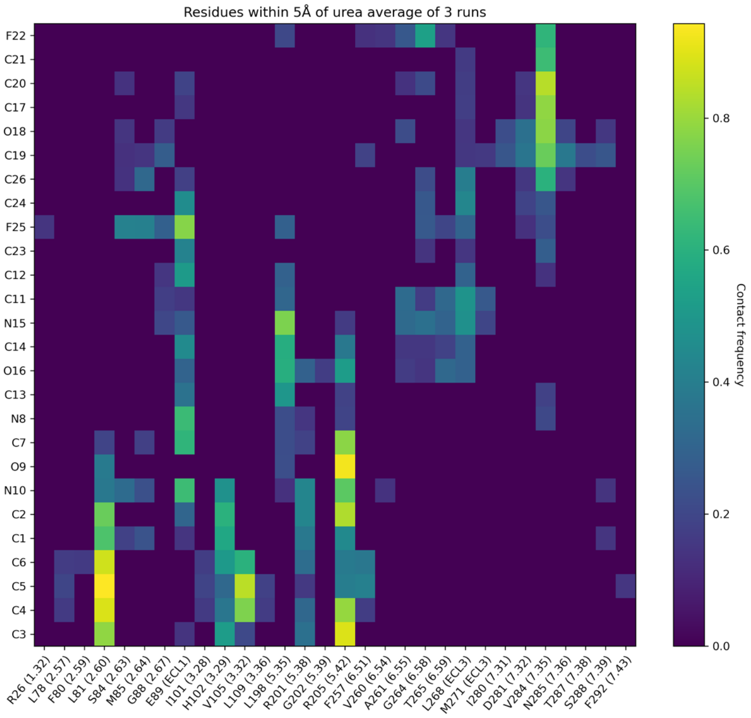


**B**

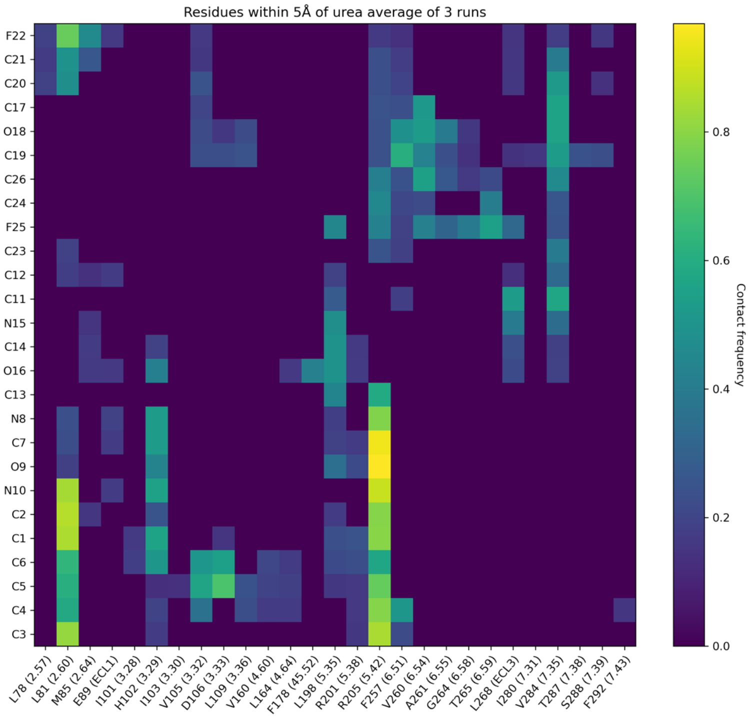


Figure S12: Contact plots of the binary (A) and ternary (B) urea simluations.

**A**

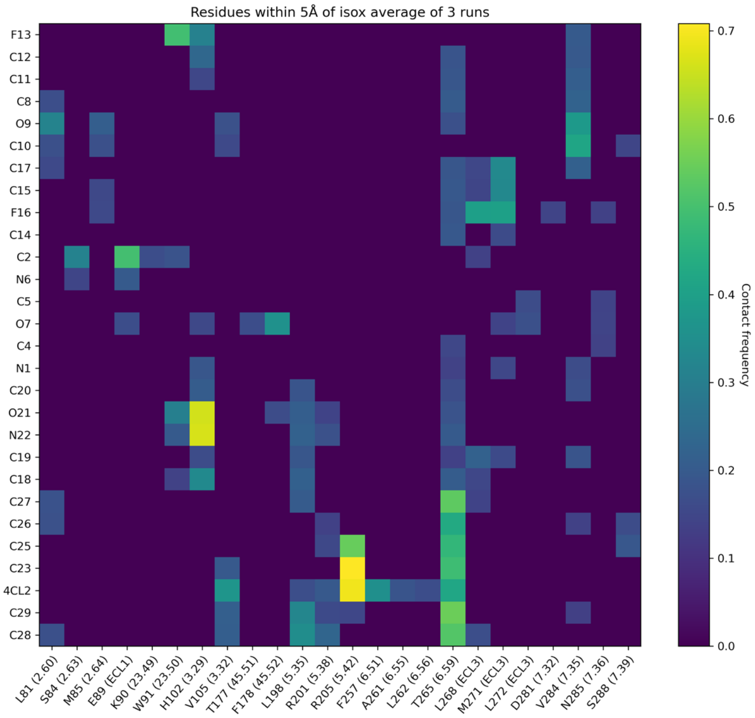


**B**

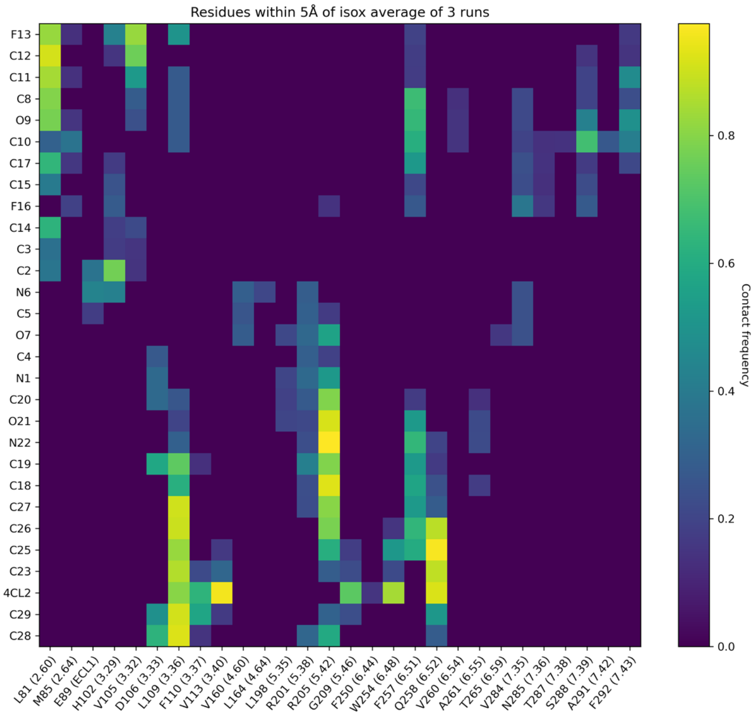


Figure S13: Contact plots of the binary (A) and ternary (B) isox simluations.

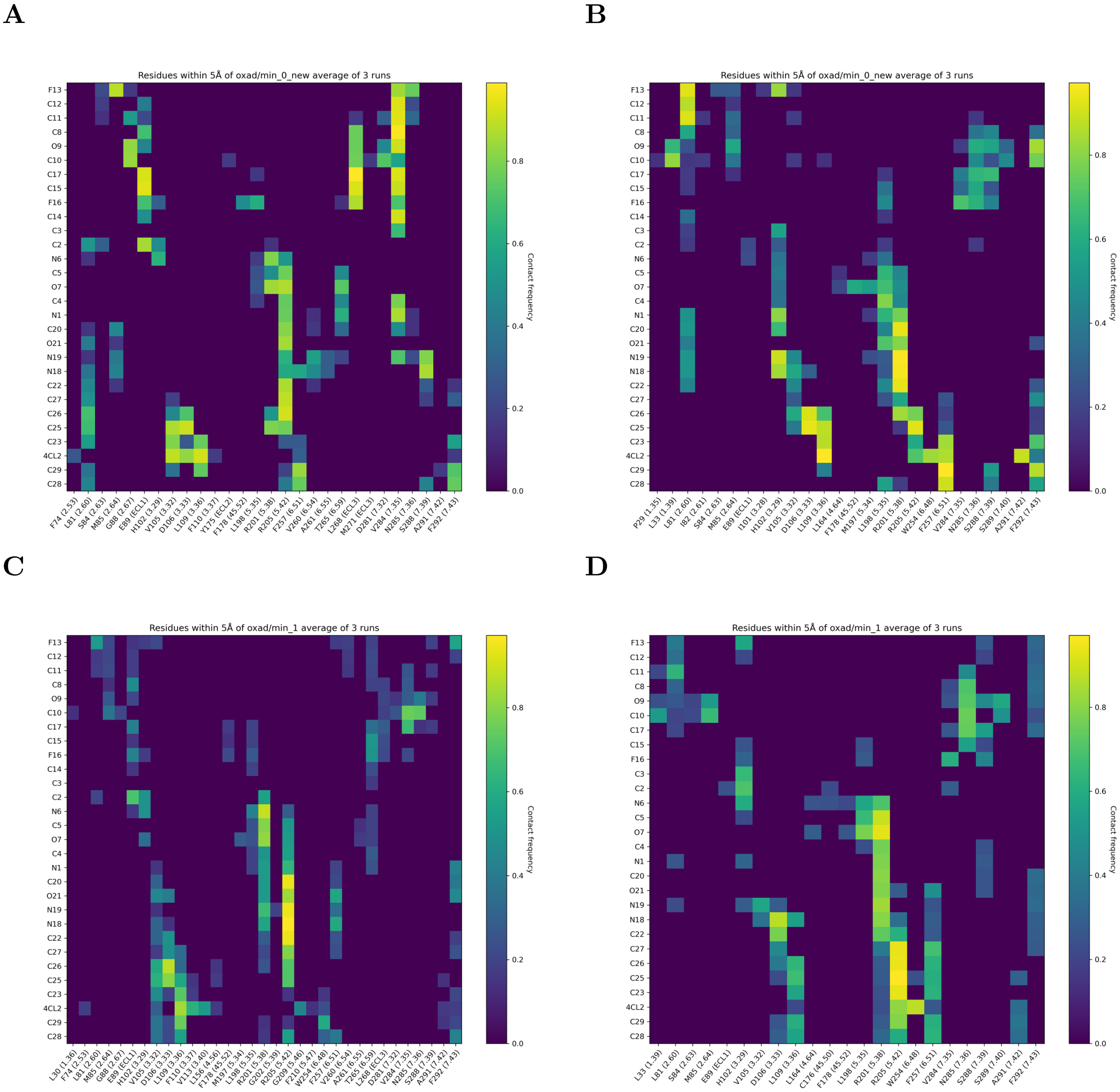


Figure S14: Contact plots of the group (i) binary (A) and ternary (B) and group (ii) binary (C) and ternary (D) oxad simluations.

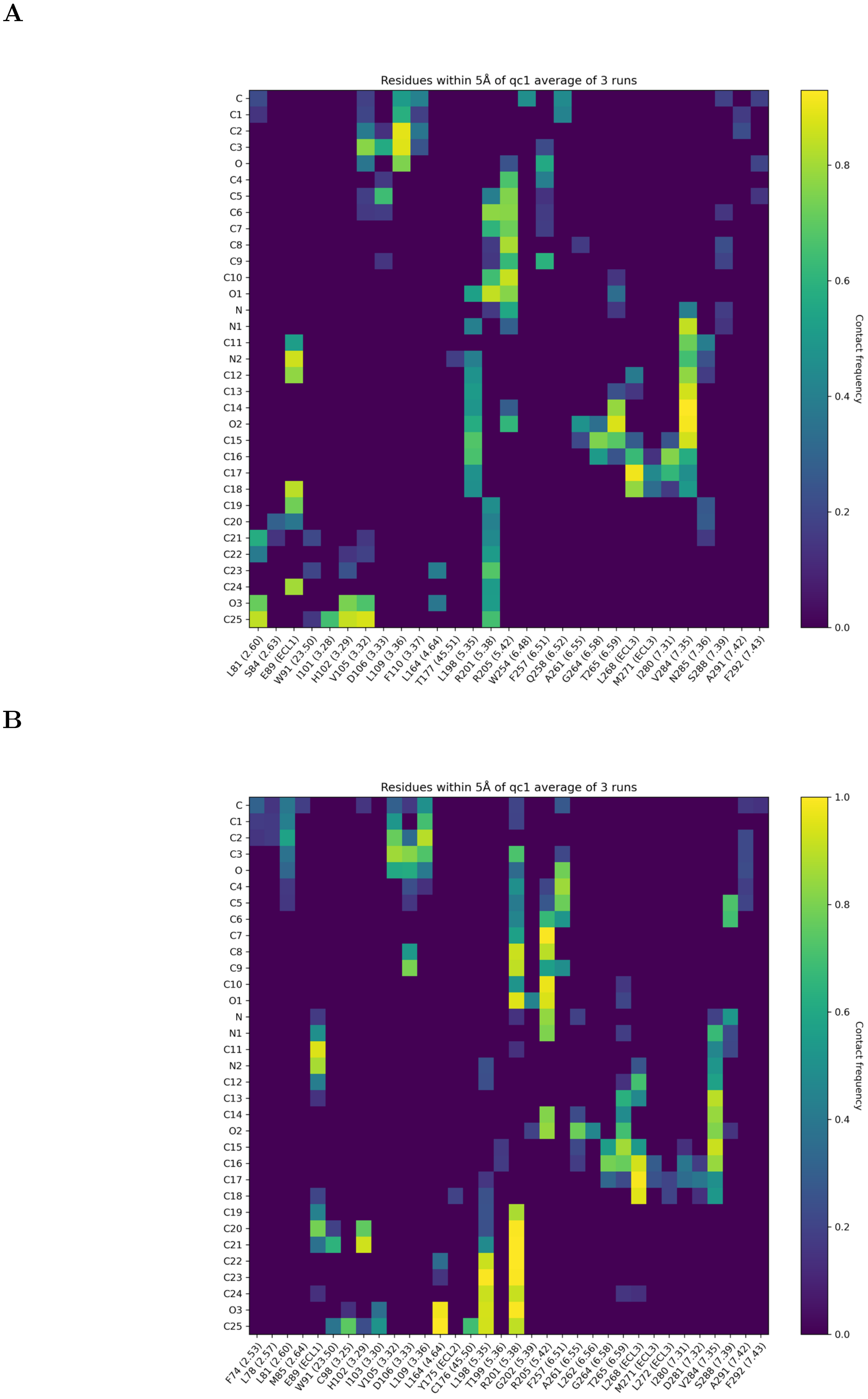


Figure S15: Contact plots of the binary (A) and ternary (B) qc1_s simluations.

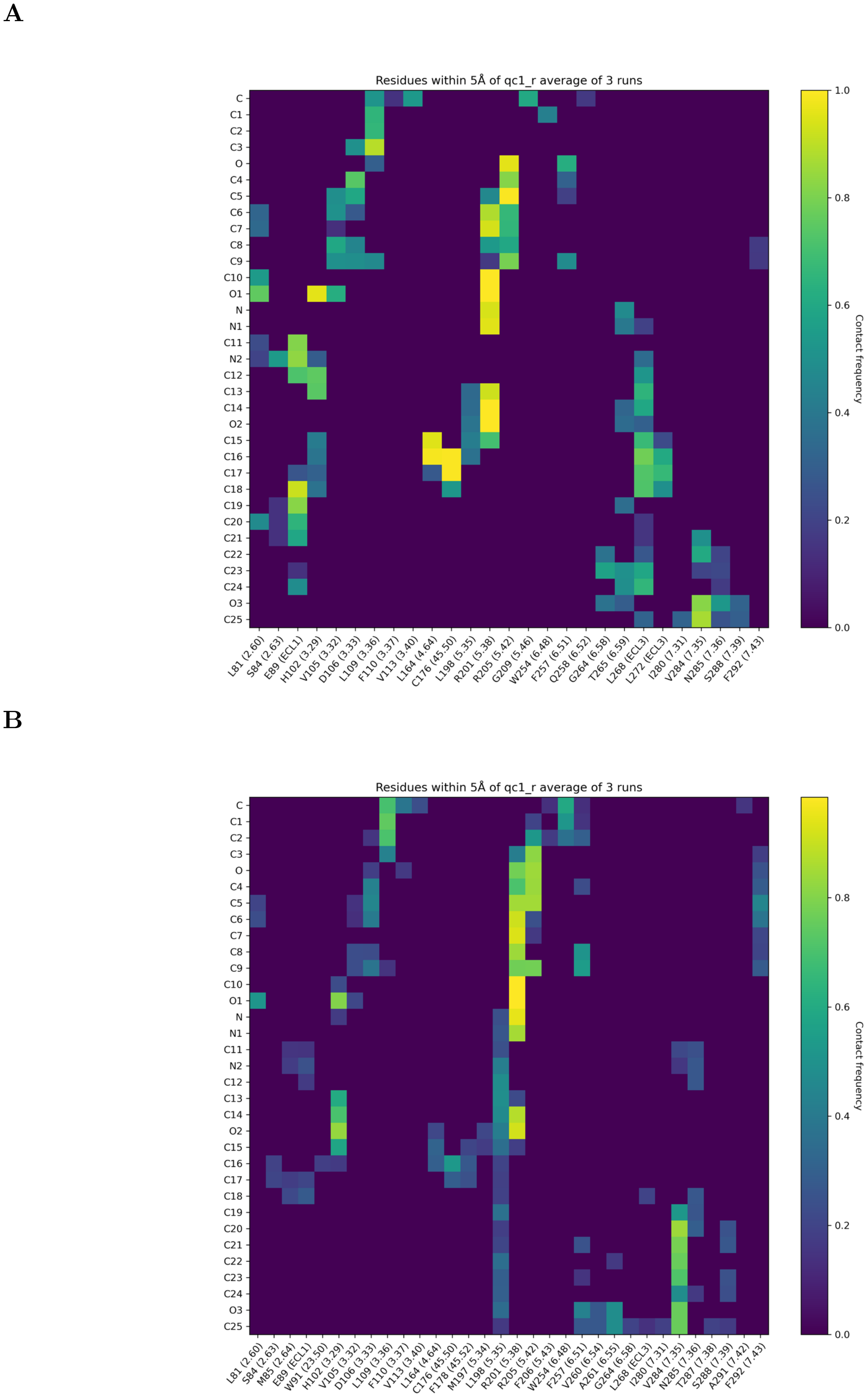


Figure S16: Contact plots of the binary (A) and ternary (B) qc1_r simluations.

**A**

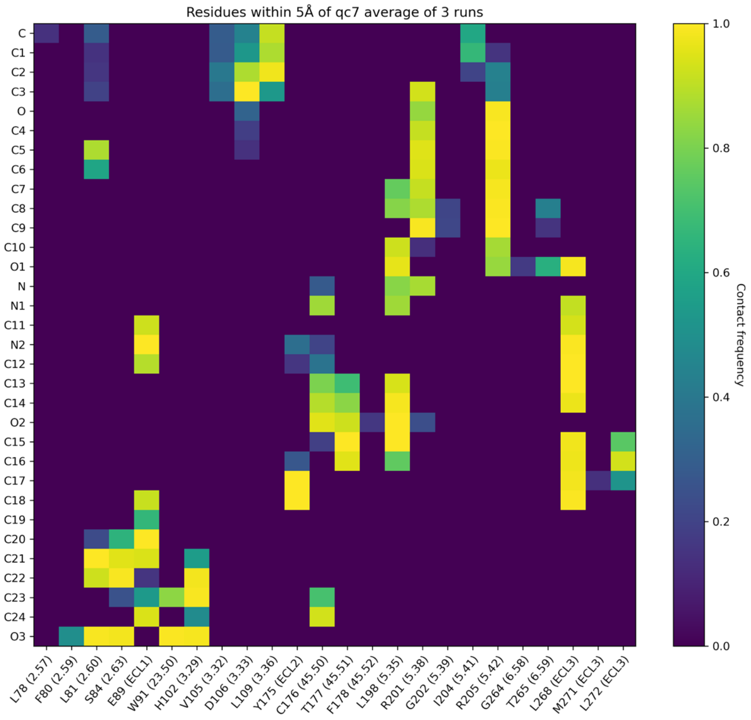



**B**

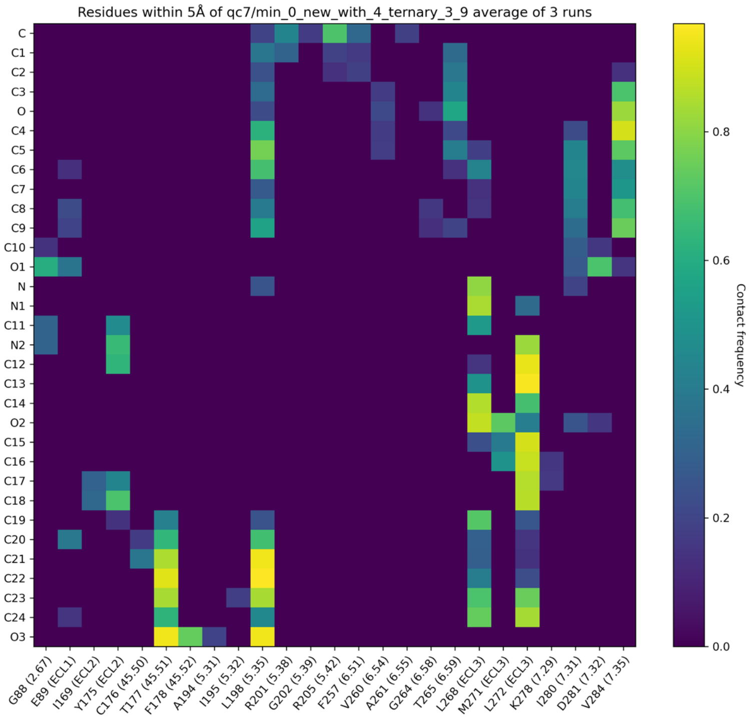



Figure S17: Contact plots of the binary (A) and ternary (B) qc7_s simluations.

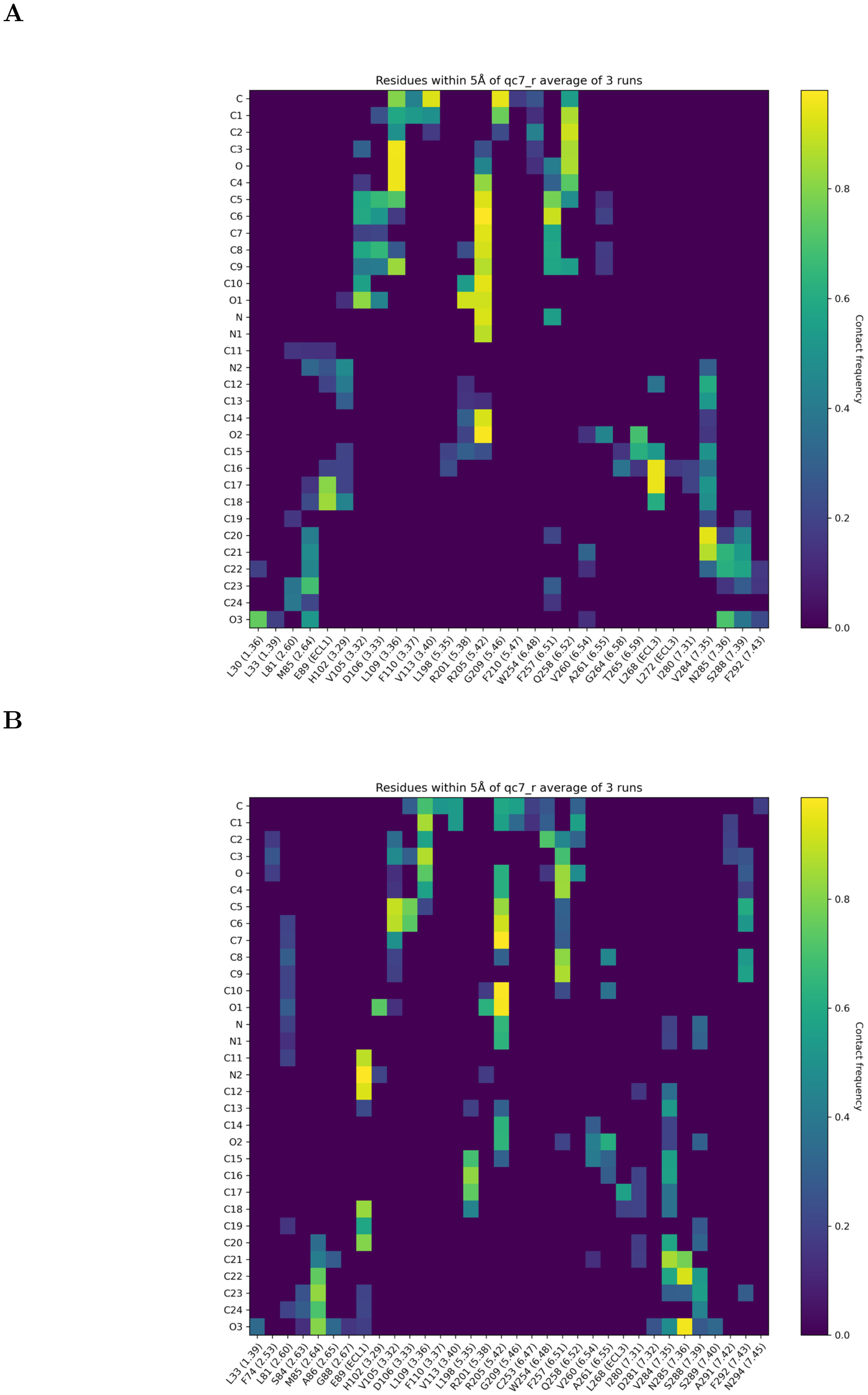


Figure S18: Contact plots of the binary (A) and ternary (B) qc7_r simluations.

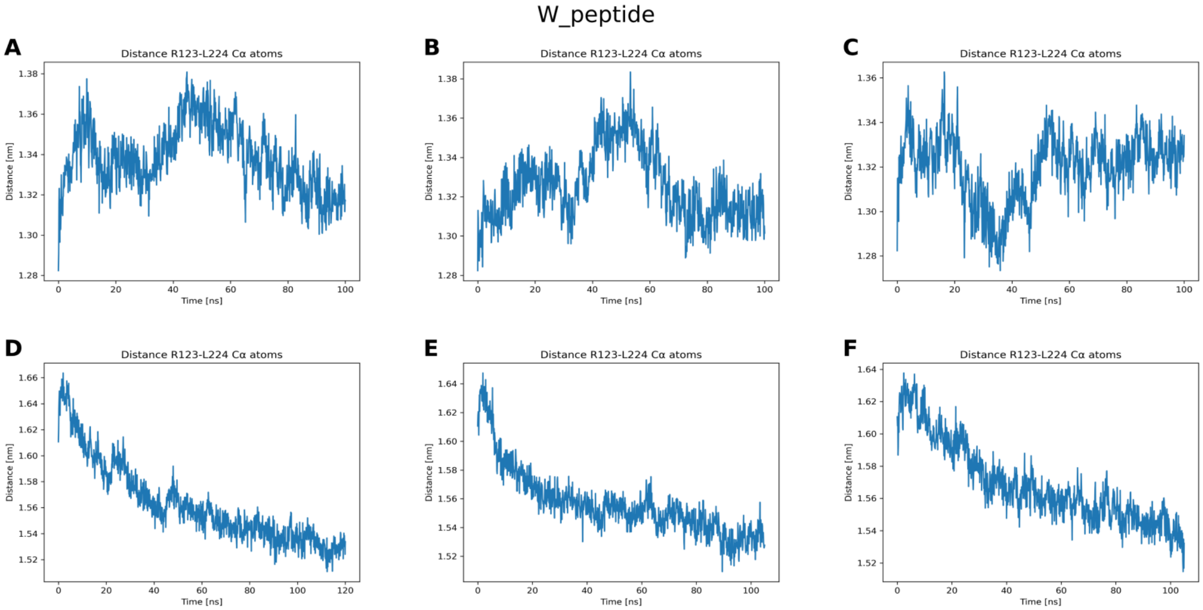


Figure S19: Distances between $R123^{3.50}$ and $L240^{6.34}$ as measure of receptor activation for the binary (A-C) and ternary (D-F) simulations of the W-peptide.

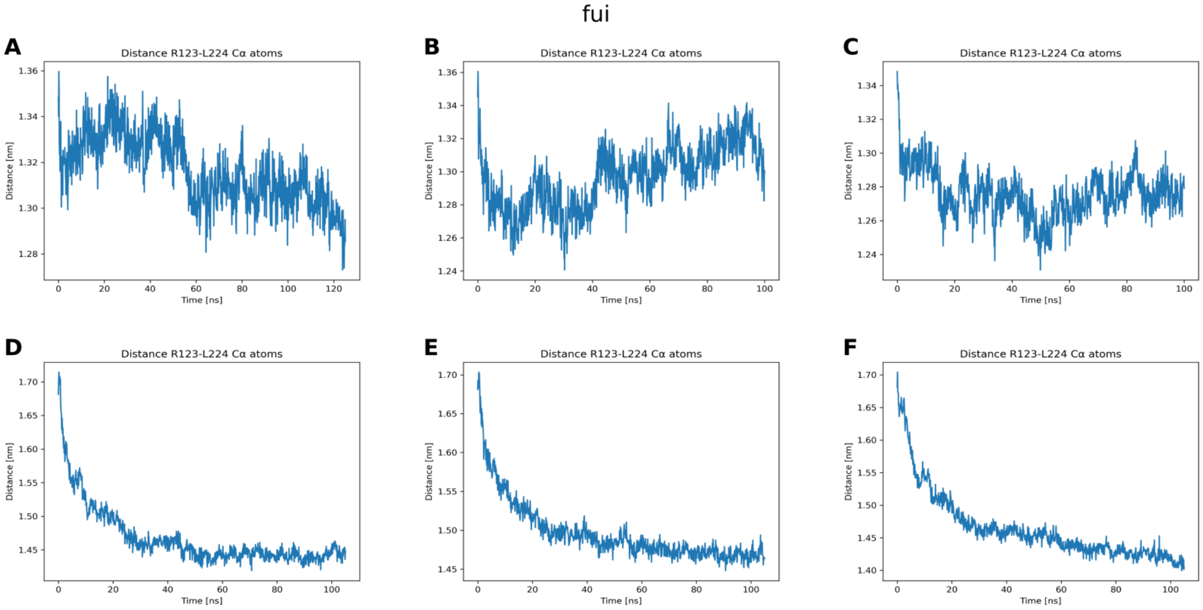


Figure S20: Distances between $R123^{3.50}$ and $L240^{6.34}$ as measure of receptor activation for the binary (A-C) and ternary (D-F) simulations of fui.

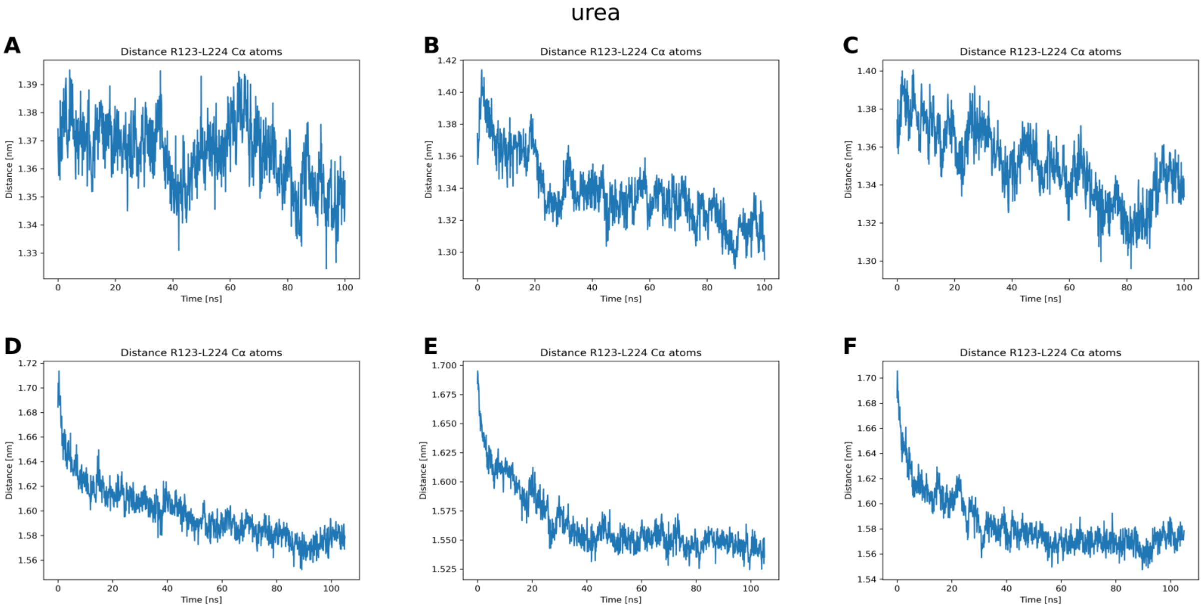


Figure S21: Distances between $R123^{3.50}$ and $L240^{6.34}$ as measure of receptor activation for the binary (A-C) and ternary (D-F) simulations of urea.

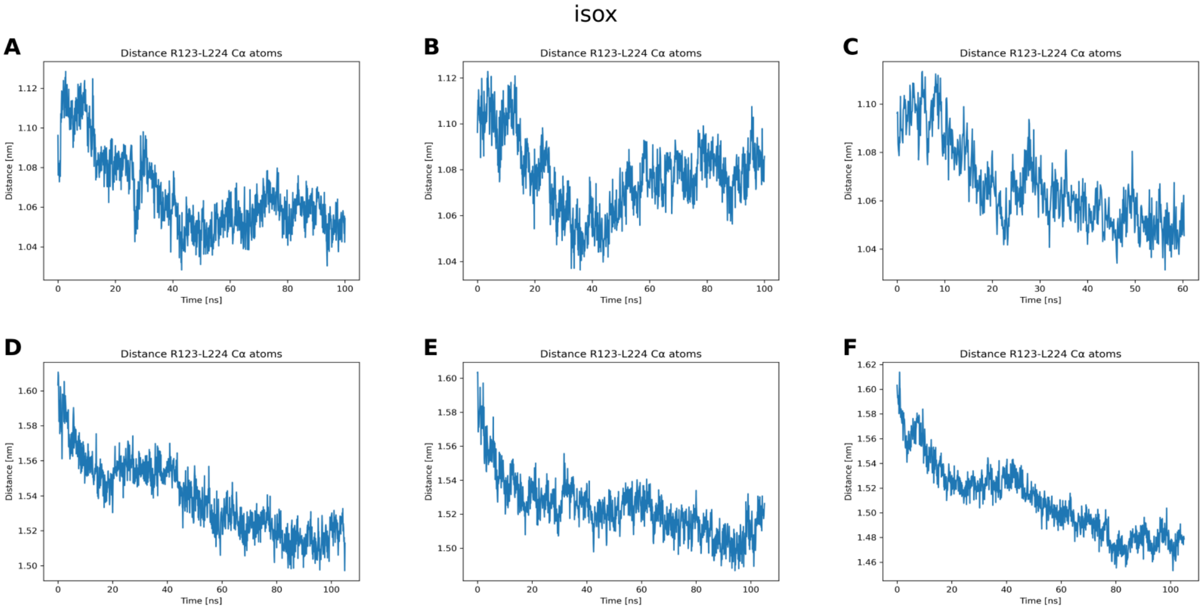


Figure S22: Distances between $R123^{3.50}$ and $L240^{6.34}$ as measure of receptor activation for the binary (A-C) and ternary (D-F) simulations of isox.

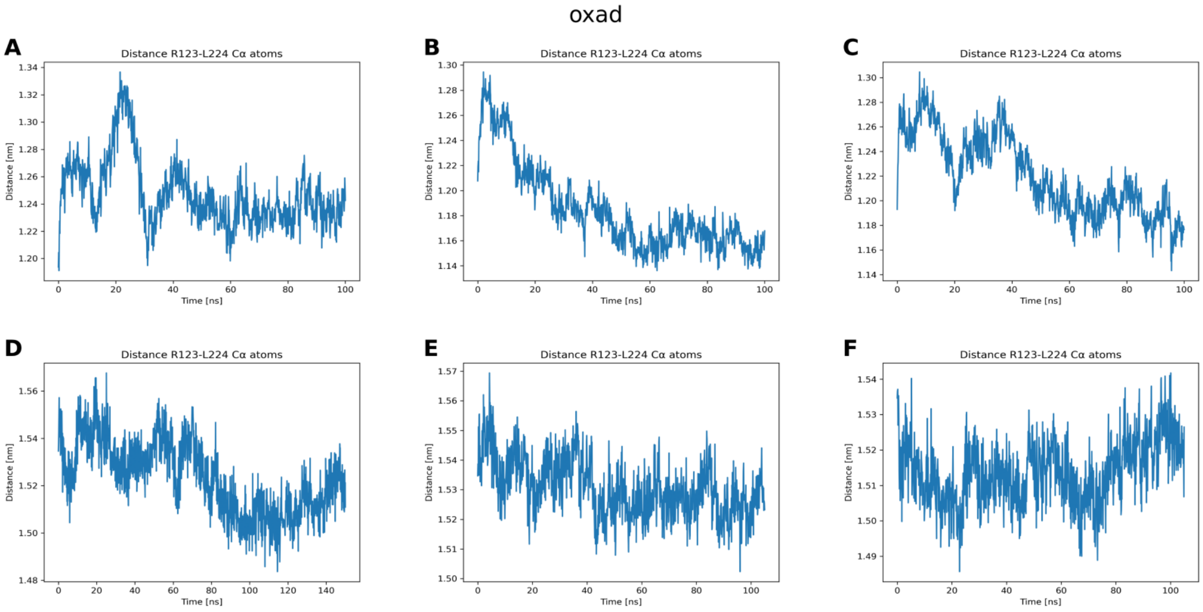


Figure S23: Distances between $R123^{3.50}$ and $L240^{6.34}$ as measure of receptor activation for the binary (A-C) and ternary (D-F) simulations of oxad.

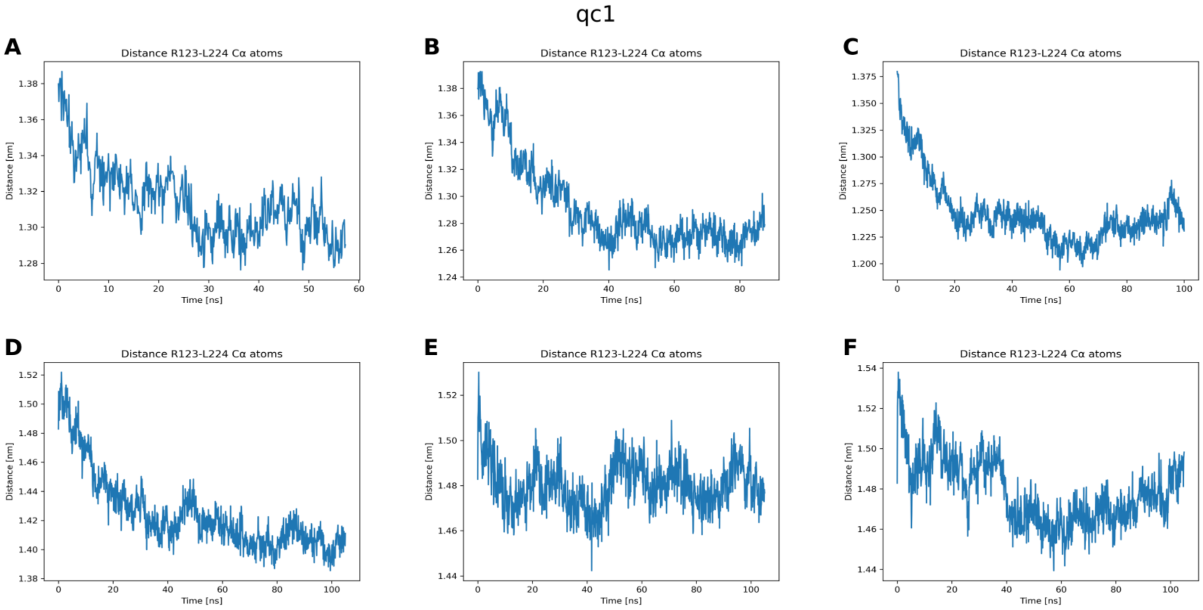


Figure S24: Distances between $R123^{3.50}$ and $L240^{6.34}$ as measure of receptor activation for the binary (A-C) and ternary (D-F) simulations of qc1_s.

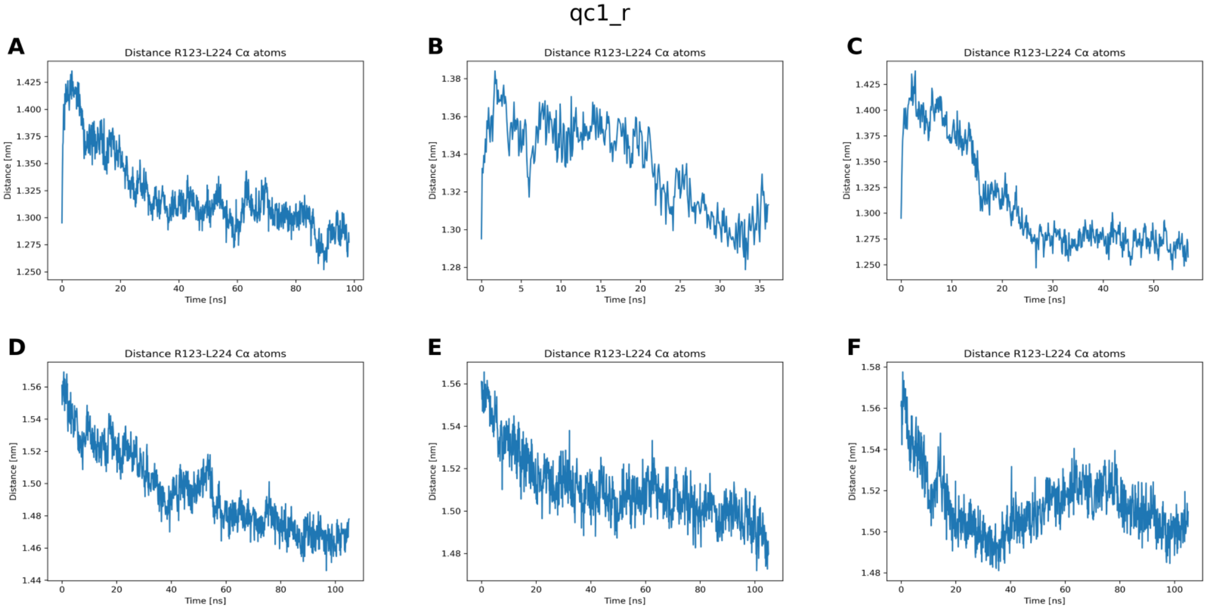


Figure S25: Distances between $R123^{3.50}$ and $L240^{6.34}$ as measure of receptor activation for the binary (A-C) and ternary (D-F) simulations of qc1_r.

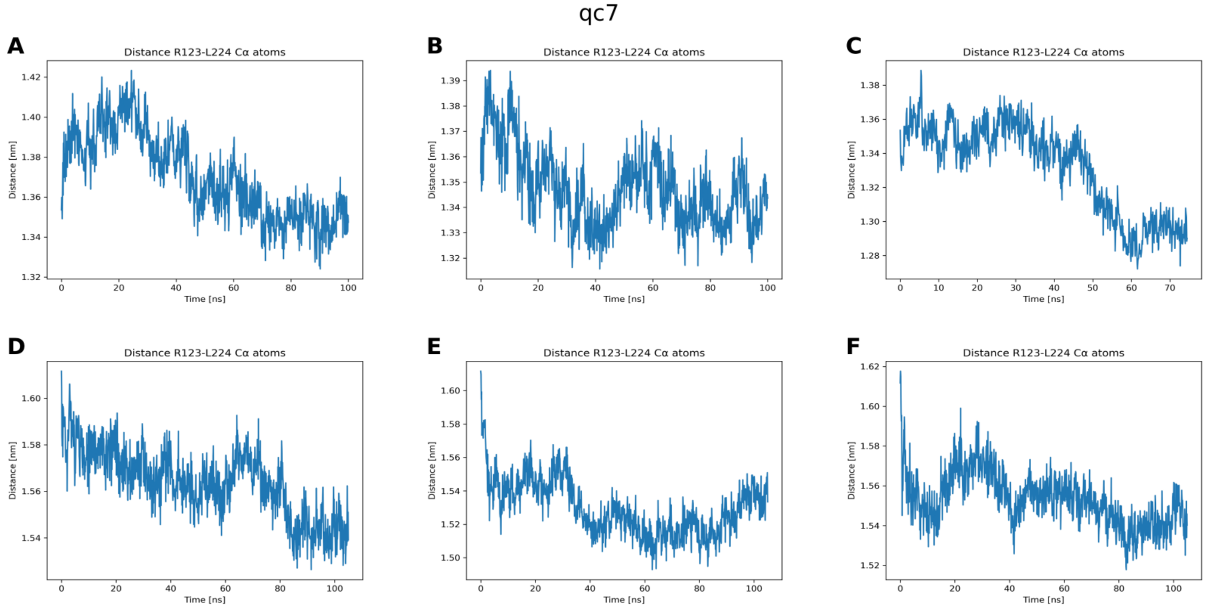


Figure S26: Distances between $R123^{3.50}$ and $L240^{6.34}$ as measure of receptor activation for the binary (A-C) and ternary (D-F) simulations of qc7_s.

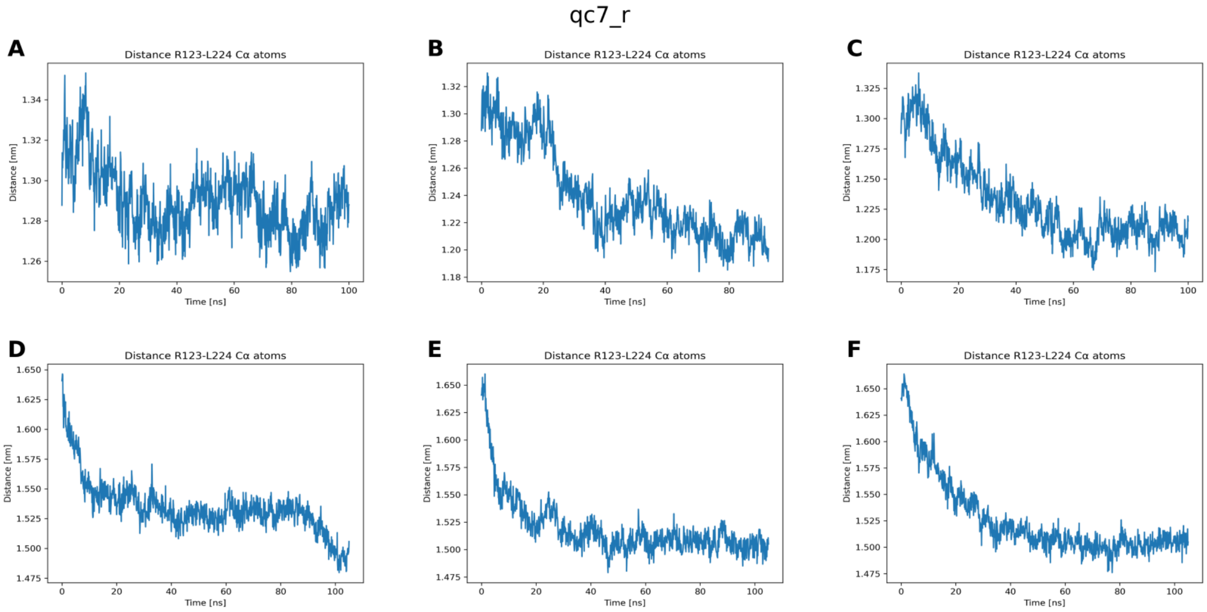


Figure S27: Distances between $R123^{3.50}$ and $L240^{6.34}$ as measure of receptor activation for the binary (A-C) and ternary (D-F) simulations of qc7_r.

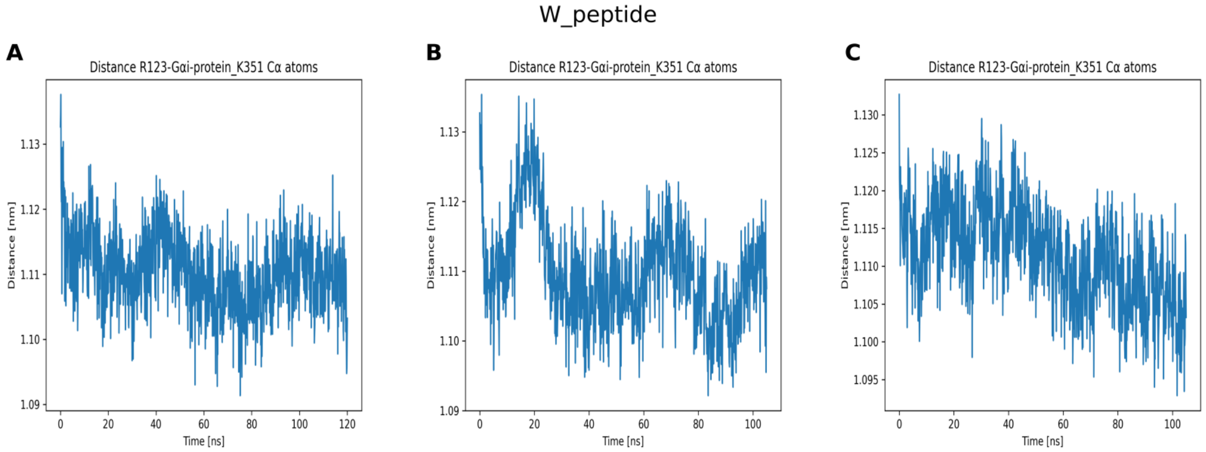


Figure S28: Distances between $R123^{3.50}$ and G-Protein for the binary (A-C) and ternary (D-F) simulations of the W-peptide.

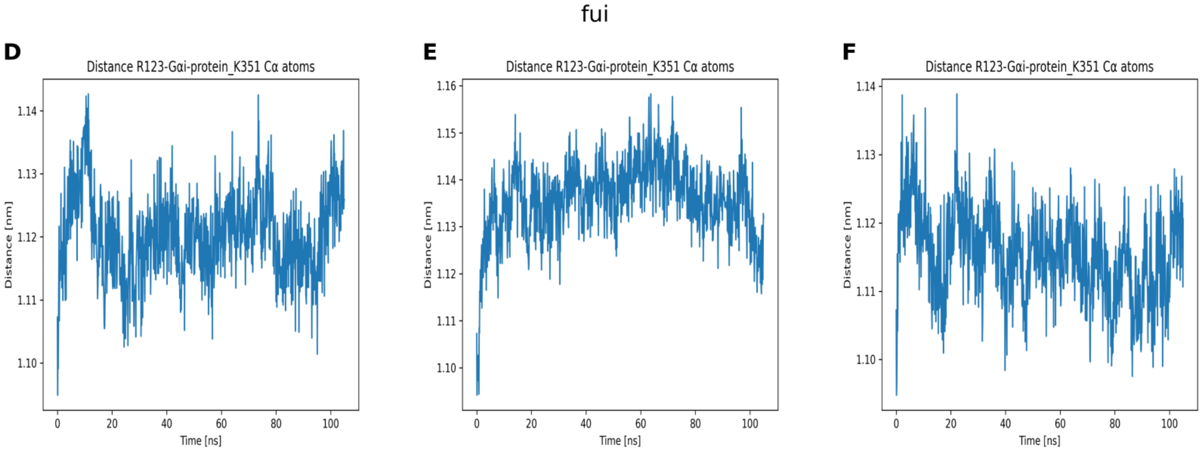


Figure S29: Distances between $R123^{3.50}$ and G-Protein for the binary (A-C) and ternary (D-F) simulations of fui.

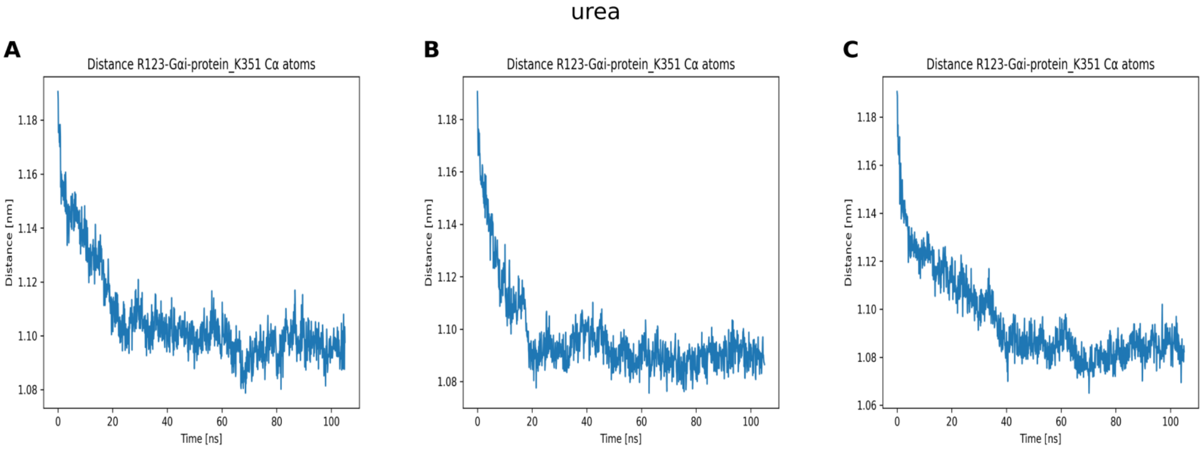


Figure S30: Distances between $R123^{3.50}$ and G-Protein for the binary (A-C) and ternary (D-F) simulations of urea.

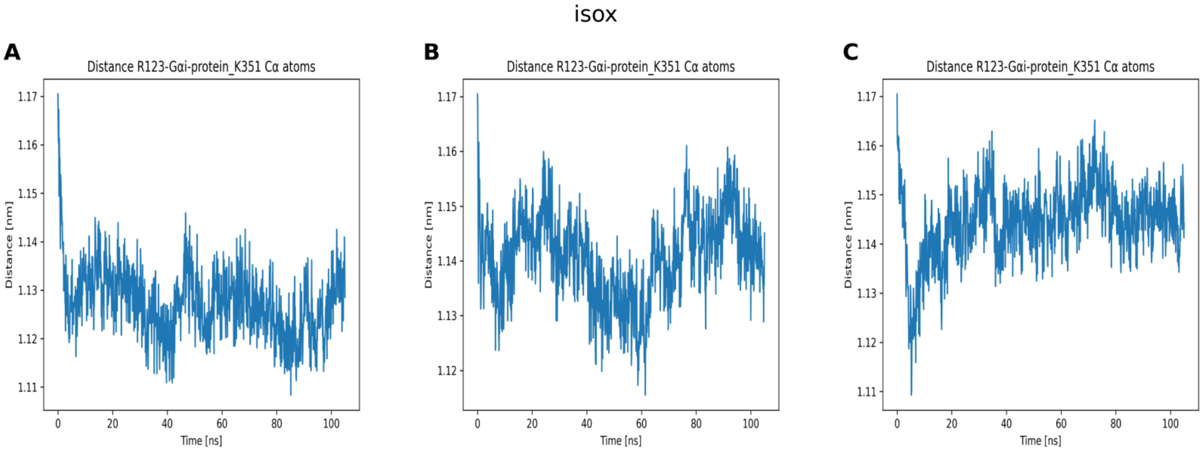


Figure S31: Distances between $R123^{3.50}$ and G-Protein for the binary (A-C) and ternary (D-F) simulations of isox.

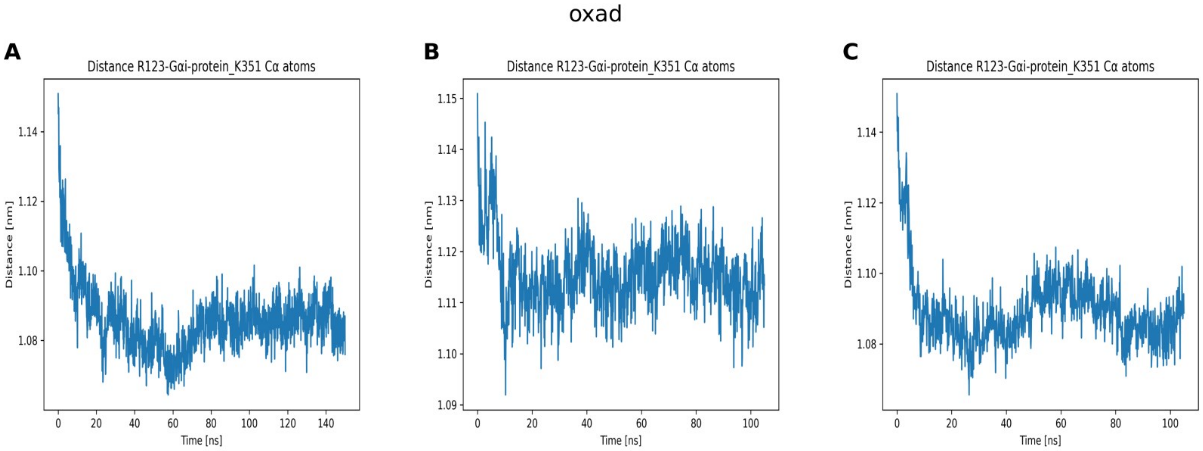


Figure S32: Distances between $R123^{3.50}$ and G-Protein for the binary (A-C) and ternary (D-F) simulations of oxad.

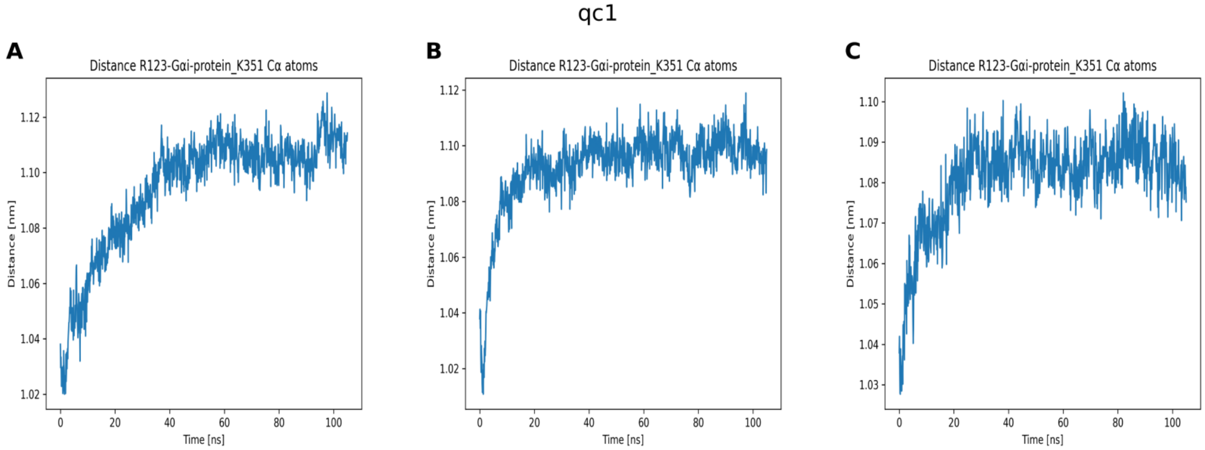


Figure S33: Distances between $R123^{3.50}$ and G-Protein for the binary (A-C) and ternary (D-F) simulations of qc1_s.

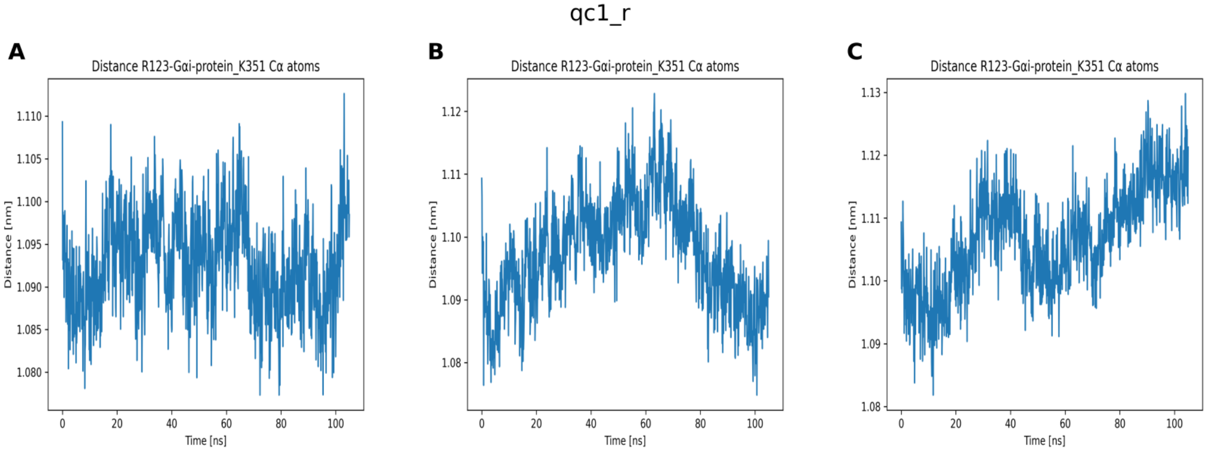


Figure S34: Distances between $R123^{3.50}$ and G-Protein for the binary (A-C) and ternary (D-F) simulations of qc1_r.

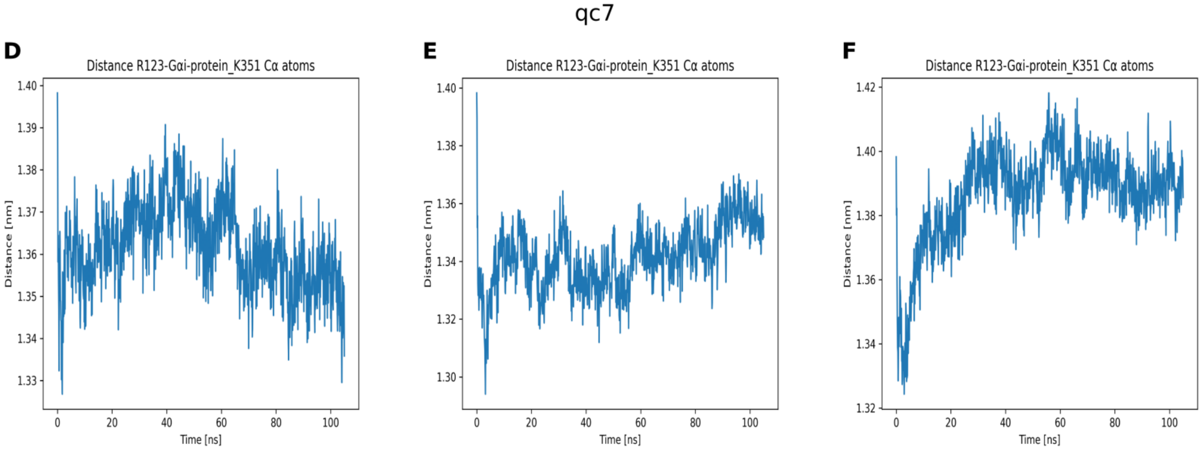


Figure S35: Distances between $R123^{3.50}$ and G-Protein for the binary (A-C) and ternary (D-F) simulations of qc7_s.

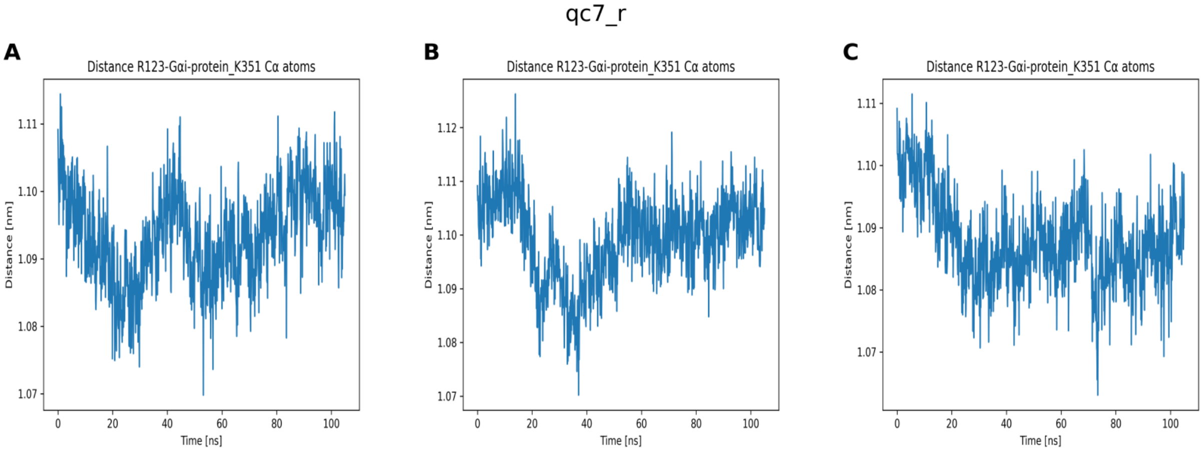


Figure S36: Distances between $R123^{3.50}$ and G-Protein for the binary (A-C) and ternary (D-F) simulations of qc7_r.
